# Mechanisms of Rieske Fe-S Protein Maturation and Assembly into Mitochondrial Complex III in Malaria Parasites

**DOI:** 10.64898/2026.12.01.770640

**Authors:** Jessica N. Pita-Aquino, Aldo E. García-Guerrero, Seyi Falekun, Marcos Chavez-Miranda, Natalia M. Matías-Padilla, Radoslaw I. Omelianczyk, Adarsh K. Mayank, Yasaman Jami-Alahmadi, James A. Wohlschlegel, Paul A. Sigala

## Abstract

Malaria parasites have evolved unusual biochemical adaptations within the mitochondrial electron transport chain (ETC), which is required for parasite viability across all life stages and thus a critical antimalarial drug target. The Rieske iron-sulfur (Fe-S) protein is an essential subunit of ETC Complex III and has a transmembrane segment that tethers its soluble Fe-S domain to the outer face of the inner membrane. This protein is synthesized in the cytoplasm and imported into the mitochondrial matrix, where it receives its Fe-S cofactor before folding and insertion into Complex III across the inner membrane. In humans and yeast, a critical step in Rieske maturation is its stabilization by the LYR protein chaperone, LYRM7/Mzm1, which also binds the mitochondrial acyl carrier protein (mACP) and prevents Rieske aggregation prior to translocation into Complex III. *Plasmodium* Rieske stability depends on mACP, but sequence searches failed to detect an LYRM7 homolog and raised major mechanistic questions about Rieske maturation in these divergent eukaryotes. In this study, we elucidated the key steps in Rieske stabilization and insertion into Complex III. Parasite Rieske contains an unusually extended N-terminus that undergoes minimal proteolytic processing after mitochondrial import. Rieske binds mACP prior to processing, and this interaction involves a divergent LYRM7 homolog that we identified by structure-based similarity searches. Rieske insertion into Complex III requires the AAA-ATPase BCS1, which translocates processed Rieske for ETC assembly. Our study reveals major mechanistic features of Rieske maturation within the *Plasmodium* mitochondrial matrix and highlights multiple parasite-specific vulnerabilities for antimalarial targeting.

**Significance Statement:** *Plasmodium* parasites cause malaria and depend critically on mitochondrial function during infection of humans and mosquitoes. The Rieske iron-sulfur protein plays an essential role in the parasite mitochondrion but has a complex assembly mechanism inside the organelle, with parasite-specific features that may be attractive as antimalarial targets. Our study reveals key mechanistic steps in Rieske assembly and its insertion into a core mitochondrial complex. Rieske maturation in malaria parasites differs substantially from that in human cells. The parasite leader sequence is twice as long as the human one, remains attached to Rieske after complex assembly, and is stabilized by a highly diverged chaperone protein. These findings illuminate evolutionary adaptations of the mitochondrion that specialize parasites for intracellular survival.

## Introduction

Malaria is a mosquito-borne disease caused by single-cell eukaryotic *Plasmodium* parasites. Malaria continues to have a devastating impact, particularly in Sub-Saharan Africa, where the emergence of resistance to frontline therapies and reductions in funding by key donor countries increasingly constrain mitigation efforts (1). All clinical manifestations of malaria arise during parasite infection of human blood, causing severe complications such as anemia from red blood cell lysis alongside disruptions of iron and heme metabolism (2). *Plasmodium* parasites have evolved unique metabolic adaptations compared to mammalian cells and fungal systems, particularly within the mitochondrial electron transport chain (ETC) machinery. Unraveling parasite-specific functions essential for survival will shed light on the evolutionary adaptations of intracellular parasites and reveal novel vulnerabilities for therapeutic targeting.

The ETC and its associated enzymes, including cytochrome *b* and dihydroorotate dehydrogenase (DHODH), have been critical antimalarial drug targets because of their structural and functional divergence from their human counterparts (3–5). The maintenance of the mitochondrial membrane potential and the oxidative recycling of ubiquinone to support pyrimidine biosynthesis are essential for parasite survival (6, 7). These pathways have been the subject of intense efforts to develop ETC inhibitors, including atovaquone and endochin-like quinolones that selectively inhibit Complex III (4, 8). Major efforts have focused on inhibiting cytochrome *b* and DHODH, with limited molecular dissection of other ETC components and their maturation into functional complexes. Understanding the mechanisms of ETC assembly in *Plasmodium* will elucidate key survival strategies and reveal novel therapeutic vulnerabilities that can serve as drug targets.

Rieske Fe-S protein is an essential subunit of ETC Complex III, also known as the cytochrome *bc_1_* complex (9). This key protein contains a single transmembrane sequence that tethers its globular Fe-S domain to the outer face of the inner mitochondrial membrane, where it facilitates electron transfer from ubiquinol to cytochrome *c_1_*. The Rieske protein undergoes a complex journey from translation to insertion into Complex III. Following cytosolic translation and targeting to the mitochondrion, Rieske is imported into the matrix via the TOM and TIM23 complexes (10). After import, the Rieske precursor undergoes a multi-step maturation involving N-terminal processing, Fe-S cluster acquisition, and translocation across the inner membrane by the AAA-ATPase BCS1 for final assembly into Complex III. In most eukaryotes, the N-terminus is largely cleaved off by peptidases after import (10). In mammals, this cleaved N-terminus is incorporated into Complex III as a stable subunit (11, 12). However, upon matrix import and prior to acquiring its Fe-S cluster, the unfolded Rieske protein is prone to misfolding and aggregation. Consequently, mitochondria have evolved mechanisms to stabilize Rieske after matrix import and prior to its final maturation and Complex III assembly.

Studies in mammals and yeast have shown that Rieske maturation within the mitochondrial matrix requires the LYRM7 protein (Mzm1 in yeast), which binds to the mitochondrial acyl carrier protein (mACP) as part of a ternary complex that stabilizes the Rieske Fe-S domain and facilitates its proper folding around the Fe-S cofactor (13–15). This interaction prevents aggregation by maintaining Rieske soluble prior to its translocation by BCS1 (15). LYRM7 is a member of the LYR protein family, characterized by a conserved three alpha-helical structure and a Leu-Tyr-Arg (LYR) motif near the N-terminus (16). Members of this family are also known to be frequent interactors of mACP (17, 18). LYR proteins act as chaperones and assembly factors for proteins involved in core mitochondrial processes, including respiratory chain complex assembly and Fe-S cluster biogenesis. The number of LYR proteins varies between organisms, but most eukaryotes contain 5 to 15 annotated mitochondrial LYR proteins (16, 19). By contrast, prior analyses suggested that *P. falciparum* and other apicomplexan parasites retain a stripped-down repertoire of LYR proteins (19, 20). Indeed, initial sequence similarity searches using BLAST identified a single LYR protein in *P. falciparum,* the Fe-S cluster biogenesis factor Isd11 (LYRM4; PF3D7_1311000) that stabilizes the Nfs1 cysteine desulfurase (20).

Parasites express an essential Rieske Fe-S protein (PF3D7_1439400) whose function is critical for ETC activity during blood-stage infection (21). Although BLAST analyses failed to identify an LYRM7 homolog in *P. falciparum*, our prior work demonstrated that Rieske stability still requires the divergent parasite mACP (PF3D7_1208300), which lacks an acyl-pantetheine group (20). These observations suggested either that parasites encode a highly divergent LYRM7 homolog or have evolved an alternative mechanism to couple Rieske stability to mACP function during maturation in the mitochondrial matrix.

We set out to unravel the major steps and mechanisms of Rieske maturation and assembly into Complex III in malaria parasites. We discovered that parasite Rieske has an unusually long N-terminal domain that is minimally cleaved upon mitochondrial import and thus is largely retained within Complex III. Using structure-based similarity searches, we identified a highly divergent and previously undetected LYRM7 homolog (PfLYRM7; PF3D7_0405800) that binds to mACP and stabilizes Rieske prior to proteolytic processing. Like other eukaryotes, final translocation of Rieske across the inner mitochondrial membrane and assembly into Complex III requires the AAA-ATPase BCS1 (PF3D7_0603200). This study unveils the key mechanistic steps in Rieske biogenesis and Complex III assembly in malaria parasites and highlights parasite-specific vulnerabilities that lay a foundation for future therapeutic targeting.

## Results

### Rieske is Essential for Mitochondrial ETC Function in Parasites

To test and understand the biogenesis of the Rieske Fe-S protein in *Plasmodium*, we first generated a parasite line episomally expressing C-terminally hemagglutinin epitope-tagged Rieske (Rieske-2XHA) and validated its function. Immunofluorescence microscopy confirmed that Rieske-2XHA co-localized with the HSP60 chaperone, confirming its mitochondrial localization (Figures 1A and S1). Immunoprecipitation-mass spectrometry (IP-MS) of the tagged Rieske identified all annotated Complex III subunits, as well as known proteins involved in Rieske import and assembly (i.e., TOM and TIM23 complex subunits, mACP, BCS1) (Figures 1B and S2). Blue native-PAGE (BN-PAGE) and western blot analysis confirmed that Rieske-2XHA is assembled into Complex III at the expected molecular weight (∼720 kDa) previously reported for *P. falciparum* (Figures 1C and S3) (21–23). These observations established a baseline to explore Rieske maturation and assembly into Complex III.

**Figure 1.**
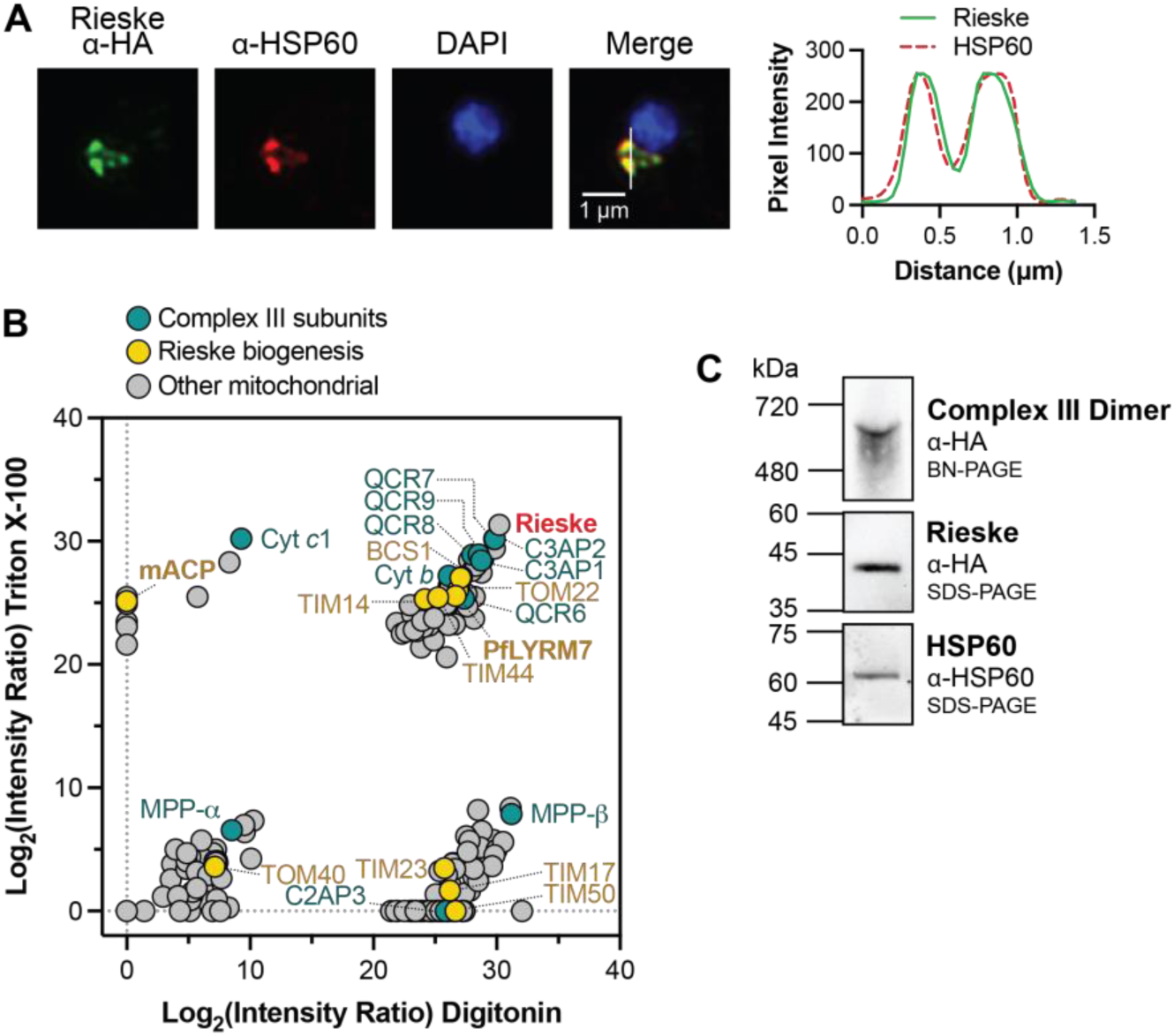
Rieske localizes to the parasite mitochondrion and incorporates into Complex III. (A) Immunofluorescence microscopy of episomal Rieske-2XHA (α-HA), mitochondrial HSP60 (α-HSP60), and DAPI nuclear stain. (B) Mitochondrial proteins detected by α-HA immunoprecipitation and tandem mass spectrometry (IP-MS) of Dd2 parasites expressing Rieske-2XHA or untagged parental Dd2 parasites following lysis with Triton X-100 or digitonin. Known Complex III subunits are highlighted in teal and Rieske biogenesis factors are shown in yellow. Axes display the log_2_ ratio of protein intensities between tagged and untagged Dd2 parasites. Full protomic data included in Figure S2 and Datasets S1-3. (C) Blue-Native PAGE (top image) and SDS-PAGE (bottom two images) with western blot analyses of mitochondrial lysates solubilized with digitonin from parasites expressing episomal Rieske-2XHA, probed with α-HA and α-HSP60 antibodies. Complex III is detected just below ∼720 kDa. Additional biological replicates are shown in Figure S3.

To further test the role of Rieske in *P. falciparum* parasites, we utilized CRISPR-Cas9 to modify the endogenous Rieske locus to encode a C-terminal 2XHA tag and the aptamer/TetR-DOZI system. This system enables target protein expression in the presence of anhydrotetracycline (aTc) and results in its conditional knockdown (KD) upon aTc removal (24). We first verified correct, on-target integration into parasites by genomic PCR (Figure S4). We next confirmed mitochondrial co-localization of Rieske-2XHA and HSP60 by immunofluorescence (Figures 2A and S5) and observed robust KD of Rieske expression under -aTc conditions by immunoblot (Figures 2B and S6). Synchronous growth assays revealed that parasites grew normally under +aTc conditions but failed to expand into the second growth cycle (day 3) upon aTc washout, confirming that Rieske is essential for parasite viability (Figures 2C and S7). Blood-stage parasites require the ETC to oxidatively recycle the ubiquinone pool for pyrimidine biosynthesis (7). We observed that exogenous addition of the soluble ubiquinone analog, decyl-ubiquinone (dQ), substantially rescued parasites from growth defects caused by Rieske KD, confirming an essential role for Rieske in ETC function. This finding is consistent with a recent study on the essentiality of Rieske in *P. falciparum* (21).

**Figure 2.**
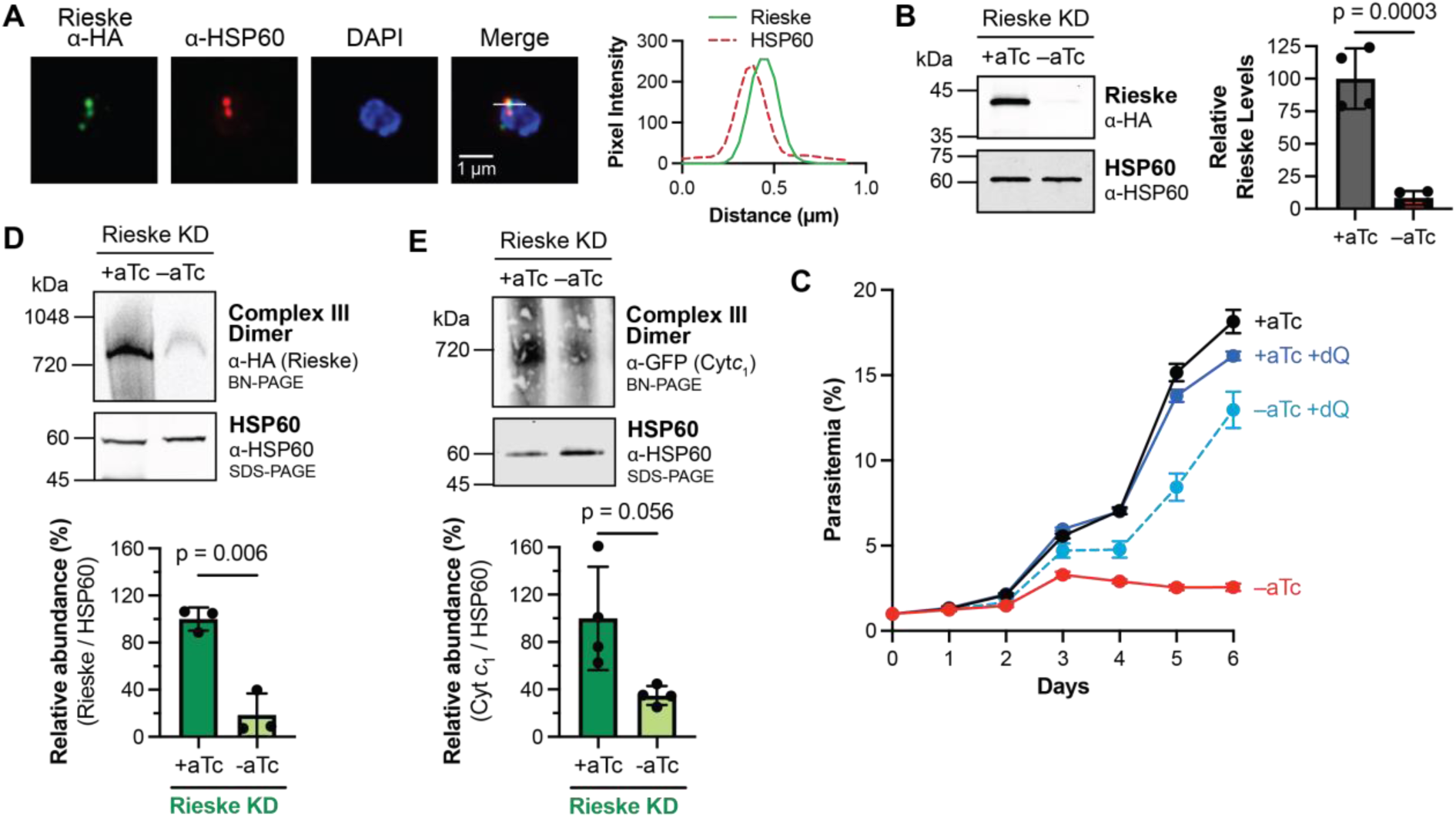
Rieske is essential for parasite viability and mitochondrial ETC function. (A) Immunofluorescence microscopy of endogenously tagged Rieske-2XHA (α-HA), using HSP60 (α-HSP60) as a mitochondrial marker and DAPI as a nuclear marker. (B) Western blot analysis of parasite lysates from cultures grown ±aTc, probing for the HA-tag (Rieske-2XHA, ∼42 kDa) and for HSP60 (∼60 kDa) as a loading control. 50 µg of total protein was loaded into each lane, and band intensities were quantified by densitometry. (C) Synchronous growth assays of Rieske knockdown (KD) parasites cultured ±aTc and ±15 µM decylubiquinone (dQ). Parasitemia is the percentage of total red blood cells infected by a parasite. Data points are the mean ± SD of biological triplicate samples. (D-E) Blue-Native PAGE/western blot analysis of Rieske KD parasites (D) endogenously expressing Rieske-2XHA and (E) episomally expressing cyt *c_1_*-GFP, with SDS-PAGE/western blot analysis of HSP60 expression levels. Complex III is detected at ∼720 kDa. For each lane, 20 µg of total protein from mitochondrial lysates solubilized with digitonin was loaded. Blots were probed with α-HA and α-HSP60 (D) or α-GFP and α-HSP60 (E), and band intensities were quantified by densitometry. Data points represent three or more biological replicates and are included in Figures S8 and S9. Statistical significance was determined for both panels by an unpaired t-test with Welch’s correction (mean ± SD). Cyt *c_1_* abundance trended lower in the -aTc condition, but the p-value (p = 0.056) was slightly beyond statistical significance.

BN-PAGE/western blot analysis confirmed assembly of endogenous Rieske-2XHA into the dimeric Complex III (just below ∼720 kDa). Rieske KD under -aTc conditions resulted in a strong reduction in Complex III signal when probing for Rieske, confirming its depletion within this ETC complex (Figures 2D and S8). To determine whether Rieske KD affects Complex III stability, we transfected Rieske KD parasites with an episome encoding tagged expression of the core subunit, cyt *c_1_*-GFP, which we previously showed assembles into Complex III (23). We performed BN-PAGE/western blot analysis on parasite lysates and observed a ∼60% reduction in cyt *c_1_*-GFP signal for Complex III upon Rieske KD, suggesting that the loss of the Rieske subunit substantially destabilizes the remnant Complex III that accumulates upon Rieske loss (Figures 2E and S9).

### Rieske N-terminus Is Minimally Processed During Maturation

Sequence analysis of *Plasmodium* Rieske revealed an exceptionally long N-terminus compared to the human Rieske ortholog, UQCRFS1 (Figure 3A). This extension is the primary driver of the length difference between these proteins, with the *Plasmodium* N-terminal sequence preceding the transmembrane domain spanning approximately 186 amino acids, compared to 107 in the human protein. Although these two proteins share 41% overall sequence identity, this conservation is primarily restricted to the C-terminal Fe-S domain.

**Figure 3.**
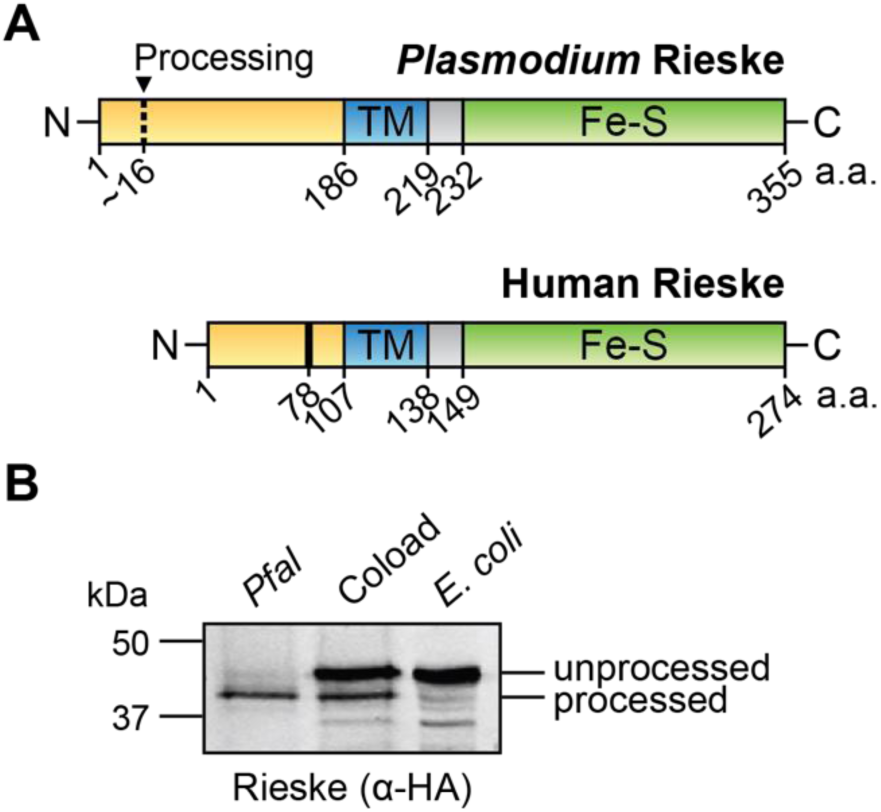
Rieske has an unusually extended N-terminus that is minimally processed following mitochondrial import. (A) Scheme representing *P. falciparum* and human Rieske domain architecture: N-terminus (yellow), transmembrane (TM; blue), linker (grey), and Fe-S domain (green). The black vertical dashed line represents the predicted processing site in PfRieske. The black solid line represents the experimentally determined processing site in human Rieske (10). (B) Immunoblot of episomal Rieske-2XHA parasites (*Pfal*; lane 1; ∼42 kDa), recombinantly expressed full-length Rieske-2XHA as a control where processing is not expected (*E. coli*; lane 3; ∼43.5 kDa), and a co-load of both samples (lane 2) to highlight the different migration profiles of Rieske from these distinct cellular sources.

The Rieske N-terminus, which contains the mitochondrial targeting sequence, is typically cleaved off upon import into the matrix in most eukaryotes (10). The resulting mature protein, which contains the membrane-spanning sequence and Fe-S domain, is expected to be around 20 kDa. To evaluate N-terminal cleavage in parasite Rieske, we performed a western blot analysis of episomally expressed Rieske-2XHA from parasites and compared its migration on SDS-PAGE with that of recombinant, full-length Rieske-2XHA expressed in *E. coli*, where proteolytic processing is not expected. The parasite-expressed Rieske-2XHA migrated above 37 kDa and slightly faster than the recombinant full-length Rieske protein, and co-loading both proteins in the same lane resolved two bands (Figure 3B). This small shift suggests that the N-terminus of the parasite Rieske undergoes minimal processing. Quantitative analysis of the parasite-expressed Rieske-2XHA signal relative to molecular weight standards suggests that approximately 16 amino acids are cleaved (Figures 3B and S10-11). This value is consistent with the peptide coverage detected by IP-MS (Figure S2C and Datasets S2-3), which indicates substantial retention of the N-terminal region. This observation indicates that, unlike its yeast and mammalian homologs, the mature *Plasmodium* Rieske protein retains most of its N-terminal leader sequence after assembly into Complex III, suggesting a parasite-specific role within the ETC (see Discussion).

### Rieske Stability Is Dependent on Iron Availability and mACP

In yeast and humans, mACP contributes to Rieske function and stability via two distinct pathways. One pathway involves mACP association with LYRM4/Isd11 and the cysteine desulfurase Nfs1 to facilitate the biogenesis of the Fe-S cluster that is ultimately inserted into Rieske (25–27). The second pathway involves mACP association with LYRM7 to bind and stabilize the Rieske protein in the matrix prior to assembly into Complex III (13–15). Prior work in blood-stage *P. falciparum* showed that mACP KD results in nearly undetectable Rieske levels, resulting in ETC failure and parasite death (20).

To test the dependence of parasite Rieske stability on these two mechanistic roles of mACP, we first examined the impact of iron deprivation and loss of mitochondrial Fe-S cluster biogenesis on episomal Rieske-2XHA stability. To restrict intracellular iron, we treated parasites with lethal concentrations of the iron chelator deferoxamine (DFO) or used a conditional KD of the essential iron transporter DMT1 (Divalent Metal Transporter 1; PF3D7_0523800), which localizes to the food vacuole and exports nutritional iron for cellular use (28). Prior work indicated that both strategies restrict mitochondrial iron and induce ETC dysfunction. To control for non-specific effects of lethal treatments on Rieske-2XHA stability, we also treated parasites with atovaquone (ATV), a Complex III inhibitor with no known effect on mitochondrial iron availability. We observed a 40% reduction in episomal Rieske levels following DFO treatment or DMT1 KD, consistent with reduced mitochondrial iron availability (Figures 4A, B, D, and S12, 14). By contrast, ATV treatment had no effect on Rieske levels (Figure 4A, D). A nearly identical reduction in endogenous Rieske-2XHA was observed upon DFO treatment (Figure S13). Compared to iron restriction, mACP KD resulted in a significantly greater 80% decrease in Rieske-2XHA levels (Figures 4C, D, and S15). This substantially greater depletion of Rieske levels from mACP KD than from iron deprivation alone strongly suggested that mACP has a second, distinct role in Rieske stability, independent of Fe-S cluster biogenesis.

**Figure 4.**
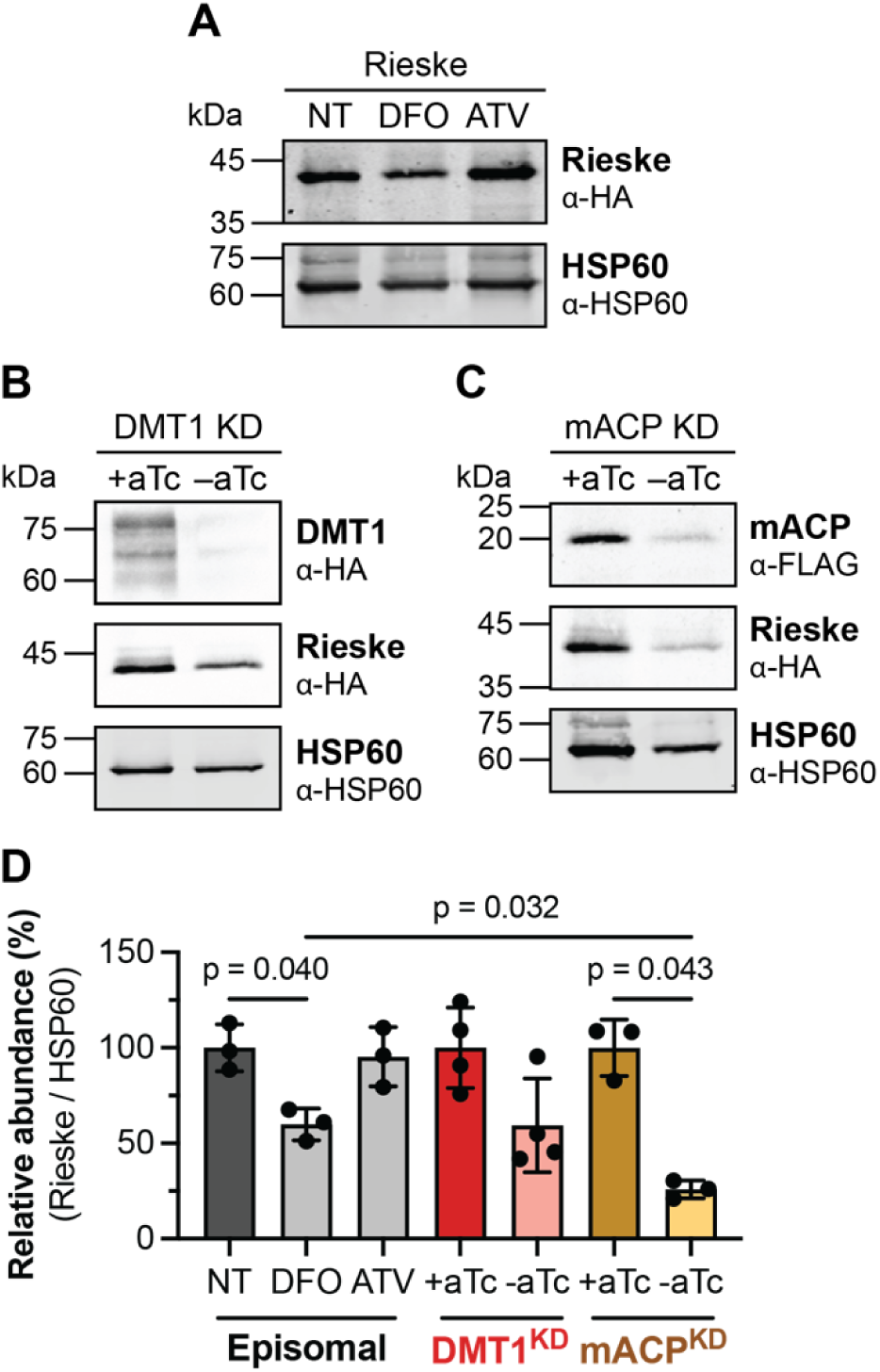
Rieske stability depends on mACP and iron availability. (A) Immunoblot of episomal Rieske-2XHA (∼42 kDa; α-HA), using mitochondrial HSP60 (∼60 kDa; α-HSP60) as a loading control. NT, no treatment; DFO, deferoxamine (Fe^3+^ iron chelator); ATV, atovaquone (Complex III inhibitor). (B) Immunoblot of episomal Rieske-2XHA (∼42 kDa; α-HA) in control (+aTc) or DMT1*-*3XHA knockdown (KD; -aTc) parasites, probed using α-HA for DMT1 (unprocessed ∼85 kDa; processed ∼55 kDa) and Rieske (∼42 kDa), and α-HSP60 (∼60 kDa) as a loading control. DMT1, divalent metal transporter 1 (PF3D7_0523800). (C) Immunoblot of episomal Rieske-2XHA (∼42 kDa; α-HA) in control (+aTc) or mACP-1XFLAG-HA KD (-aTc) parasites, probed using α-FLAG for mACP (∼18 kDa) and α-HSP60 (∼60 kDa) as a loading control. (D) Densitometry analysis of Rieske protein levels across immunoblot replicates, normalized to the HSP60 loading control. For DMT1 or mACP experiments, protein expression was regulated by the aTc washout. Statistical significance was determined by Brown–Forsythe and Welch ANOVA tests followed by Dunnett’s T3 multiple comparisons test. Only significant comparisons are shown. The remaining comparisons did not reach statistical significance, including NT vs. ATV (p = 0.998) and DMT1 +aTc vs. -aTc (p = 0.199).

### Identification of a Divergent LYRM7 Homolog in *P. falciparum*

In yeast and humans, mACP plays a second role in Rieske stability by associating with the LYRM7/Mzm1 protein to form a complex that binds and stabilizes the Rieske protein in the matrix prior to insertion into Complex III (15). Although our prior sequence analyses using BLAST failed to identify a *Plasmodium* LYRM7/Mzm1 homolog (20), we noted that IP-MS experiments involving pulldown of Rieske identified an interaction with mACP (Figure 1B). Recent crosslinking/MS experiments in *Toxoplasma gondii* have also reported interactions between Rieske and mACP (29). To further test this possible association, we immunoprecipitated mACP-1XHA-FLAG (α-FLAG) from a parasite line co-expressing Rieske-2XHA. We confirmed by western blot that mACP co-purified with Rieske, indicating a direct or indirect interaction (Figures 5A and S16-17). We compared the Rieske band upon mACP IP with the Rieske bands observed in parasite or bacterial lysates corresponding to processed or unprocessed Rieske, respectively. Curiously, mACP preferentially associated with the unprocessed form of Rieske, suggesting that N-terminal proteolytic processing is downstream of this interaction (Figure 5A). We initially hypothesized that mACP might have evolved to bind and stabilize the Rieske Fe-S protein directly, possibly through interactions with its N-terminus, but we found no evidence of a direct interaction (Figure S18).

**Figure 5.**
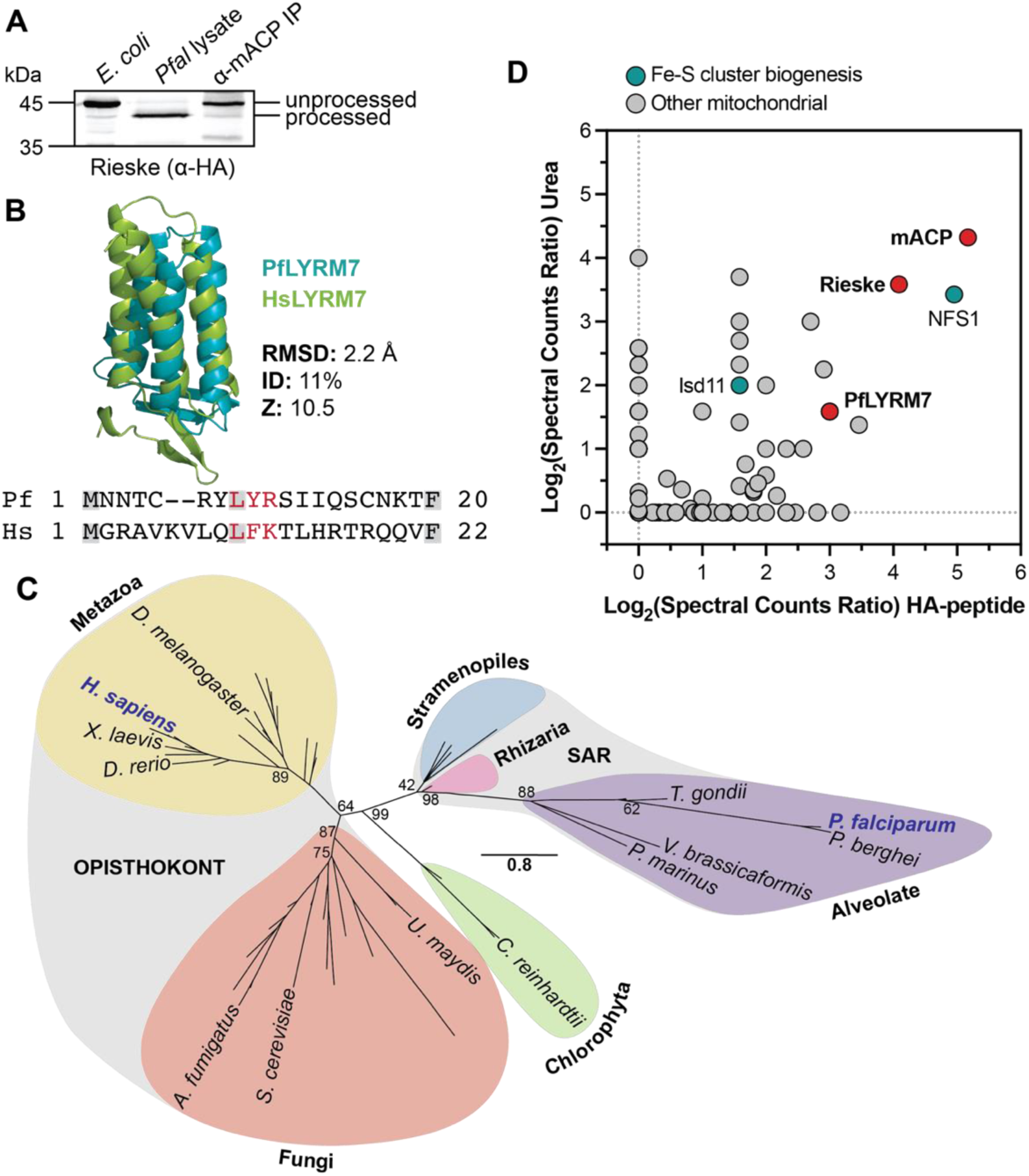
Identification of a distant LYRM7/Mzm1 homolog in parasites. (A) Immunoblot of recombinantly expressed full-length Rieske-2XHA as a negative control for processing (*E. coli*; lane 1; ∼43.5 kDa), full lysates from episomal Rieske-2XHA parasites (*P. falciparum*; lane 2; ∼42 kDa), and α-FLAG immunoprecipitation of the mACP-1XFLAG-HA/Rieske-2XHA co-expressing parasite line (lane 3). (B) Alignment of predicted AlphaFold structures of human (Hs) LYRM7 and its distant homolog, *P. falciparum* (Pf). PfLYRM7 (PF3D7_0405800) was identified using the DALI server (RMSD, root-mean-square deviation of backbone atoms; ID, percent sequence identity; Z-score, structural similarity score). Below: partial sequence alignment showing N-terminus and conserved LYR-like sequence motif (red). (C) Molecular phylogeny of *P. falciparum* LYRM7. Orthologs were identified by BLAST analysis from 768 species (Dataset S6) and used for Ancestral Sequence Reconstruction to further construct a Maximum Likelihood phylogenetic tree using IQ-TREE and FigTree software (34, 35). For reference, model species were included in the phylogenetic tree analysis. Bootstrap values are indicated at branch points. The scale bar corresponds to the expected sequence changes per 100 residues. (D) Mitochondrial proteins detected by α-HA immunoprecipitation mass spectrometry (IP-MS) analysis of parasites expressing episomal mACP-2XHA versus apicoplast ACP-2XHA (aACP-2XHA). Parasites were lysed in Triton X-100 and eluted with HA-peptide or urea. Fe-S cluster biogenesis proteins are highlighted in teal. Axes display the log_2_ ratio of spectral counts detected for IP-MS of mACP-2XHA versus aACP-2XHA. Full proteomic data are included in Figure S20, Dataset S7, and previously published (33).

With recent advances in structural prediction tools such as AlphaFold (30), we next explored whether structure similarity searches using the DALI server (31) might identify additional *Plasmodium* LYR proteins that had evaded detection by conventional sequence-similarity-based methods. LYR proteins are characterized by a conserved three alpha-helical structure. We utilized the predicted AlphaFold structure of human LYRM7 (UniProt Q5U5X0) to query the predicted structural proteome of *P. falciparum* for structural similarity. We first identified the parasite LYRM4/Isd11 (PF3D7_1311000), consistent with prior sequence homology analyses. To our surprise and excitement, we also identified a conserved but uncharacterized protein (PF3D7_0405800) that showed high predicted structural similarity to human LYRM7 (RMSD: 2.2 Å, Z-score: 10.5), despite sharing low sequence identity (11%) (Figure 5B and Dataset S4). We also performed these analyses using the experimental X-ray crystal structure of human Isd11 (PDB 5USR) and obtained identical results (Dataset S5).

Despite its low sequence identity to known LYR proteins, PF3D7_0405800 exhibited features characteristic of the LYR protein family, including its predicted three-helical structure and an N-terminal LYR sequence motif (Figure 5B). To identify distant protein homologs of PF3D7_0405800, we performed a Domain Enhanced Lookup Time Accelerated (DELTA) BLAST analysis (32). This approach revealed remote sequence homology to LYRM7 orthologs across diverse organisms, including humans (percent identity: 18.06%; E-value: 4e-11; query coverage: 64%). Moreover, a maximum likelihood ancestral sequence reconstruction (ASR) phylogenetic tree, generated from alignments of PfLYRM7 with 768 eukaryotic orthologs, supported substantial evolutionary divergence of LYRM7 homologs across eukaryotes and within Apicomplexa (Figures 5C and S19). We note that a recent bioinformatic study also identified PF3D7_0405800 as a distant homolog of LYRM7/Mzm1 (19). Based on these findings, we provisionally designated this protein as PfLYRM7 and hypothesized that it might function as the missing link mediating mACP association and Rieske stabilization. We reviewed our mACP-2XHA IP-MS data, which combine one previously published replicate (33) and one new replicate, and noted its expected associations with NFS1 and Isd11 as well as with Rieske and PfLYRM7 (Figures 5D and S20). We further confirmed the presence of mACP and PfLYRM7 in our independent Rieske IP-MS datasets (Figure 1B). These reciprocal associations further support the hypothesis that mACP and PfLYRM7 bind and stabilize Rieske.

### PfLYRM7 Is Dispensable for Blood-stage Parasites but Contributes to ETC Function

Genome-wide knockout and insertional mutagenesis screens have returned conflicting assessments regarding the essentiality of PfLYRM7 in blood-stage parasites. This gene was refractory to disruption in *P. falciparum* but successfully disrupted without apparent fitness cost in *P. berghei* (36, 37). Since the Rieske protein is essential for parasite viability, we hypothesized that PfLYRM7 might also be essential, given its central role in Rieske stabilization. To directly test the essentiality of PfLYRM7 in *P. falciparum*, we generated a conditional knockdown line by endogenously tagging PfLYRM7 with a C-terminal 3XHA tag and the aptamer/TetR-DOZI system. Genomic PCR confirmed correct integration into the targeted gene locus (Figure S21). Using immunofluorescence microscopy, we confirmed colocalization with mitochondrial HSP60 (Figures 6A and S22). PfLYRM7 KD under -aTc conditions resulted in a strong reduction of protein levels, as confirmed by immunoblot (Figures 6B and S23). Synchronous growth assays revealed that parasites grew indistinguishably well in normal (+aTc) or PfLYRM7 KD (-aTc) conditions (Figures 6C and S24), strongly suggesting that this protein is dispensable for parasite viability during blood-stage growth.

**Figure 6.**
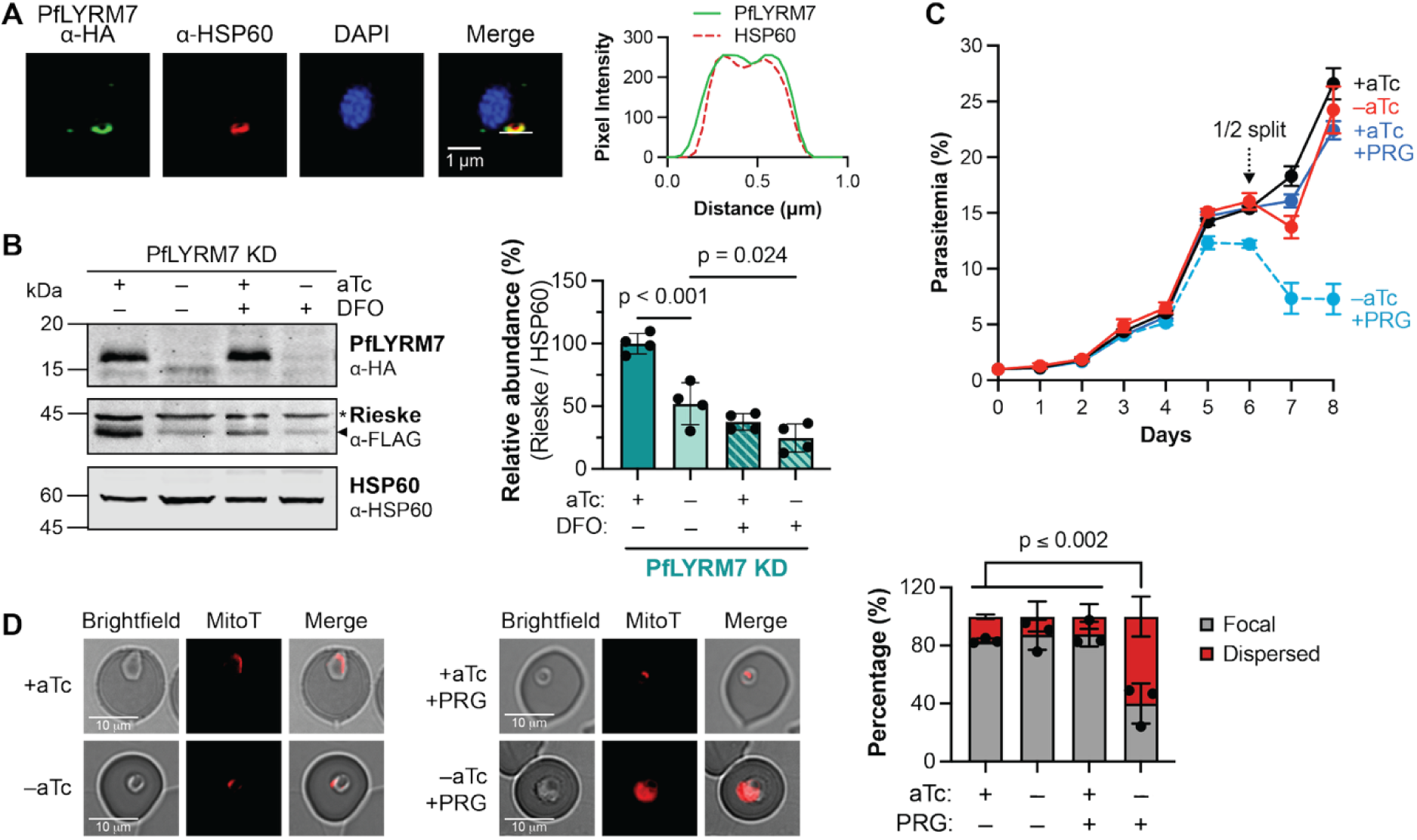
PfLYRM7 contributes to Rieske stability and ETC function. (A) Immunofluorescence microscopy of endogenously tagged PfLYRM7-3XHA (α-HA), using HSP60 (α-HSP60) as a mitochondrial marker and DAPI as a nuclear marker. The intensity plot on the right shows the overlap in pixel intensities between HA and HSP60 as a function of distance along the white line in the merged image. (B) Immunoblot of lysates from PfLYRM7-3XHA (∼18 kDa; α-HA) KD parasites cultured ±aTc and ±DFO (deferoxamine, Fe^3+^ iron chelator). Parasites stably express episomal Rieske-2XFLAG (∼42 kDa; α-FLAG), with mitochondrial HSP60 (∼60 kDa; α-HSP60) serving as a loading control. For Rieske-2XFLAG, the lower band corresponds to specific Rieske detection (arrow), whereas the upper band represents non-specific background signal (asterisk). Band intensities were quantified by densitometry of biological replicates and are reported as the mean ± SD. Statistical significance was determined by ordinary one-way ANOVA with Tukey’s multiple comparisons test. Only selected comparisons are shown. All treatments differed significantly from the control (+aTc), p < 0.001. (C) Synchronous growth assays of PfLYRM7 KD parasites in the presence or absence of aTc or 1 µM proguanil. Data points are the average ± SD of biological triplicate samples. (D) Fluorescence microscopy of PfLYRM7 KD parasites cultured for 5 days in the presence or absence of aTc and 1 µM proguanil, stained with 100 nM MitoTracker Red (MitoT), and scored for focal or dispersed MitoT signal in 3 biological triplicate samples (≥30 parasites scored per replicate). Statistical significance was determined by ordinary one-way ANOVA with Tukey’s multiple comparisons test.

The mitochondrial ETC of blood-stage parasites performs two critical functions. It oxidatively recycles ubiquinone and translocates protons, thus polarizing the inner mitochondrial membrane (7). *Plasmodium* parasites also have a redundant mechanism to maintain mitochondrial membrane potential that is independent of the ETC and inhibited by the antimalarial drug proguanil (7). Our prior work on cytochrome *c* biogenesis revealed that parasites can sustain partial defects in the ETC without significantly impairing ubiquinone recycling. However, these defects reduce proton translocation by the ETC, increase reliance on the secondary mechanism to maintain transmembrane potential, and sensitize parasites to growth inhibition by proguanil (23). Based on our hypothesis that PfLYRM7 contributes to Rieske stabilization and ETC function, we wondered whether the lack of a growth phenotype upon PfLYRM7 KD might reflect a similar scenario in which partial ETC dysfunction is masked by a redundant mechanism for membrane polarization. This model predicted that PfLYRM7 KD might enhance parasite sensitivity to proguanil.

To test this model, we treated parasites cultured in +aTc and -aTc conditions with proguanil at a sublethal concentration (1 μM). While 1 µM proguanil had nearly no effect on parasite growth in the presence of aTc, it strongly inhibited growth in PfLYRM7 knockdown (-aTc) parasites after the third cycle (Figure 6C, day 5). To determine whether this growth arrest resulted from impaired mitochondrial polarization, we used MitoTracker Red dye to probe mitochondrial membrane potential in control (+aTc) and PfLYRM7 KD (-aTc) parasites, in the presence or absence of proguanil. Accumulation of MitoTracker dye within mitochondria requires an electrochemical gradient across the inner membrane. Reductions in this gradient prevent mitochondrial uptake of the dye from the parasite cytosol (20, 23, 38, 39). At day 5, PfLYRM7 KD parasites treated with proguanil displayed a dispersed MitoTracker signal indicative of mitochondrial depolarization (Figures 6D and S25). This result supports our model that PfLYRM7 contributes to ETC function and that its knockdown impairs proton translocation, thereby enhancing sensitivity to proguanil.

To directly test the role of PfLYRM7 in Rieske stabilization, we transfected a plasmid for expression of Rieske-2XFLAG into the PfLYRM7 KD line. Immunoblot analysis confirmed that PfLYRM7 KD resulted in a nearly 50% reduction in Rieske-2XFLAG levels (Figure 6B, lanes 1-2), without impacting levels of mitochondrial HSP60. Upon PfLYRM7 KD and DFO treatment, Rieske levels decreased further to ∼25% (Figure 6B, lanes 3-4), mirroring the reduction observed during mACP knockdown (Figures 4D and S26). This additivity suggests that Rieske loss upon mACP KD stems from the dual disruption of mACP roles in PfLYRM7-mediated stabilization and Fe-S cluster biogenesis. This observation provides direct evidence that PfLYRM7 and mACP contribute to Rieske stability. This result also reinforces the conclusion that parasites require only minimal ETC function for ubiquinone recycling during blood-stage growth and can tolerate a ∼50% reduction in Rieske levels with little to no growth defect.

To further evaluate the molecular role of PfLYRM7 in Rieske stability, we recombinantly expressed PfLYRM7 in *E. coli* to test for interactions with mACP and Rieske in the absence of other parasite proteins. Pull-down assays revealed that PfLYRM7-6XHis co-purified with mACP-2XHA, suggesting a direct interaction between these two proteins (Figures 7A and S27). Given that LYRM7 homologs in other eukaryotes stabilize the Rieske Fe-S domain, we performed pull-down experiments with PfLYRM7-6XHis and Rieske Fe-S-2XHA, which supported their association (Figures 7B and S28). Furthermore, immunoprecipitation of mACP from lysates co-expressing full-length Rieske-2XHA, PfLYRM7-6XHis, and mACP-2XFLAG resulted in the co-elution of both PfLYRM7 and Rieske (Figures 7C and S29). Since we were unable to detect an association between mACP and Rieske in the absence of co-expression with PfLYRM7 (Figure S18), this observation suggests that these proteins interact to form a mACP-PfLYRM7-Rieske ternary complex mediated by PfLYRM7, as observed in humans (14, 18).

**Figure 7.**
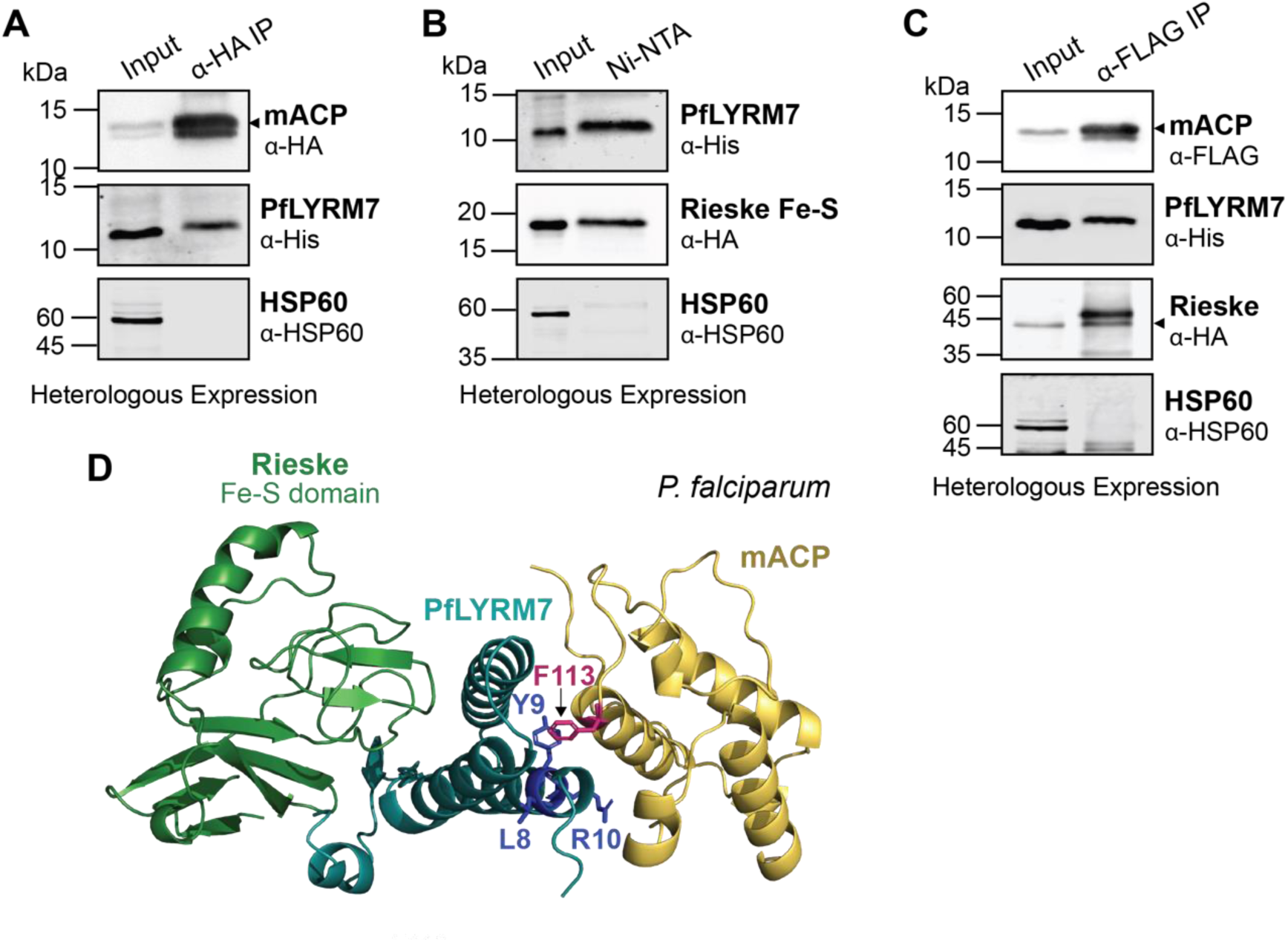
PfLYRM7 binds to mACP and the Fe-S domain of Rieske. (A) Immunoblot of recombinantly expressed mACP-2XHA (∼13 kDa; α-HA) and PfLYRM7 (∼12 kDa; α-His). Lane 1 represents the input lysate, and lane 2 represents the eluate following an α-HA immunoprecipitation (IP), confirming the interaction between mACP and PfLYRM7. (B) Immunoblot of recombinantly expressed Rieske Fe-S domain (∼17 kDa; α-HA) and PfLYRM7 (∼12 kDa; α-His). Lane 1 represents the input lysate, and lane 2 represents the eluate following Ni-NTA pull-down, confirming the interaction between the Rieske Fe-S domain and PfLYRM7. (C) Immunoblot of recombinantly expressed full-length Rieske-2XHA (∼43.5 kDa; α-HA), mACP-2XFLAG (∼13 kDa; α-FLAG), and PfLYRM7-6XHis (∼12 kDa; α-His). Lane 1 represents the input lysate and lane 2 represents the eluate following an α-FLAG immunoprecipitation (IP), confirming the interaction between Rieske, PfLYRM7, and mACP. HSP60 (60 kDa; α-HSP60) was used as a control for specificity in all IPs. (D) AlphaFold3 model of the *P. falciparum* Rieske Fe-S domain (green), PfLYRM7 (teal), and mACP (yellow). Key structural features are highlighted, including the conserved LYR motif within PfLYRM7 (dark blue) and the divergent mACP residue F113 (pink), which is positioned at the interface. AlphaFold modeling was performed using the full-length Rieske protein, but the resulting structures are presented focusing on the Fe-S domain to emphasize the relevant interaction interface.

Because no experimental structure of the mACP-LYRM7-Rieske ternary complex has been determined for any organism, we performed AlphaFold3 modeling to predict its structure in parasites. This analysis predicted that PfLYRM7 acts as a molecular bridge that mediates the interaction between Rieske and mACP (Figure 7D). Specifically, the model predicts that PfLYRM7 interacts with mACP and the Fe-S domain of Rieske through distinct, opposing interfaces, an arrangement that is structurally similar to the mACP-Isd11-Nfs1 ternary complex (25, 27). Likewise, the human Rieske-LYRM7-mACP AlphaFold3 model predicts a similar binding interface, even though human mACP was modeled to include a 14-carbon myristoyl-4′-phosphopantetheine group (Figure S30) based on prior experimental structures of human mACP-Isd11-Nfs11 (25, 27). The parasite mACP lacks an acyl-pantetheine group (20), and its interaction with PfLYRM7 is thus independent of this prosthetic group. Overall, these functional and biochemical results support a model that PfLYRM7 binds mACP and contributes to Rieske protein stability and Complex III function in blood-stage parasites.

## Rieske Function Requires Translocation by BCS1 into Complex III

In yeast and humans, the insertion of the Rieske protein into Complex III requires the AAA-ATPase BCS1, which forms a heptameric chamber that encapsulates the folded Rieske protein, facilitating its translocation across the inner mitochondrial membrane (15, 40). *P. falciparum* BCS1 (PF3D7_0603200) shares 38% sequence identity with human BCS1, with the highest conservation within the functional AAA-ATPase domain (Figure 8A, B). The AAA-ATPase module generally contains two conserved motifs, Walker A and B (41, 42). The Walker A motif, or P-loop, is a glycine-rich loop primarily responsible for ATP binding. The Walker B motif is essential for ATP hydrolysis, featuring a magnesium (Mg^2+^) ion coordinated by a conserved aspartate and a glutamate that serves as the catalytic base to activate a water molecule for phosphate hydrolysis. These motifs are conserved in parasite BCS1 (Figure 8A), suggesting that PfBCS1 performs a canonical function of Rieske translocation coupled to ATP hydrolysis. We detected BCS1 in the Rieske IP-MS pulldown (Figure 1B), further supporting a role in Rieske maturation. Although the function of BCS1 has not been previously studied in *P. falciparum*, genome-wide mutagenesis screens have reported it to be refractory to disruption, suggesting that it fulfills an essential function in parasites (36, 37).

**Figure 8.**
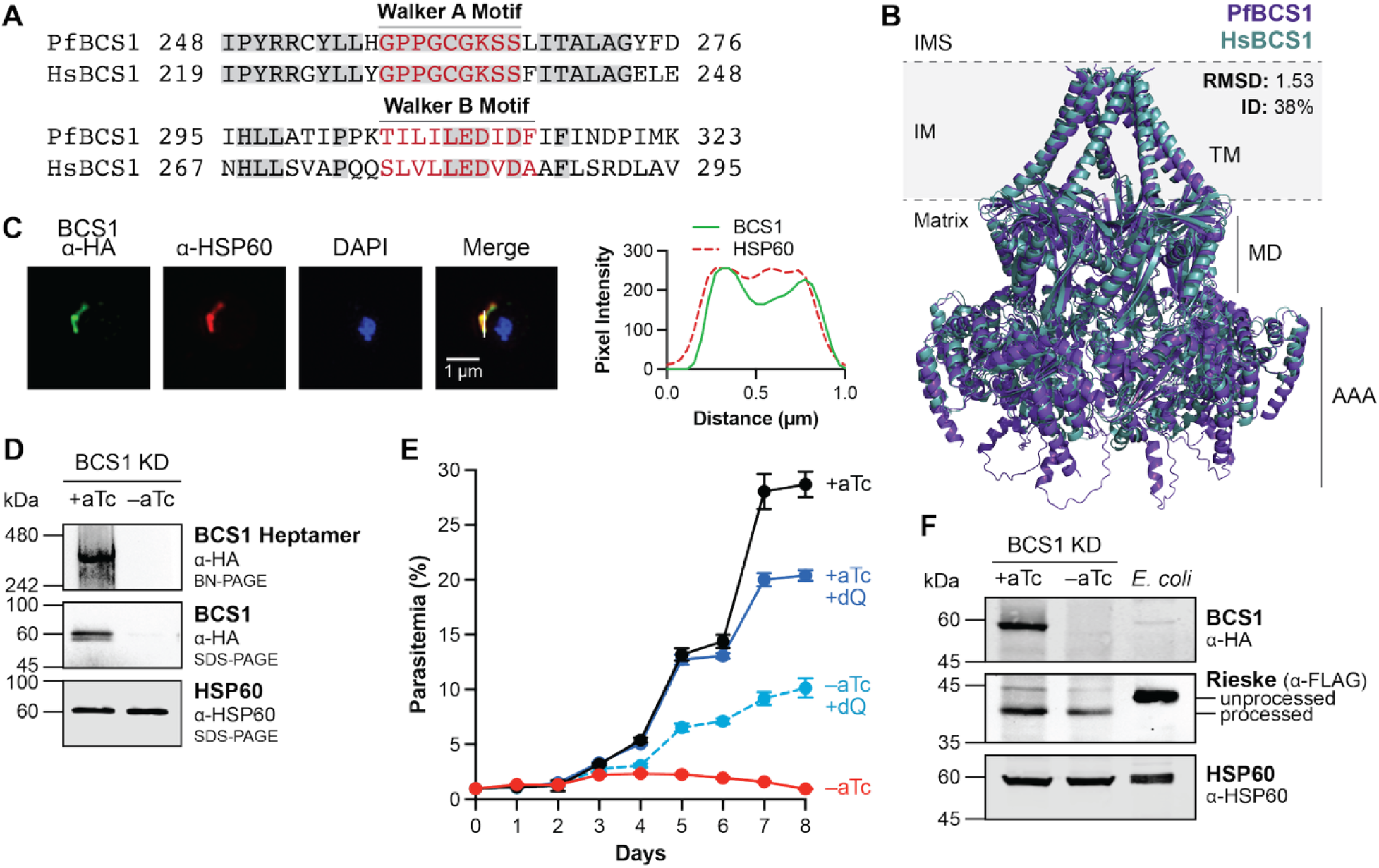
Parasites require BCS1 to translocate processed Rieske across the inner membrane for assembly into Complex III. (A) Sequence alignment of *P. falciparum* (Pf) BCS1 and human (Hs) BCS1, highlighting the conserved Walker A and B motifs within the ATP-binding domain. (B) Heptameric structure alignment of predicted structures for PfBCS1 and HsBCS1, highlighting domain architecture: transmembrane domain (TM), middle domain (MD), and AAA-ATPase domain (AAA). IMS, intermembrane space; IM, inner membrane. Multimeric structure models were generated using AlphaFold3. (C) Immunofluorescence microscopy of endogenously tagged BCS1-5XHA (α-HA), using HSP60 (α-HSP60) as a mitochondrial marker, and DAPI as a nuclear marker. (D) Blue Native (BN)-PAGE (top panel) and SDS-PAGE (bottom two panels) immunoblots of parasites expressing endogenous BCS1-5XHA (∼60 kDa; a-HA) and HSP60 (∼60 kDa; α-HSP60) as a loading control. The assembled BCS1-5XHA heptamer resolves at ∼420 kDa on BN-PAGE. 20 µg of total protein from mitochondrial lysates solubilized with n-Dodecyl-B-D-maltoside (DDM) were loaded for each lane. (E) Synchronous growth assay of PfBCS1 KD parasites cultured ±aTc and ±15 µM decylubiquinone (dQ). The inset displays an immunoblot of BCS1-5XHA (∼60 kDa; α-HA) expression in parasites cultured ±aTc, using HSP60 (∼60 kDa; α-HSP60) as a loading control. (F) Immunoblot analysis of Rieske-2XFLAG (∼42 kDa; α-FLAG) maturation in control (+aTc) and BCS1-depleted (-aTc) parasites (∼60 kDa; α-HA), compared to heterologous expression of full-length Rieske-2XFLAG (∼43.5 kDa; α-FLAG) in *E. coli* as a negative control for no processing. Mitochondrial HSP60 (∼60 kDa; α-HSP60) was used as a loading control.

We edited the endogenous BCS1 locus to encode a C-terminal 5XHA tag and the aptamer/TetR-DOZI system (Figure S31) for conditional KD of the protein. We first tested and confirmed its mitochondrial localization via immunofluorescence microscopy and colocalization with HSP60 (Figures 8C and S32). By immunoblot analysis, we detected BCS1 on BN-PAGE at a size consistent with the expected heptamer and observed a strong reduction in BCS1 levels upon aTc washout by SDS-PAGE (Figures 8D and S33). We next performed parasite growth assays in control (+aTc) and BCS1 KD (-aTc) conditions (Figures 8E and S34). Following BCS1 KD, parasites failed to proliferate during the second cycle (day 3), confirming that BCS1 is essential for blood-stage parasites. Supplementation with dQ substantially rescued parasite growth under -aTc conditions, confirming that the lethal phenotype caused by BCS1 KD involves a primary ETC failure. This result underscores the essential role of BCS1 in ETC function and is consistent with its predicted role in Rieske assembly into Complex III. To monitor Rieske status, we transfected BCS1 KD parasites with a plasmid for episomal expression of Rieske-2XFLAG. Upon BCS1 KD, we observed the accumulation of processed Rieske (Figures 8F and S35). Since mACP pulls down with unprocessed Rieske (Figure 5A), this observation suggests that N-terminal proteolytic processing of Rieske likely occurs downstream of the mACP-PfLYRM7-Rieske interaction but prior to BCS1-mediated translocation and final assembly into Complex III.

## Discussion

The *P. falciparum* mitochondrion has been a critical antimalarial target since atovaquone was introduced as a cytochrome *b* inhibitor in the early 1990s (43), underscoring the organelle’s essential function and its selective vulnerability to therapeutic inhibition. Since then, the mitochondrial ETC has been the focus of intense drug development efforts to identify new targets and mechanisms of action across multiple life-cycle stages in the human host and mosquito vector (3–5, 44–46). These efforts have revealed a complex landscape of functional adaptations by apicomplexan parasites that underscore their evolutionary divergence from well-studied yeast and metazoan organisms (6, 20, 47–49). Here, we elucidate the mechanism of Rieske Fe-S protein biogenesis in *P. falciparum*, revealing multiple molecular and functional adaptations that highlight parasite-specific features of protein assembly as possible therapeutic vulnerabilities.

### A Model for *Plasmodium* Rieske Biogenesis

Based on our findings, we propose the following model for Rieske biogenesis in malaria parasites (Figure 9). Following cytoplasmic translation, Rieske is targeted to the mitochondrion by its electropositive N-terminus and imported into the matrix via the TOM and TIM23 complexes, whose components are annotated by homology but remain experimentally uncharacterized in *P. falciparum* (47). Upon matrix entry, the protein acquires its 2Fe-2S cluster from the iron-sulfur cluster assembly machinery. In this pathway, the NFS1-Isd11-mACP complex provides sulfur (20), while IscA1 (PF3D7_0207200) and IscU (PF3D7_1454500) are thought to coordinate iron insertion and cluster scaffolding, respectively (50, 51). PfLYRM7, bound to mACP, stabilizes the Rieske Fe-S domain and prevents misfolding and aggregation, analogous to prior studies in yeast and mammalian Mzm1/LYRM7 (13, 52). The N-terminus is then minimally processed, retaining most of its sequence, and the mature protein is translocated across the inner mitochondrial membrane by the AAA-ATPase BCS1 for assembly into Complex III. It remains unclear whether LYRM7 binds Rieske only before or after Fe-S cluster acquisition, or remains associated throughout its time in the matrix until BCS1-mediated translocation.

**Figure 9.**
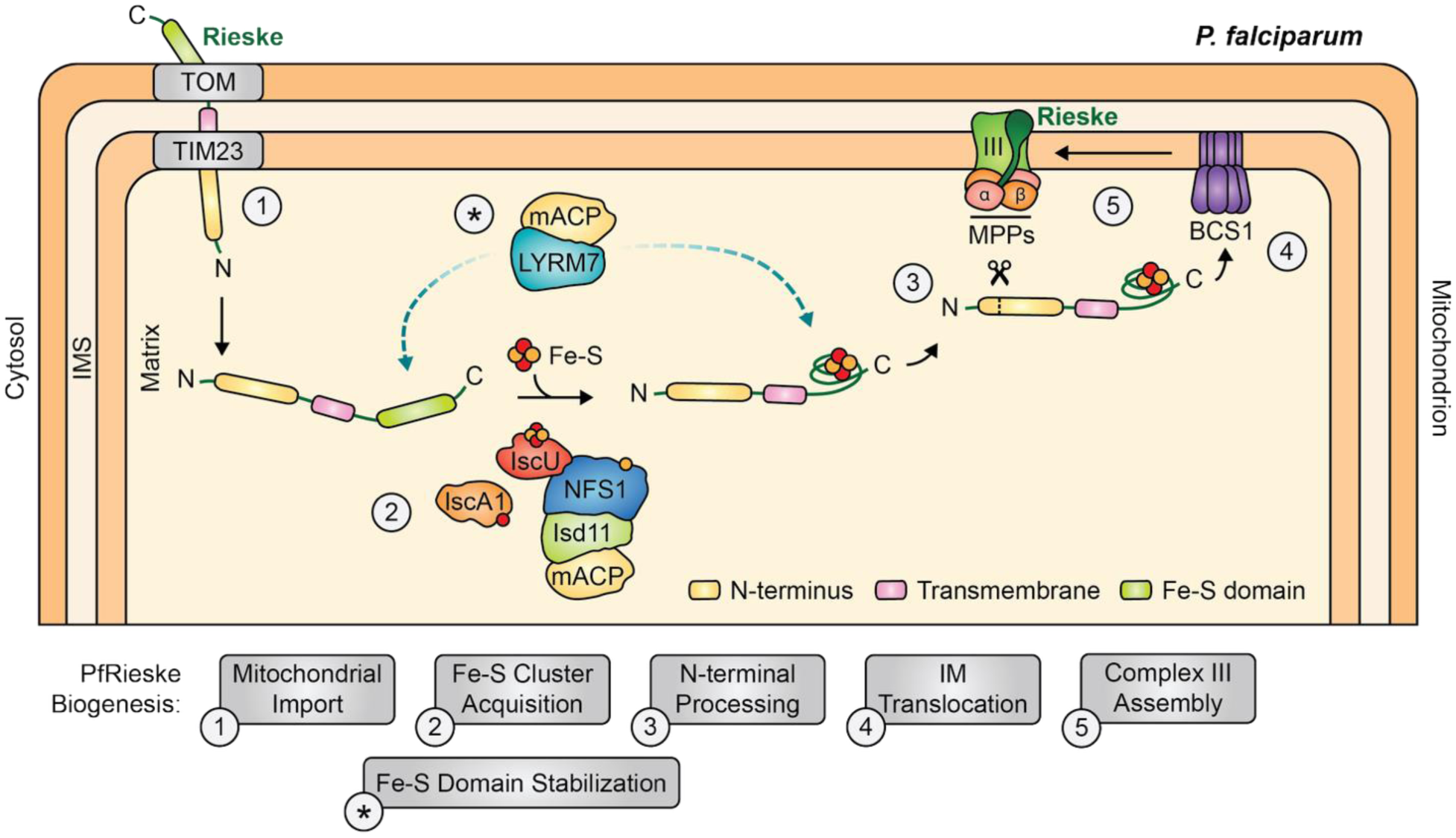
Proposed Model of *P. falciparum* Rieske biogenesis. The maturation of the Rieske iron-sulfur protein follows a multi-step process within the mitochondrion: (1) Import: The Rieske precursor is imported into the mitochondrial matrix via the TOM and TIM23 pathway. (2) Fe-S cluster acquisition: Within the mitochondrial matrix, full-length Rieske acquires an Fe-S cluster provided by the mitochondrial ISC pathway involving the essential NFS1-Isd11-mACP biosynthetic complex. NFS1-Isd11-mACP dimer was not represented for simplicity. (*) Stabilization: PfLYRM7 and mACP form a complex that stabilizes the Rieske Fe-S domain, preventing misfolding and aggregation, with potential interaction before and/or after Fe-S cluster insertion. (3) Processing: The N-terminus of Rieske is proteolytically processed to its mature length. (4) Translocation: The mature Rieske protein is translocated and inserted into the inner mitochondrial membrane by the AAA-ATPase BCS1. (5) Assembly: Mature Rieske is subsequently assembled into the functional Complex III dimer. IM, inner membrane; IMS, inner membrane space; mACP, mitochondrial acyl carrier protein; MPP, mitochondrial processing peptidase.

Recent studies have highlighted the critical role of mitochondrial processing peptidases (MPPs), particularly the MPP-α subunit, in both the composition of *Plasmodium* Complex III and the maturation of imported proteins (22, 53). Similar to parasites, plants lack canonical matrix MPPs and instead use core MPP subunits of Complex III as the processing peptidases, incorporating this proteolytic activity directly into the complex (54, 55). Only a single set of MPP subunits has been identified in *Plasmodium*, and it remains to be tested whether the Complex III-bound subunits carry out all N-terminal processing, or whether a second pool of the same proteins exists in the matrix. Regardless, our data support the model in which PfLYRM7-mACP stabilizes the Rieske precursor in the matrix before and/or after cluster insertion (Figure 9), prior to proteolytic removal of the N-terminal ∼16 residues by the MPP subunits of Complex III. After folding and processing, Rieske dissociates from PfLYRM7-mACP, and the mature protein is translocated into the inner membrane by BCS1, which operates in close spatial proximity to Complex III to facilitate Rieske insertion (40).

The biochemical driving force for removing such a limited region of the Rieske N-terminus is unknown, but it may reflect trimming of residues that functioned in mitochondrial targeting and whose removal favors the assembly and function of the parasite Rieske and its extended N-terminus within Complex III. We speculate that the Rieske N-terminus encodes a mechanism for selective recruitment to the MPP subunits after Fe-S cluster insertion and folding of the C-terminal domain, possibly through conformational changes that expose the N-terminus for recognition and cleavage by the MPP. This cleavage prior to BCS1-mediated translocation contrasts with mammals, where Rieske is processed *in situ* within Complex III after assembly (10).

### Structural and Functional Roles of the Rieske N-Terminal Extension in Complex III

Apicomplexan parasites, including *Plasmodium*, *Toxoplasma gondii*, and *Babesia* spp., retain an unusually high number of proteins with significantly extended N-terminal sequences relative to their eukaryotic orthologs (56). These extensions, together with additional accessory subunits not found in other eukaryotes, contribute to the formation of exceptionally large mitochondrial electron transport chain complexes (48). The Rieske proteins of *P. falciparum* (PF3D7_1439400) and *T. gondii* (TGME49_320220) follow this pattern, with N-terminal extensions of approximately 186 and 320 amino acids, respectively, that are substantially longer than the N-termini of yeast and human Rieske (Figure 3).

The selective pressure to elaborate the Rieske N-terminus in apicomplexan parasites, beyond its expected role in mitochondrial targeting, remains unknown. Unlike yeast and humans, where MPP removes most of the N-terminal sequence, mature *P. falciparum* Rieske retains nearly all of its N-terminus (Figure 3). In mammals, however, the cleaved N-terminal polypeptide is not discarded but incorporated as a stable subunit of Complex III, where it is positioned between the MPP core subunits and is thought to downregulate their activity and restrict further Rieske processing (10–12, 57). The retained N-terminus of *P. falciparum* Rieske may play a similar regulatory role, although its covalent attachment to the transmembrane domain likely imposes different conformational constraints on its positioning within Complex III.

Recent structural studies of *T. gondii* Complex III (PDB 9I4X) by single-particle cryo-electron microscopy provide insights into the possible function of the extended Rieske N-terminus in apicomplexans (8). Although Rieske processing in *T. gondii* has not been studied biochemically, the Complex III structure shows that a substantial portion of the Rieske N-terminal sequence is retained and is positioned between cytochrome *b* and QCR7. By contrast, the cleaved Rieske N-terminus in human Complex III (PDB 5XTE) lies between the MPP subunits (10, 57), whereas cytochrome *b* and QCR7 sit directly adjacent to each other, an interaction essential for cytochrome *b* biogenesis and heme acquisition (58, 59). These findings suggest that the apicomplexan N-terminal extension may play a structural role in Complex III assembly and functional tuning that differs from mammals. The electropositive Rieske N-terminus appears to be disordered by AlphaFold modeling and presumably acquires a defined structure only upon insertion into Complex III. Ongoing structural efforts may soon clarify the architecture of Complex III and the Rieske N-terminal function in *P. falciparum*.

### The Roles of mACP, PfLYRM7, and BCS1 in Rieske Maturation and Complex III Biogenesis

The divergent mACP appears to contribute to Rieske maturation through two distinct mechanisms that reflect its separate, conserved roles in mitochondrial Fe-S cluster assembly and in stabilizing the Rieske precursor before Complex III insertion. In yeast and mammals, mACP binds the LYR-motif proteins Isd11/LYRM4 and Mzm1/LYRM7 to mediate key associations with the Nfs1 cysteine desulfurase and with Rieske, respectively (14, 18). These associations depend on the acyl-phosphopantetheine modification of mACP and, together with other mACP-LYR protein interactions, are proposed to couple ETC assembly to mitochondrial acetyl-CoA levels (17). By contrast, mACP in *P. falciparum* and other apicomplexans lacks acyl-pantetheine modification (20), and thus its roles in Fe-S cluster assembly and Rieske maturation are decoupled from acetyl-CoA sensing and involve divergent interfaces with its partners.

We previously showed that *P. falciparum* mACP interacts with Isd11-Nfs1 to support mitochondrial Fe-S cluster biogenesis (20). Our results here reveal additional mACP functions. Treatment with the iron chelator DFO or loss of the iron transporter DMT1 reduced Rieske protein levels by approximately 40%. Because these treatments deplete cellular iron (28), we interpret this destabilization as an indirect consequence of reduced mitochondrial iron availability, which prevents Rieske from acquiring the Fe-S cluster required for folding of its globular domain and presumably leads to partial degradation by matrix quality-control proteases. However, the loss of Rieske upon mACP KD was substantially greater than upon iron depletion (Figure 4C, D), supporting an additional mACP function in Rieske stability beyond its interaction with Isd11-Nfs1.

Our initial sequence-similarity searches failed to identify a parasite homolog of Mzm1/LYRM7 (20), likely because of its high sequence divergence (Figure 5C), leaving the basis of this secondary role in Rieske stability uncertain. However, structure-based searches identified PF3D7_0405800 as a LYR protein homolog, which was also independently identified by another group (19). Its loss destabilizes Rieske, indicating that PfLYRM7 retains LYRM7 function despite its divergence. Apicomplexans retain only two mitochondrial LYR proteins, compared with 5 to 15 in most other eukaryotes (16, 19). The pronounced divergence of PfLYRM7 contrasts with the much higher conservation of PfIsd11/LYRM4 (PF3D7_1311000). The selective pressures driving this divergence remain unclear but may include expanded interactions between PfLYRM7 and other mitochondrial factors essential at other life-cycle stages. Our results support a model in which mACP stabilizes Rieske through a ternary mACP-PfLYRM7-Rieske complex, as proposed in yeast and mammals (14, 18). Future structural and biochemical studies can define the mACP-PfLYRM7 interface, which likely differs from that in other eukaryotes.

Although PfLYRM7 is dispensable in blood-stage parasites, its loss destabilizes Rieske by ∼50% and reduces Complex III function (Figure 6). Asexual parasites can tolerate reduced ETC function because they rely on cytoplasmic glycolysis for ATP and require only minimal ETC activity for oxidative ubiquinone recycling (7, 60). This tolerance of PfLYRM7 loss by blood-stage parasites is also consistent with yeast studies showing that cells can survive loss of Mzm1/LYRM7 when Rieske is overexpressed (13). We hypothesize that PfLYRM7 is essential in mosquito and human liver stages, when heightened mitochondrial activity supports rapid parasite replication and division (22, 61, 62). Indeed, PfLYRM7 expression is markedly upregulated in stage V gametocytes and ookinetes (63), stages in which Complex III biogenesis is expected to be in high demand. Moreover, prior work showed that a ∼70% reduction in Rieske impairs gametocyte development (21), supporting a likely essential role for PfLYRM7 in gametocyte development and transmission to mosquitoes. Future studies can test whether PfLYRM7 is also essential in liver-stage parasites.

Our study provides a direct test of *P. falciparum* BCS1 function in blood-stage parasites and supports its essential role in the final steps of Rieske maturation. BCS1 KD caused ETC dysfunction, with processed Rieske accumulating in mitochondria. Given the conserved role of BCS1 in translocating Rieske across the inner membrane for assembly into Complex III, we interpret this accumulation as a defect in Rieske translocation and assembly. This observation also supports our model that MPP processing of Rieske precedes BCS1-mediated insertion into Complex III, as BCS1 KD would be expected to cause unprocessed Rieske to accumulate if processing occurred after insertion. Future studies can directly test BCS1 function and identify molecular features that differ from human BCS1 (64), including in mosquito and liver stages, where BCS1 is also expected to be essential. Together, these findings outline a pathway for Rieske biogenesis in *P. falciparum* parasites in which a divergent mACP-PfLYRM7 complex, an unusual N-terminal extension, and BCS1-mediated assembly offer parasite-specific features that may be exploitable for antimalarial intervention. Such therapeutic strategies might target MPP processing of the Rieske N-terminus and other imported proteins, the divergent mACP interface with Isd11 and/or PfLYRM7, or BCS1-catalyzed insertion of Rieske into the ETC.

## Materials and Methods

SI Appendix contains Supporting Methods, Figs. S1-S35, Table S1, SI References, and Legends for Datasets S1-S8.

### Cloning and CRISPR/Cas9 Genome Editing

The gene encoding Rieske (PF3D7_1439400) was PCR-amplified from Dd2 parasite gDNA and cloned into the pTEOE and pTyEOE plasmids (20) in-frame with a C-terminal 2XHA or 2XFLAG tag. Both vectors drive episomal expression from the HSP86 promoter (65, 66) and were co-transfected with a pHTH plasmid encoding the piggyBac transposase to enable genomic integration (67). Full-length and truncated Rieske variants were cloned into pET28a (C-terminal 2XHA or 2XFLAG tag) and PfLYRM7 into pET22b or pETDuet-1 (6XHis tag) for expression in *E. coli*. CRISPR/Cas9 and double-crossover homologous recombination were used to tag Rieske, PfLYRM7 (PF3D7_0405800), and BCS1 (PF3D7_0603200) for inducible knockdown using the aptamer/TetR-DOZI system (24). Correct sequences for all plasmids were confirmed by Sanger or whole-plasmid sequencing. For a complete list of gRNA and homology flank sequences, DNA fragments, and primers used in this study, see Dataset S8.

### Parasite Culturing, Transfection, and Growth Assays

Experiments reported in this study were performed using the *P. falciparum* parasite strain Dd2 (68). Parasite culturing, transfection, and selection were performed as previously described (23). Locus modification was verified in all lines by diagnostic PCR genotyping (Figures S4, S21, and S31). Continuous growth assays were performed in biological quadruplicate on sorbitol-synchronized parasites seeded at 0.5% parasitemia and monitored daily by acridine orange staining and flow cytometry, with treatment groups variably receiving 1 μM anhydrotetracycline (aTc), 15 μM decylubiquinone, 1 μM proguanil, or the corresponding combinations.

### SDS/Blue-Native PAGE and Western Blot Analyses

Expression of endogenous Rieske, PfLYRM7, and BCS1 in blood-stage *P. falciparum* parasites was analyzed in ring-synchronized cultures grown 36 h ±aTc and harvested as second-cycle trophozoites and schizonts, using previously described methods (20) with minor modifications. For BN-PAGE, crude mitochondria were isolated by needle lysis and differential centrifugation, solubilized in 1% digitonin, and resolved on 4-16% Bis-Tris gels. Band intensities were quantified by densitometry using Fiji/ImageJ (69) and analyzed in GraphPad Prism 10. For a complete list of antibodies used in this study and their respective dilutions, see Table S1.

### Immunoprecipitation

Proteins expressed heterologously in *E. coli* and endogenously in parasites were immunoprecipitated from Triton X-100 or digitonin lysates using HA-agarose or anti-HA magnetic beads and eluted with HA peptide; His-tagged proteins were purified by Ni-NTA affinity chromatography.

### Fluorescence Microscopy

Images of fixed/stained and MitoTracker-labeled parasites were taken on DIC/brightfield, DAPI, GFP, and RFP channels using an EVOS M5000 imaging system or a Nikon Eclipse Ti2 inverted microscope equipped with a Yokogawa CSU-W1 confocal scanner unit and Live-SR super-resolution module. Fiji/ImageJ was used to process and analyze images (69). Mitochondrial depolarization was scored in a sample-blinded manner for 30 parasites per condition across three independent experiments. For a complete list of antibodies used in this study and their respective dilutions, see Table S1.

### Sequence and Structural Analyses

Structural models were obtained from the AlphaFold Protein Structure Database (https://alphafold.ebi.ac.uk/) or generated using AlphaFold3 (70), and visualized and aligned in PyMOL (71). Structural and remote sequence homologs of PfLYRM7 were identified using the DALI server (31) and DELTA-BLAST (32), respectively. Orthologues were aligned with CLUSTAL-Omega (72) and analyzed by Maximum Likelihood phylogeny (IQTree version 3.1.1) (34, 73), with ancestral sequences reconstructed in FireProtASR (https://loschmidt.chemi.muni.cz/fireprotasr/) and the resulting tree visualized in version 1.4.4 (35). Alignments of 768 candidate sequences across kingdoms and the raw phylogenetic tree are shown in Dataset S6 and Figure S19, respectively.

### Mass Spectrometry

Mass spectrometry experiments with parasite protein samples isolated by anti-HA-tag IP of endogenous Rieske or mACP were performed as previously described (20, 74, 75). Data were normalized relative to their respective controls as log_2_ raw intensity ratios against the parental Dd2 line (Rieske IP-MS) or log_2_ spectral count ratios against the apicoplast-targeted aACP control (mACP IP-MS), and mitochondrial candidates were identified by GO enrichment and cross-referencing against PlasmoDB (76) and a curated mitochondrial proteome (77, 78), excluding the apicoplast proteome (79). The resulting log_2_ intensity ratios were subsequently plotted using GraphPad Prism 10. The proteomics data are deposited in the MassIVE data repository (https://massive.ucsd.edu) under the identifier MSV000104157.

## Acknowledgements

We thank Dennis Winge, Jaime Sepulveda, and members of the Sigala lab for helpful discussions, and Juan A. Cantres-Vélez for assistance with microscopy. This work was funded by NIH grants R35GM161383 (to PAS) and R35GM153408 (to JAW). JNPA was funded in part by a predoctoral graduate research fellowship from the NSF (Award No. DGE-1747503), an internal grant supplement from the University of Utah, and a predoctoral fellowship from the AHA (Award No. 24PRE1193935). RIO was funded in part by a postdoctoral fellowship from the AHA (Award No. 24POST1200601). NMMP was funded in part by NIH grant R25GM144253 and the IM-PREP research program at the University of Utah. MCM was supported by the Genomics Summer Research for Magnificents Internship and the MD-PhD program at the University of Utah. DNA synthesis and Sanger sequencing, flow cytometry, and fluorescence microscopy were performed at the University of Utah core facilities.

