## Supporting Information for "Mechanisms of Rieske Fe-S Protein Maturation and Assembly into Mitochondrial Complex III in Malaria Parasites"

Paul A. Sigala
Email: p.sigala@biochem.utah.edu


**This PDF file includes:**

Extended Materials & Methods
Figures S1 to S35
Table S1
Legends for Datasets S1 to S8
SI Cited Literature

**Other supporting materials for this manuscript include the following:**

Datasets S1 to S8

### Extended Materials and Methods

#### Cloning

We episomally expressed Rieske-2XHA using a previously generated, reported pTEOE expression plasmid with a human DHFR positive selection cassette (1). The gene encoding Rieske (PF3D7_1439400) lacks introns and was also PCR-amplified from *P. falciparum* Dd2 genomic DNA (primers 1-3) for insertion into the HindIII/BamHI sites of the pTyEOE vector (yeast DHOD positive selection cassette) in frame with a C-terminal 2XFLAG tag. Both pTEOE and pTyEOE vectors drive episomal protein expression using the HSP86 promoter (2, 3) and were co-transfected with a pHTH plasmid encoding the piggyBac transposase to enable genomic integration (4).

Ligation-independent cloning was performed using NEBuilder HiFi DNA Assembly Master Mix (New England Biolabs, E2621), and reactions were transformed into chemically competent DH5$\alpha$ *E. coli*. Transformants were selected on agar supplemented with either kanamycin (GoldBio, 25389-94-0) or carbenicillin (GoldBio, 4800-94-6), as appropriate. Plasmid DNA was purified using the PureLink Plasmid MiniPrep System (Invitrogen, K210011). The sequences of all generated plasmids were verified by Sanger sequencing of inserted regions (University of Utah DNA Sequencing Core) or whole-plasmid sequencing (Plasmidsaurus).

#### CRISPR/Cas9 Genome Editing

Using CRISPR/Cas9-mediated double-crossover homologous recombination, we generated conditional knockdown lines with C-terminal epitope tags and the 10X TetR-DOZI aptamer system (5) for Rieske (PF3D7_1439400; 2XHA; DNA fragment 1, IDT gBlocks), PfLYRM7 (PF3D7_0405800; 3XHA; DNA fragment 2, IDT gBlocks), and BCS1 (PF3D7_0603200; 5XHA; DNA fragment 3, IDT gBlocks). Guide RNA (gRNA) sequences were cloned into the pAIO CRISPR/Cas9 plasmid using ligation independent cloning. Guide RNA (gRNA) sequences targeting Rieske (CATAATGGGAACCGTGACAA; primers 4 and 5) and PfLYRM7 (AAAAGGTAAAAATGAAAGAA; primers 6 and 7) were individually cloned into the pAIO CRISPR/Cas9 vector using ligation independent methods. For BCS1, three distinct gRNA sequences (CTAAGTATAGATGAGAATAG, AAGAACATATGCCCAAGCAA, and TAAGAACATATGCCCAAGCA; primers 8-13) were cloned and pooled for transfection.

Donor repair constructs were assembled in the pMG74 plasmid (6) using ligation-independent cloning. For each target, homology flanks were generated consisting of the 3′ UTR homology region separated from the 3′ end of the coding sequence (excluding the stop codon) by an intervening AflII restriction site. Specifically, donor vectors incorporated 251 bp of coding and 221 bp of 3′ UTR flanks for Rieske, 307 bp of coding and 540 bp of 3′ UTR flanks for PfLYRM7, and 545 bp of coding and 692 bp of 3′ UTR flanks for BCS1. The mACP-1XHA-FLAG and DMT1-5XHA donor plasmids and gRNAs used for gene editing were generated as previously described (1, 7). For a complete list of primers used in this study, see Dataset S8.

#### Parasite Culturing and Transfection

*Plasmodium falciparum* Dd2 (8) parasites were cultured at 2% hematocrit in de-identified human erythrocytes obtained from the University of Utah Hospital blood bank (Salt Lake City, UT). Parasites were maintained in RPMI-1640 medium (Thermo Fisher, 23400021) supplemented with 2.5 g/L Albumax I Lipid-Rich BSA (Thermo Fisher, 11020039), 15 mg/L hypoxanthine (Sigma, H9636), 110 mg/L sodium pyruvate (Sigma, P5280), 1.19 g/L HEPES (Sigma, H4034), 2.52 g/L sodium bicarbonate (Sigma, S5761), 2 g/L glucose (Sigma, G7021), and 10 mg/L gentamicin (Invitrogen, 15750060), as previously described (9). Parasites were maintained at 37 °C in 90% $N_2$, 5% $CO_2$, and 5% $O_2$.

Parasite-infected cultures were transfected by electroporation in 1X Cytomix containing 50-100 µg of DNA using a Bio-Rad Gene Pulser Xcell system (0.31 kV, 925 µF) in 0.2 cm cuvettes. Parasites were recovered for 96 hours in drug-free media and then selected for plasmid resistance using 6 µM Blasticidin-S (Gold Biotechnology, B-800–100), 2 µM DSM1 (10), or 5 nM WR99210 (Jacobus Pharmaceuticals, HY-116387). Parasites modified with the TetR-DOZI aptamer system were maintained in 1 µM anhydrotetracycline (aTc; Cayman Chemicals, 10009542). Parasites returning from positive selection were genotyped by genomic PCR.

We verified locus modification across all lines by diagnostic PCR genotyping. For Rieske-2XHA (primers 14-19) and PfLYRM7-3XHA (primers 14-15, 20-22) KD parasites, initial cultures returning from transfection and positive selection exhibited a polyclonal mixture of unedited and edited loci. Following clonal isolation by limiting dilution, PCR analysis confirmed exclusive presence of the modified locus (Figures S4 and S21). In contrast, BCS1-5XHA KD parasites (primers 14-15, 23-26) showed complete genomic integration prior to cloning, with no evidence of an unmodified locus (Figure S31).

For growth assays, the medium was supplemented with 15 µM decylubiquinone (dQ, Cayman Chemicals, 55486005) or 1 µM proguanil (Sigma, 637321), dissolved in DMSO, to a final DMSO concentration in the culture of ≤0.3%.

#### Parasite Growth Assays

For growth assays, parasites were synchronized to the ring stage by treatment with 5% D-sorbitol (Sigma S7900) for 30 min. Following treatment, cultures were washed three times in PBS (pH 7.5) and split into the experimental groups: untreated, 1 µM aTc-treated, 15 µM dQ-treated, 1 µM PRG-treated, or the corresponding combination treatments. Parasites were adjusted to an initial parasitemia of 0.5% and maintained over several cycles with daily media changes in biological quadruplicate. Growth was monitored daily by flow cytometry: 20 µL of resuspended culture from each replicate was diluted into 180 µL of 1.0 µg/mL acridine orange (Invitrogen A3568) in PBS (pH 7.5) and analyzed on a BD FACSCelesta (using SSC-A, FSC-A, PE-A, FITC-A, and PerCP-Cy5-5A channels). Parasitemia values are presented as the mean ± standard deviation of four biological replicates and were analyzed using GraphPad Prism 10.

#### Recombinant Protein Expression

We recombinantly expressed mACP-2XHA using a previously generated pET28a expression construct (Novagen, 69864) (1). To express full-length Rieske-2XHA, a DNA fragment (DNA fragment 4) including the full coding sequence was commercially synthesized (IDT gBlocks), and a 2XHA epitope tag was cloned into the pET28a vector at the NcoI/XhoI restriction sites. An equivalent construct having a C-terminal 2XFLAG tag (Rieske-2XFLAG) was subsequently generated by PCR-mediated epitope swapping (primers 27-30). Truncated Rieske variants encoding the predicted mature protein (lacking the N-terminal 13 amino acids following processing, primers 31 and 32), the N-terminal domain (primers 32-35), or the catalytic Fe-S domain (primers 32 and 36) were subsequently generated by subcloning the corresponding sequence fragments into the same pET28a backbone. All truncated variants had a 2XHA C-terminal epitope tag.

To express PfLYRM7-6XHis, the full coding sequence was amplified (primers 37 and 38) and cloned into the pET22b vector (Novagen, 69744) at the NdeI/XhoI restriction sites. For co-expression studies, PfLYRM7-6XHis was subcloned into pETDuet-1 (EMD Biosciences, 71146) using primers 39 and 40 at the NdeI/AvrII restriction sites. Also, the mACP-2XFLAG DNA fragment (DNA fragment 5) was commercially synthesized (IDT gBlocks) and cloned into pETDuet-1 at the NcoI/NotI restriction sites. Expression plasmids were transformed into chemically competent *E. coli* BL21/DE3 cells.

*E. coli* cultures were grown in 50 mL volumes of LB medium supplemented with kanamycin (50 µg/mL) and/or carbenicillin (100 µg/mL) at 37°C until an optical density ($OD_{600}$) of 0.5 was reached. Protein expression was subsequently induced by the addition of 1 mM Isopropyl β-D-1-thiogalactopyranoside (IPTG; GoldBio, 367-93-1), and cultures were incubated at 20°C overnight. Alternatively, protein expression was induced using ZYP-5052 auto-induction medium. To prepare the medium, ZY base was supplemented with 1X NPS, 1X 5052, 1 mM $MgSO_4$, and the appropriate antibiotic. Growth was initiated at 37°C with agitation until an $OD_{600}$ of 1.0 was reached, at which point the temperature was reduced to 20°C for overnight expression.

#### Immunoprecipitation

For pulldown experiments of proteins expressed heterologously in *E. coli*, bacterial pellets were lysed in 1 mL of 1% Triton X-100 (Sigma, 9002931) in 1 X PBS (pH 7.5) supplemented with protease inhibitor cocktail (Thermo Fisher, A32955). Pellets were dispersed by brief sonication (30% amplitude, 0.5 s pulses, 20 cycles; repeated three times with cooling on ice between rounds) using a Branson sonicator equipped with a microtip probe, followed by incubation for 1 h at 4°C on a rotator. Lysates were clarified by centrifugation at 21,100 g for 5 min at 4°C.

Immunoprecipitation (IP) was performed using HA-agarose beads (Thermo Fisher, 26181) for lysates containing HA-tagged proteins. 20 µL of HA-agarose was equilibrated with three washes of 500 µL 1% Triton X-100 in 1X PBS. Approximately 500 µg of lysate supernatant was added to the equilibrated resin and incubated overnight at 4°C with rotation. The resin was washed three times with 500 µL of 1% Triton X-100 in 1X PBS. For elution, beads were incubated with 1 mg/mL HA peptide dissolved in 1% Triton X-100 in 1X PBS and rotated overnight at 4°C. Following incubation, samples were centrifuged at maximum speed for 1 min, and the supernatant containing the eluted proteins was collected. Samples were stored at -20°C.

For His-tagged proteins, Ni-NTA pulldowns were performed using 30 µL of Ni-NTA resin (Thermo Scientific, 88222). The resin was equilibrated with three 500 µL washes of 1X PBS containing 5 mM imidazole. Lysate supernatants were added to the resin and incubated at 4°C with rotation. The resin was washed three times with 500 µL of 1X PBS containing 50 mM imidazole, and bound proteins were eluted in 100 µL of 1X PBS containing 500 mM imidazole.

To maximize protein loading, proteins were precipitated by adding 10 µL of 100% trichloroacetic acid (Sigma, T6399) and incubated on ice for 30 min, followed by centrifugation at maximum speed for 10 min. The protein pellet was washed with 500 µL of cold (-20°C) 100% acetone, centrifuged at maximum speed for 10 min, and the supernatant was discarded. Residual acetone was removed by incubating the open tube at 65°C for 3 min. Finally, samples were resuspended in 10 µL of 10% SDS (in 1% $NH_4OH$) and 10 µL of 2X SDS sample buffer, then used immediately or stored at -20°C.

#### Parasite Lysis and Protein Extraction

Parasites (50 mL) were harvested at 15-18% parasitemia by centrifugation, then treated with 0.05% saponin (Sigma, 84510) in 1X PBS (pH 7.5) for 5 min at room temperature to lyse erythrocytes. The suspension was centrifuged at 3,005 g for 30 min at 4°C to pellet the parasites. The resulting parasite pellets (from 50 mL cultures) were lysed in 500 µL of 1% Triton X-100, prepared in cold 1X PBS supplemented with protease inhibitor cocktail. Lysates were incubated at 4°C for 1 h on a rotator and subsequently clarified by centrifugation at 2,400 g for 10 min at 4°C. Total protein concentration was quantified using the Lowry method (11).

#### Mitochondrial Isolation

Parasites were harvested as described above and stored at -80ºC. For mitochondrial isolation, pellets were thawed on ice and resuspended in MEST buffer (20 mM Tris-HCl, pH 7.4; 250 mM D-sorbitol; 1 mM EDTA, pH 8.0) supplemented with EDTA-free protease inhibitor cocktail (Thermo Fisher, J61852.XF). Parasites were lysed by 10 passages through a 25-gauge needle, followed by 20 passages through a 27-gauge needle. Cellular debris and unlysed parasites were removed by two sequential centrifugation steps at 6,000 g for 10 min at 4°C. The supernatant was then centrifuged at 17,000 g for 15 min at 4°C to recover the crude mitochondrial fraction. Total protein concentration was quantified using the Lowry method (11). Mitochondrial fractions were isolated exclusively for BN-PAGE analyses.

#### SDS/Blue-Native PAGE and Western Blot Analyses

To evaluate expression levels in the parasite knockdown lines, parasites were synchronized to the ring stage using 5% D-sorbitol and cultured for 36 h ±aTc. Cultures were harvested as second-cycle trophozoites and schizonts and subsequently analyzed via SDS-PAGE or Blue Native PAGE (BN-PAGE). For BN-PAGE analyses, mitochondria were isolated as described above.

For SDS-PAGE, 50 µg of protein was prepared in 1X SDS sample buffer supplemented with 5% β-mercaptoethanol, heated at 65°C for 5 min, and resolved on 12%-15% polyacrylamide gels. Proteins were transferred to nitrocellulose membranes, which were then blocked in 5% skim milk in 1X PBS for 1 h at room temperature. Membranes were probed overnight at 4°C with primary antibodies (1:1,000 dilution). Following three washes in 1X Tris-buffered saline (TBS) supplemented with 0.05% Tween-20 (TBST; Millipore, P1379), membranes were incubated with secondary antibodies (1:2,000 dilution) for 1 h at room temperature. After three additional washes in TBST, membranes were imaged using a LI-COR Odyssey CLx or Invitrogen/Thermo Fisher iBright 1500 imager. Band intensities were quantified by densitometry using ImageJ and analyzed in GraphPad Prism 10.

For BN-PAGE, 20 µg of mitochondrial protein was mixed with 1X Native PAGE sample buffer (Invitrogen, BN2003) supplemented with Digitonin (GoldBio, D-180) or n-Dodecyl-B-D-maltoside (DDM; GoldBio, DDM5) in a 10:1 detergent:protein ratio, and incubated on ice for 15 min. Samples were centrifuged at 17,000 g for 10 min, and 20 µL of the supernatant was resolved on a Native PAGE 4–16% Bis-Tris gel (Invitrogen, BN1002BOX). Proteins were transferred to a PVDF membrane (Bio-Rad, 1620177), which was pre-wetted in 70% methanol. Membranes were subsequently destained in 70% methanol, washed in TBST, blocked, and probed with primary antibodies as described above. Membranes were then incubated with HRP-conjugated secondary antibodies, washed, and developed using SuperSignal West Pico PLUS chemiluminescent substrate (Thermo Fisher, 34577). Immunoblots were imaged using an Invitrogen/Thermo Fisher iBright 1500 imager. For a complete list of antibodies used in this study and their respective dilutions, see Table S1.

#### Fluorescence Microscopy

To determine mitochondrial localization, we performed immunofluorescence assays on infected red blood cells (~5% parasitemia). Red blood cells were washed once with PBS and diluted to a hematocrit of 0.1% in PBS. The cell suspension was settled onto poly-D-lysine coated coverslips for 30 min at room temperature. Coverslips were rinsed with PBS, fixed with 4% paraformaldehyde in PBS for 30 min, and permeabilized with 0.1% Triton X-100 in PBS for 5 min. Coverslips were blocked with 3% BSA in PBS for 30 min and incubated for 1 h with primary antibodies against the HA epitope and the mitochondrial marker HSP60 (diluted in 1% BSA in PBS). Samples were washed twice with PBS for 5 min under gentle agitation and incubated with appropriate fluorophore-conjugated secondary antibodies for 1 h. Following two PBS washes, coverslips were dehydrated through a graded ethanol series (70%, 90%, and 100%), air-dried, and mounted using ProLong Diamond Antifade Mountant with DAPI (Thermo Fisher Scientific, P36990). Images were acquired using a Nikon Eclipse Ti2 inverted microscope with a Yokogawa CSU-W1 Confocal Scanner Unit (with 50 µm pinhole disk), a Gataca Systems Live-SR Super Resolution Module, an Apo TIRF 100X Oil DIC N2 objective, and a Teledyne Kinetix22 Back Thinned sCMOS Camera (6.5 µm pixel size and 2400 X 2400 sensor). Images were acquired using the Nikon NIS-Elements AR/HC software (versions 5.42 or 6.02), and raw z-stacks were deconvoluted using NIS-Elements Batch

Deconvolution (5.30.01) in automatic mode. Images were analyzed using Fiji (version 2.16.00) (12). For a complete list of antibodies used in this study and their respective dilutions, see Supplemental Table S1.

To assess mitochondrial depolarization in PfLYRM7 knockdown parasites, synchronized cultures were maintained for 5 days under four experimental conditions: in the presence of aTc (+aTc), in the absence of aTc (−aTc), or co-treated with 1 µM proguanil in the presence or absence of aTc (+aTc +PRG and −aTc +PRG). Prior to imaging, cultures were treated with 100 nM MitoTracker Red (Thermo Fisher, M7512) for 30 minutes, then imaged as third-cycle trophozoites or schizonts. A total of 30 parasites per condition across three independent experiments were scored in a sample-blinded manner for either focal or dispersed MitoTracker signal. Images were acquired using the EVOS M5000 imaging system (DIC/brightfield and RFP channels) and processed in ImageJ, with all brightness and contrast adjustments applied on a linear scale.

#### Sequence and Structural Homology Searches

Structural models for human and *P. falciparum* LYRM7 were obtained from the AlphaFold Protein Structure Database (https://alphafold.ebi.ac.uk/). Structural models for human and parasite heptameric BCS1, as well as the Rieske-LYRM7-mACP complex, were generated using AlphaFold3 (13). For the human Rieske-LYRM7-mACP complex, we included a 4′-phosphopantetheine (4′-PP; CCD: PNS) and a 14-carbon myristic acid (CCD: MYR) with mACP to approximate its canonical acylated form. The X-ray crystallographic structure of human Isd11 was retrieved from the Protein Data Bank (PDB 5USR) (14). Protein models were visualized and analyzed using PyMOL (15).

To identify and characterize PfLYRM7, we utilized sequence-based and structure-based homology searches. We utilized the DALI server (16) to identify LYR structural homologs from both the PDB and AlphaFold-predicted models. To assess remote sequence homology, we used DELTA-BLAST (17) to search conserved domain protein sequence databases.

#### Sequence Alignment and Phylogenetic Analysis of PfLYRM7

The entire amino acid sequence from PfLYRM7 (PF3D7_0405800) was queried using the DELTA-BLAST algorithm (NCBI) to identify orthologues within eukaryotic clades and kingdoms (17). Hits with E-values below 0.005 were selected. Identified orthologues were analyzed by sequence alignment using the CLUSTAL-Omega algorithm (EMBL-EBI) (18), in conjunction with Maximum Likelihood (ML) phylogeny analysis (IQTree version 3.1.1) (19, 20), to screen out sequences without a canonical LYR motif and unique sequence modifications present in single species, including variable N-terminal regions. To simplify the phylogenetic analysis, alignments of 768 candidate sequences (Dataset S6) across kingdoms were uploaded to the FireProt-ASR webpage (https://loschmidt.chemi.muni.cz/fireprotasr/) to generate hypothetical ancestral sequences from the identified clusters (21). The resulting ML tree, composed of ancestral sequence reconstruction (ASR) nodes, was visualized using FigTree version 1.4.4 (22). The raw phylogenetic tree is shown in Figure S19.

#### Mass Spectrometry

Parasites (50 mL cultures) were lysed as described above, using either 1% Triton or 1% Digitonin in cold 1X PBS supplemented with protease inhibitors. To perform IPs, 30 µL of anti-HA magnetic beads (Thermo Fisher, 88836) were equilibrated in 170 µL of cold 1X Tris-buffered saline (20 mM Tris, pH 7.6; 150 mM NaCl) + 0.05% Tween-20 (TBS-T) and collected using a magnetic stand. The clarified parasite lysate supernatants (1 mL) were added to the equilibrated beads and incubated for 1 hour at 4°C with rotation. Following incubation, the beads were washed three times with ice-cold 1X TBS-T. Bound proteins were eluted with 100 µL 1X-HA peptide or 8 M urea (in 100 mM Tris, pH 8.8; replicate 2), and stored at -20°C. For mass spectrometry analysis, the IP eluates were precipitated by adding 10 µL of 100% trichloroacetic acid and incubated on ice for 30 min, followed by centrifugation at maximum speed for 10 min. The protein pellet was washed with 500 µL of cold (-20°C) 100% acetone, centrifuged at maximum speed for 10 min, and the supernatant was discarded. Finally, the protein pellets were air-dried for 30 minutes and stored at -20°C until further analysis.

To identify Rieske and mACP-interacting proteins, immunoprecipitated samples were reduced with 5 mM Tris(2-carboxyethyl)phosphine and alkylated with 10 mM iodoacetamide. Proteins were then enzymatically digested by sequentially adding trypsin and Lys-C, following established protocols (23, 24). The resulting peptides were desalted using Pierce C18 tips (Thermo Fisher, 89873), dried, and resuspended in 5% formic acid. Peptide samples (~1 µg) were loaded onto a 25-cm fused silica capillary (75 µm i.d.) packed in-house with C18 reversed-phase resin (1.9 µm, 100 Å pores; Dr. Maisch GmbH). Chromatographic separation was achieved over a 140-minute water-acetonitrile gradient (Buffer A: water, 3% DMSO, 0.1% formic acid; Buffer B: acetonitrile, 3% DMSO, 0.1% formic acid) at a flow rate of 200 nL/min on a Dionex Ultimate 3000 UHPLC system. Eluted peptides were ionized at 2.2 kV and analyzed by tandem mass spectrometry on an Orbitrap Fusion Lumos mass spectrometer. We employed a data-dependent acquisition method, performing a full MS1 scan (resolution=120,000) followed by MS2 scans (resolution=15,000) within a 3 s cycle time. Proteomic data were processed using distinct pipelines for each dataset. For the Rieske IP-MS dataset, raw mass spectrometry files were analyzed using MaxQuant (version 2.1.1.0) with the built-in Andromeda search engine against the *P. falciparum* 3D7 database, using a decoy-estimated false discovery rate (FDR) of less than 1% at both the peptide-to-spectrum match and protein levels; protein quantification was based on raw intensity values. For the mACP IP-MS dataset, data were processed using the Integrated Proteomics Pipeline 2 (IP2; Integrated Proteomics Applications, San Diego, CA). Searches were performed against the *P. falciparum* 3D7 database using ProLuCID, and peptide-to-spectrum matches were filtered by DTASelect to achieve a decoy-estimated FDR of less than 1%. The proteomics data are deposited in the MassIVE data repository (https://massive.ucsd.edu) under the identifier MSV000104157.

Data were normalized relative to their respective controls by calculating the $\log_2$ ratio of raw protein intensities against the parental Dd2 line for Rieske IP-MS, and the $\log_2$ ratio of spectral counts against the aACP control for mACP IP-MS. These parasite lines were previously generated (1, 25). Given that aACP is localized to the apicoplast, it provides a robust negative control for mitochondrial interactions. To identify mitochondrial candidates from the Rieske and mACP IP-MS datasets, we cross-referenced all detected hits against PlasmoDB (26). We performed Gene Ontology (GO) enrichment analyses to isolate proteins with predicted mitochondrial localization. To strengthen this classification, we cross-referenced our results with a curated mitochondrial proteome (27, 28) to ensure high confidence organellar targeting and excluded proteins previously identified in the apicoplast proteome (29). The resulting $\log_2$ intensity ratios were subsequently plotted using GraphPad Prism 10.

### Supplemental Figures

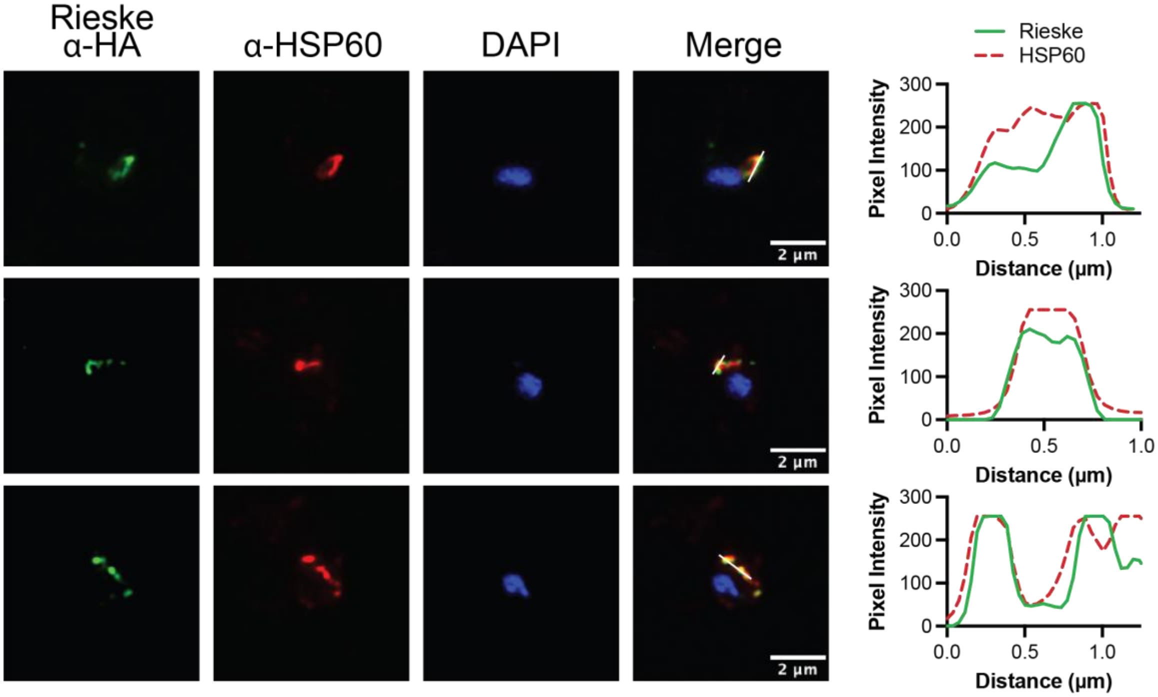


**Figure S1. Rieske localizes to the parasite mitochondrion.** Additional immunofluorescence microscopy of episomal Rieske-2XHA (α-HA), mitochondrial HSP60 (α-HSP60), and DAPI nuclear stain. The intensity plot to the right of each image series shows the overlap in pixel intensities between HA and HSP60 as a function of distance along the white line in the merged image.

**A**

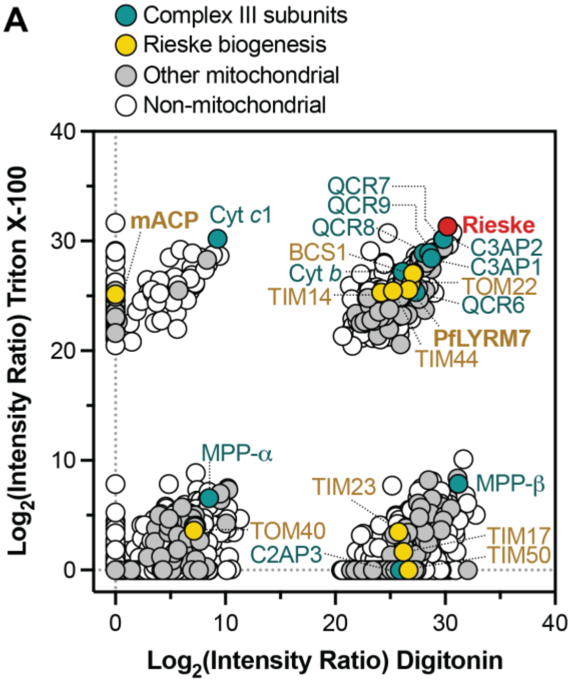


**B**

| | | $Log_2$(Intensity Ratio) | |
|---|---|---|---|
| **Subunit** | **Gene ID** | **Digitonin** | **Triton** |
| Rieske | PF3D7_1439400 | 30.211 | 27.194 |
| Cyt *b* | PF3D7_MITO2300 | 26.105 | 27.194 |
| Cyt *c*1 | PF3D7_1462700 | 9.270 | 30.201 |
| QCR6 | PF3D7_1426900 | 27.331 | 25.350 |
| QCR7 | PF3D7_1012300 | 29.781 | 30.178 |
| QCR8 | PF3D7_0306000 | 28.014 | 28.894 |
| QCR9 | PF3D7_0622600 | 28.523 | 28.921 |
| MPP-α | PF3D7_0523100 | 8.520 | 6.555 |
| MPP-β | PF3D7_0933600 | 31.190 | 7.868 |
| C3AP1 | PF3D7_0722700 | 28.734 | 28.436 |
| C3AP2 | PF3D7_1326000 | 29.829 | 30.180 |
| C3AP3 | PF3D7_0817800 | 25.865 | NA |

**C**

Detergent: Triton X-100
Detections: 13

N-terminus   Transmembrane domain   Fe-S domain

```
> Pf_Rieske(PlasmoDB PF3D7_1439400) 355 aa
MNNIKYVELFYKCKIFRKNGLNRIIRRNGGTFNHNIKENERIPPASEDPSYKNLFDHAEDIKLWEI
EEKQNVSHKKVEDLSELVEPSNHPHQYEGIFARTRYAHYNQTAEPVFPRKPDLEKGELASGANVTR
TDVWHNPKEPAIVSIGKFEPRNFRPAGYAENCPNPESINSDHHPDFREYRLRSGNEDRRSFMYFIS
ASYFFIMSSIMRSAICKSVHFFWISKDLVAGGTTELDMRTVNPGEHVVIKWRGKPVFVKHRTPEDI
QRAKEDDKLIQTMRDPQLDSDRTIKPEWLVNIGICTHLGCVPAQGGNYSGYFCPCHGSHYDNSGRI
RQGPAPSNLEVPPYEFVDENTIKIG
```

Detergent: Digitonin
Detections: 10

N-terminus   Transmembrane domain   Fe-S domain

```
> Pf_Rieske(PlasmoDB PF3D7_1439400) 355 aa
MNNIKYVELFYKCKIFRKNGLNRIIRRNGGTFNHNIKENERIPPASEDPSYKNLFDHAEDIKLWEI
EEKQNVSHKKVEDLSELVEPSNHPHQYEGIFARTRYAHYNQTAEPVFPRKPDLEKGELASGANVTR
TDVWHNPKEPAIVSIGKFEPRNFRPAGYAENCPNPESINSDHHPDFREYRLRSGNEDRRSFMYFIS
ASYFFIMSSIMRSAICKSVHFFWISKDLVAGGTTELDMRTVNPGEHVVIKWRGKPVFVKHRTPEDI
QRAKEDDKLIQTMRDPQLDSDRTIKPEWLVNIGICTHLGCVPAQGGNYSGYFCPCHGSHYDNSGRI
RQGPAPSNLEVPPYEFVDENTIKIG
```

**Figure S2. Immunoprecipitation-mass spectrometry of the Rieske protein.** (A) Proteins detected by a-HA immunoprecipitation and mass spectrometry (IP-MS) of Dd2 parasites expressing Rieske-2XHA or untagged parental Dd2 parasites following lysis with Triton X-100 or digitonin. Mitochondrial proteins are shown in gray, known Complex III subunits are highlighted in teal, and Rieske biogenesis factors are shown in yellow. Axes display the $log_2$ ratio of protein intensities between tagged and untagged Dd2 parasites. (B) Complex III subunits detected by IP-MS across replicates. (C) Rieske tryptic peptides detected (highlighted in gray) following trypsin digestion for IP-MS. Different shades of gray were used to distinguish adjacent peptides.

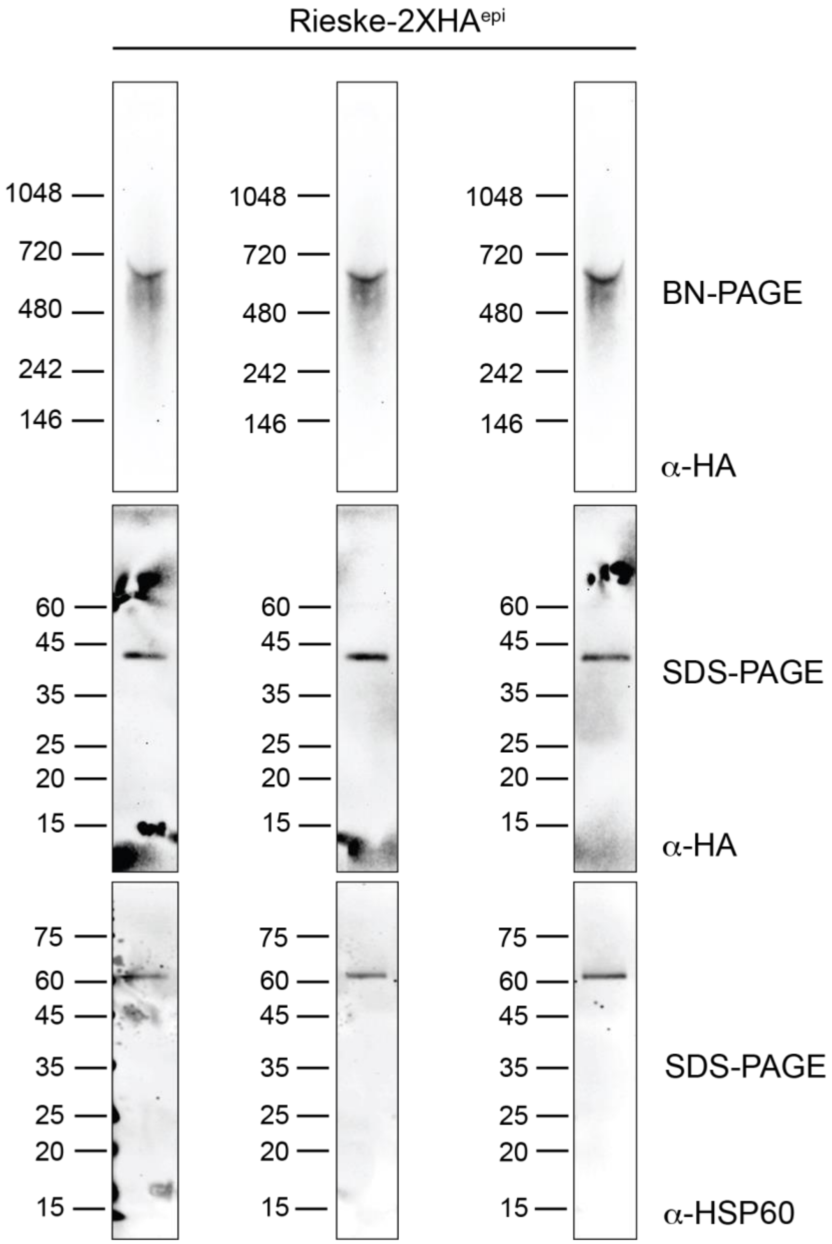


**Figure S3. Episomal Rieske-2XHA assembles into Complex III.** Uncropped Blue-Native (BN)-PAGE and SDS-PAGE immunoblots probing episomal Rieske-2XHA (α-HA) and HSP60 (α-HSP60). Assembled Complex III containing episomal Rieske-2XHA is resolved at ~720 kDa on BN-PAGE.

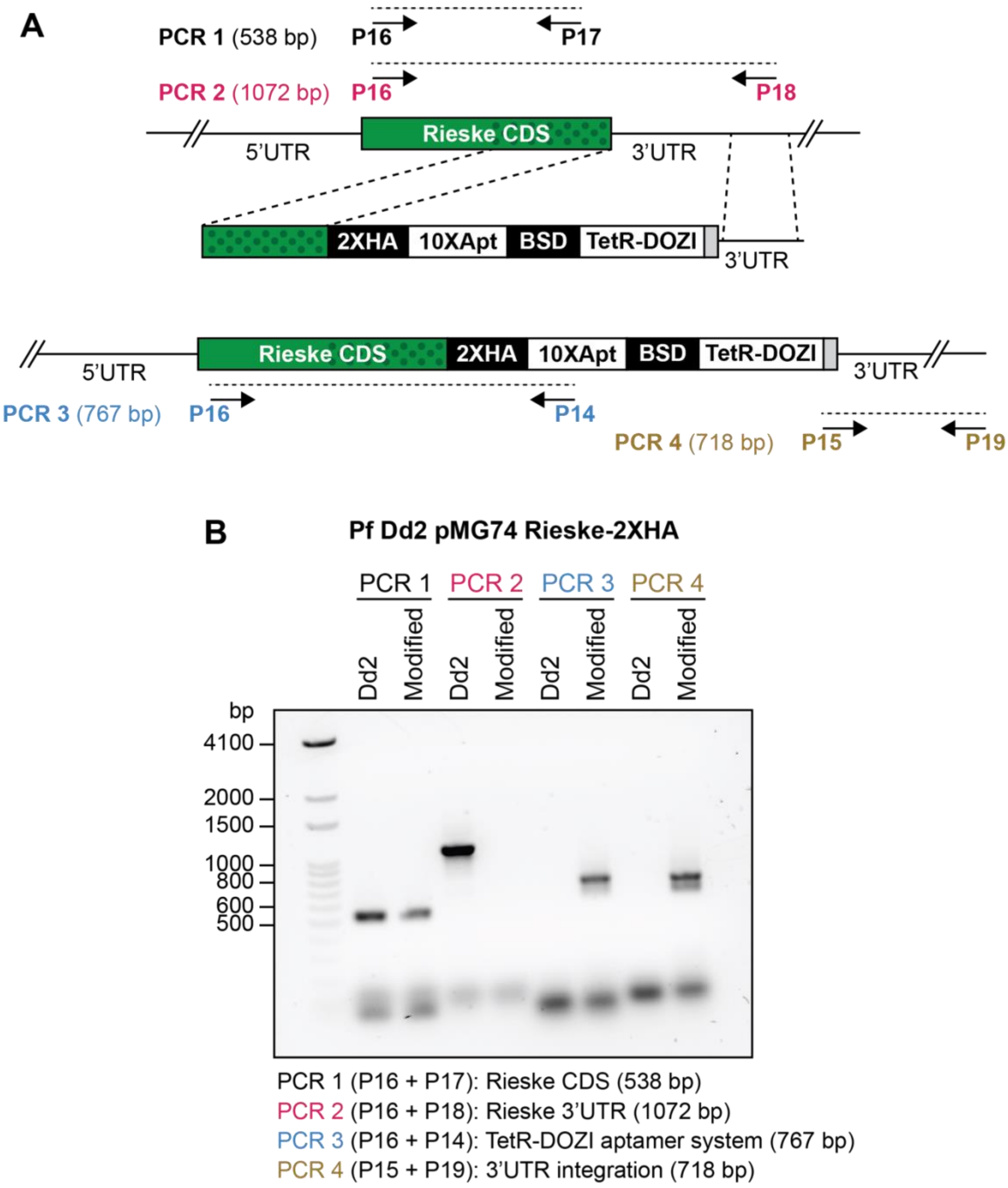


**Figure S4. Genotyping Rieske integration in Dd2 parasites.** (A) Schematic model for editing the chromosomal *P. falciparum* Rieske (PF3D7_1439400) gene to encode a C-terminal 2XHA epitope tag and the aptamer/TetR-DOZI system. BSD (blasticidin S-deaminase) is the resistance cassette, and Apt represents the aptamer. PCR primer sites are indicated with a “P”, along with the expected amplicon sizes (in base pairs, bp). The BSD and TetR-DOZI cassettes are depicted schematically and do not reflect their actual orientation on the plasmid. (B) Genotype PCR analysis confirming on-target integration of the 3’ aptamer/TetR-DOZI cassette at the Rieske locus in Dd2 parasites (“Modified”), with parental Dd2 parasites serving as a negative control for integration.

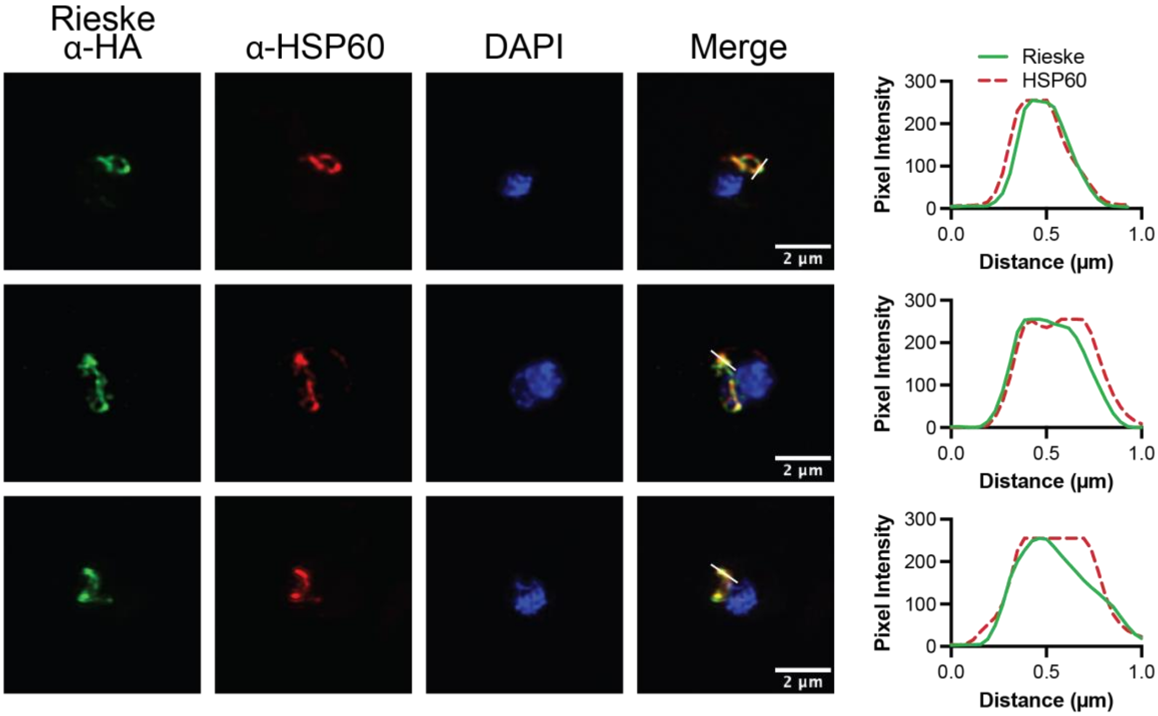



**Figure S5. Rieske localizes to the parasite mitochondrion**. Additional immunofluorescence microscopy of endogenous Rieske-2XHA (α-HA), mitochondrial HSP60 (α-HSP60), and DAPI nuclear stain. The intensity plot to the right of each image series shows the overlap in pixel intensities between HA and HSP60 as a function of distance along the white line in the merged image.

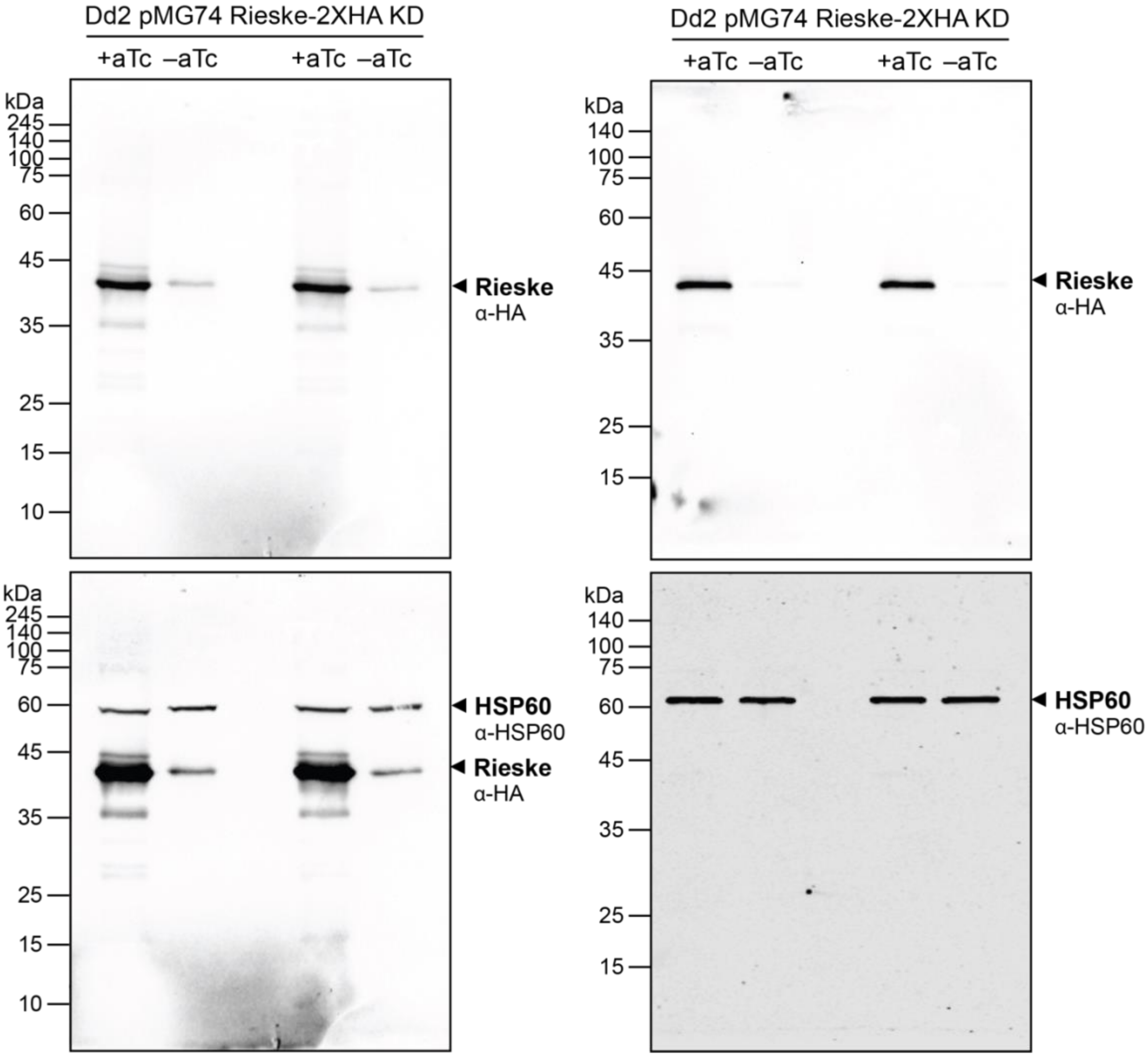


**Figure S6. Rieske is depleted upon aTc washout.** Uncropped SDS-PAGE immunoblots probed for endogenous Rieske-2XHA ($\alpha$-HA) and reprobed for HSP60 ($\alpha$-HSP60), confirming knockdown upon anhydrotetracycline (aTc) washout.

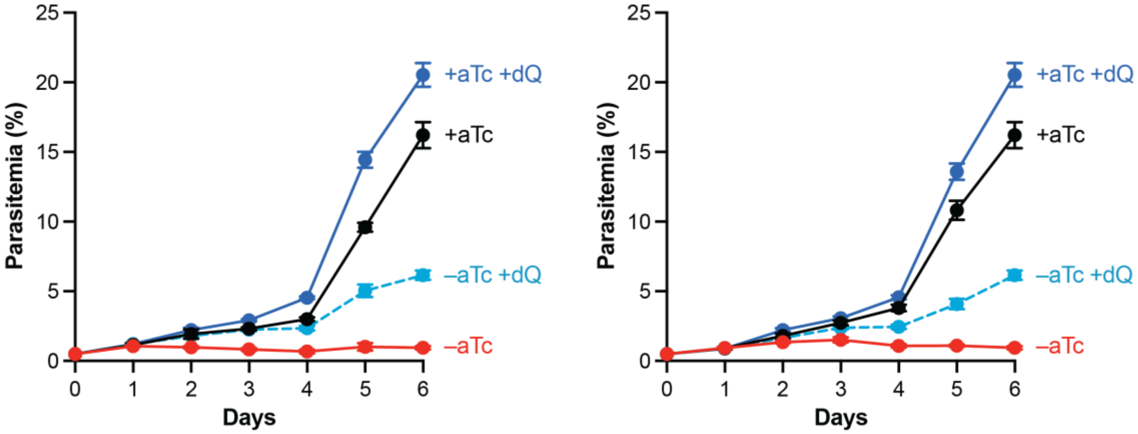


**Figure S7. Rieske is required for blood-stage parasite viability.** Additional synchronous growth assays of Rieske knockdown parasites cultured ±aTc and ±15 μM decylubiquinone (dQ). Parasitemia is the percentage of total red blood cells infected by a parasite. Data points are the mean ± SD of biological triplicate samples.

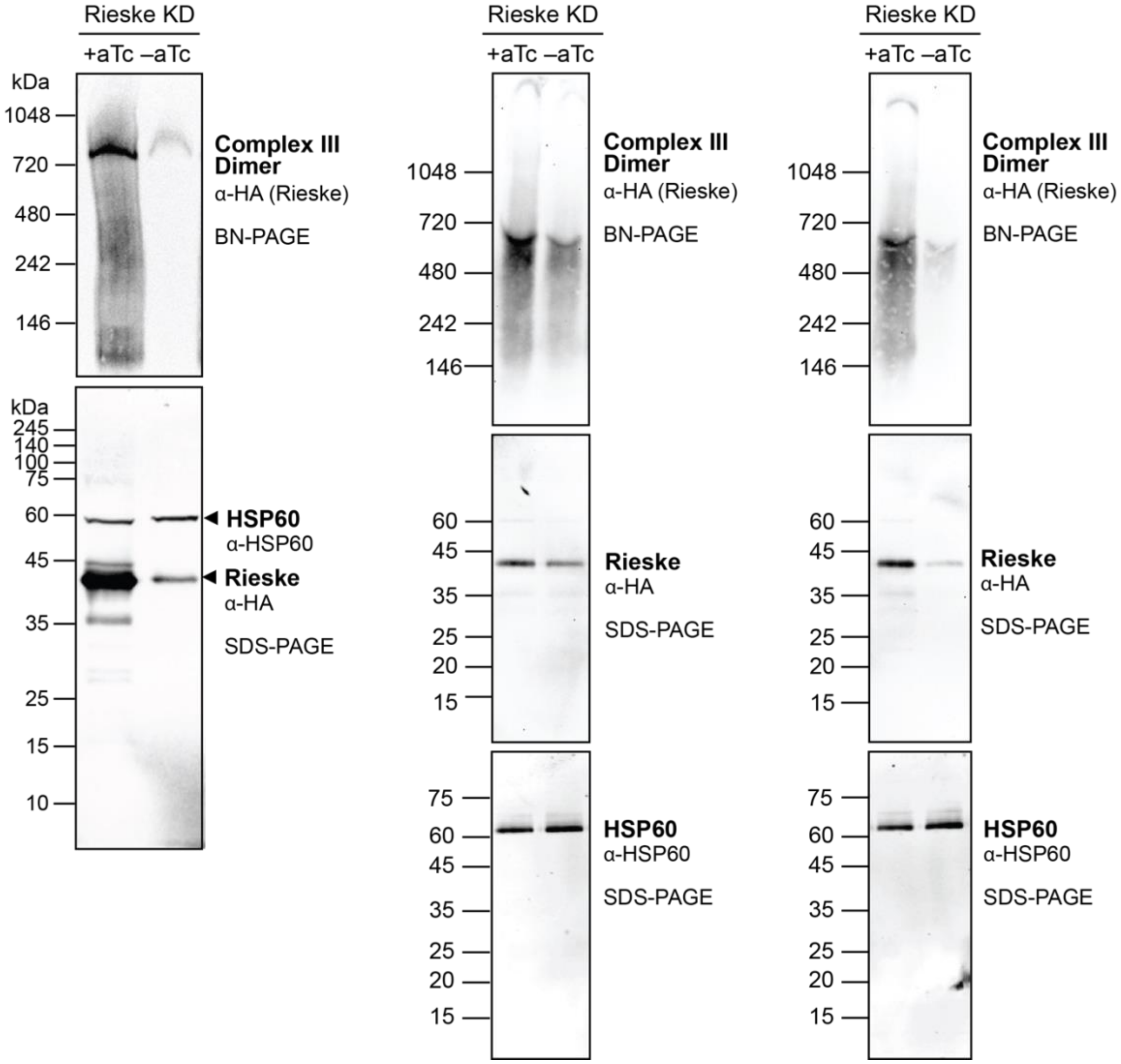


**Figure S8. Complex III abundance, as detected by Rieske, is decreased upon aTc washout.** Uncropped Blue-Native PAGE/western blot analysis of Rieske-2XHA (α-HA) and SDS-PAGE/western blot analysis of Rieske-2XHA (α-HA) and HSP60 (α-HSP60) in Rieske knockdown (KD) parasites. Complex III is detected at ~720 kDa. For each lane, 20 µg of total protein from mitochondrial lysates was loaded. The far left SDS-PAGE blot is the same blot shown in the lower left of Figure S6. This membrane was probed with α-HA and then reprobed with α-HSP60, and the same samples were used for the BN-PAGE shown above.

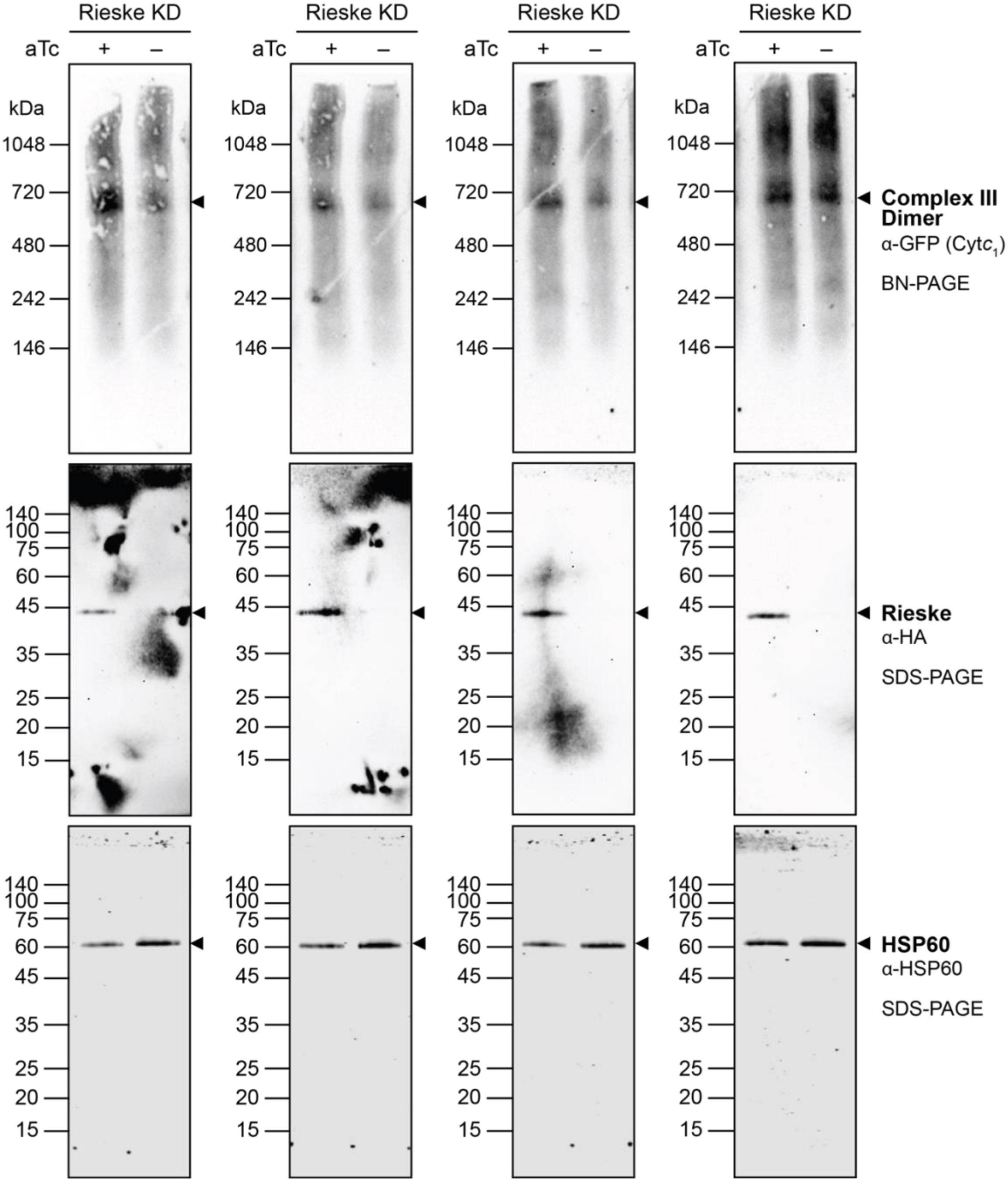



**Figure S9. Complex III abundance, as detected by Cytochrome *c*1, is decreased upon aTc washout.** Uncropped Blue-Native PAGE/western blot analysis of Rieske knockdown parasites episomally expressing cyt $c_1$-GFP and SDS-PAGE/western blot analysis of HSP60 expression levels in Rieske KD parasites. 20 µg of total protein from mitochondrial lysates were loaded for each lane. Blots were probed with α-GFP, α-HA, and α-HSP60 antibodies. Anhydrotetracycline (aTc).

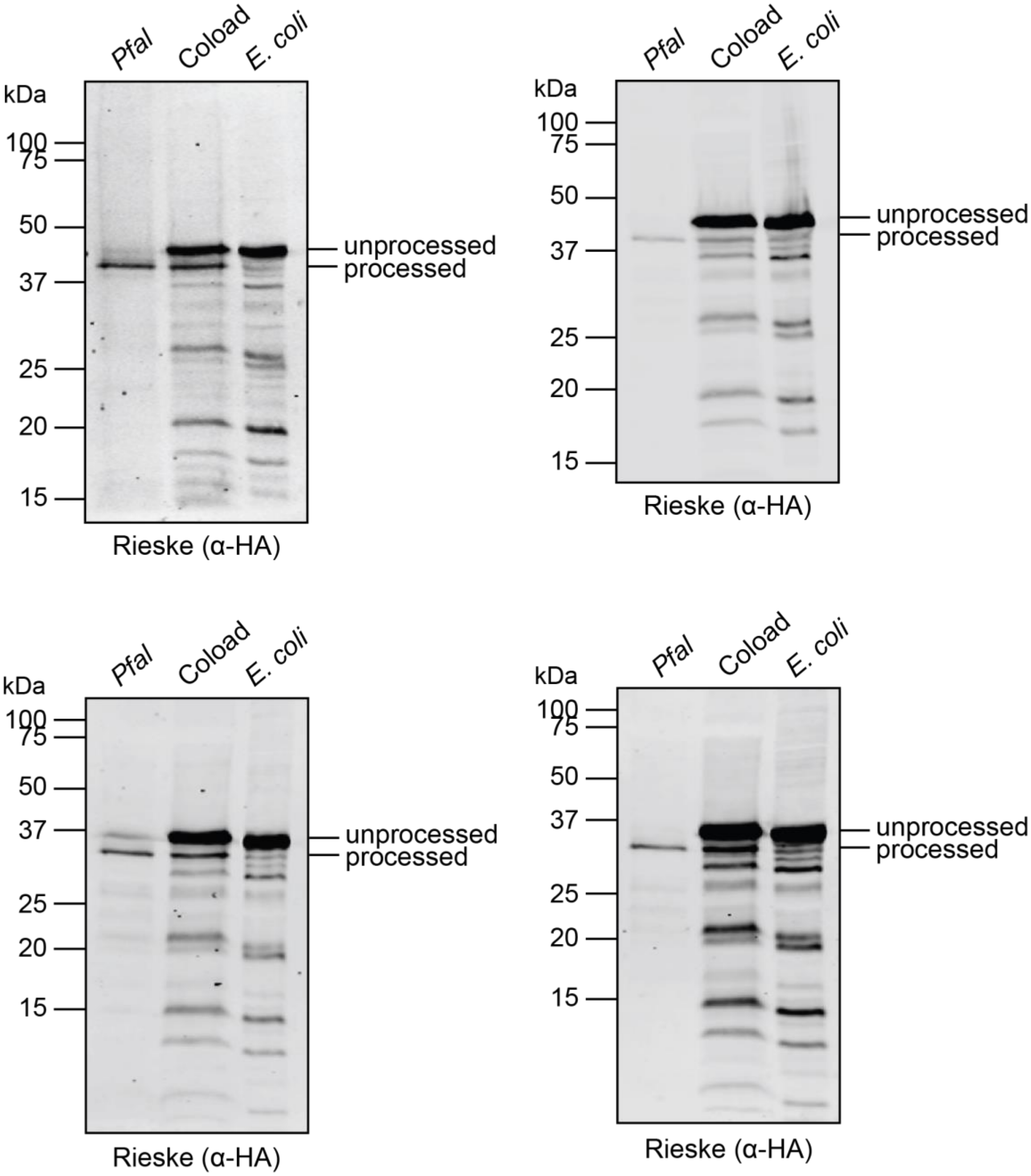


**Figure S10. Rieske is minimally processed.** Uncropped immunoblot analysis of episomal Rieske-2XHA parasites (*Pfal*; lane 1; ~42 kDa), recombinantly expressed full-length Rieske-2XHA as a control where processing is not expected (*E. coli*; lane 3; ~43.5 kDa), and a co-load of both samples (lane 2) to highlight the different migration profiles of Rieske from these distinct cellular sources. Blots were probed with an α-HA antibody.

**A**

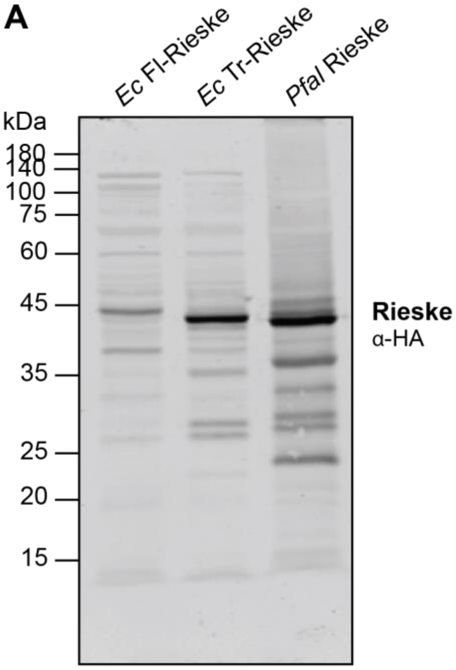



**B**

| Cell | Construct | Migration distance (pixels/mm) | $\log_{10}$(MW) | Calculated MW (kDa) | Estimated cleavage (amino acids)* |
| --- | --- | --- | --- | --- | --- |
| *E. coli* | Fl-Rieske-2XHA | 228.33 | 1.641 | 43.77 | 0 (Reference) |
| *E. coli* | Tr-Rieske-2XHA (Δ1-13) | 236.67 | 1.628 | 42.45 | 12.0 |
| *P. falciparum* | Rieske-2XHA | 239.83 | 1.623 | 41.95 | 16.5 |

*Calculated using an average amino acid molecular weight of 0.110 kDa: (Reference MW - Sample MW) / 0.110 kDa.

**Figure S11. Molecular weight calculations and estimated cleavage for Rieske variants.** (A) Immunoblot analysis of recombinantly expressed full-length (Fl) Rieske-2XHA (*E. coli* (*Ec*); lane 1), recombinantly expressed truncated (Tr; Δ1-13) Rieske-2XHA (*Ec*; lane 2), and episomal Rieske-2XHA in parasites (*Pfal*; lane 3). For all samples Rieske was probed using an α-HA antibody. (B) Band migration distances were measured in ImageJ to estimate apparent molecular weights (MW) relative to controls. Migration distance represents gel migration in pixels/mm. $\log_{10}(\text{MW})$ was determined using the linear standard curve ($\log_{10}(\text{MW}) = -0.0016\ (\text{distance}) + 2.0065$; $R^2 = 0.986$). Calculated MW values are in kDa and were determined using the standard curve and observed migration distances. Calculated cleavage estimates the number of cleaved residues relative to Fl-Rieske, assuming an average amino acid molecular weight of 0.110 kDa.

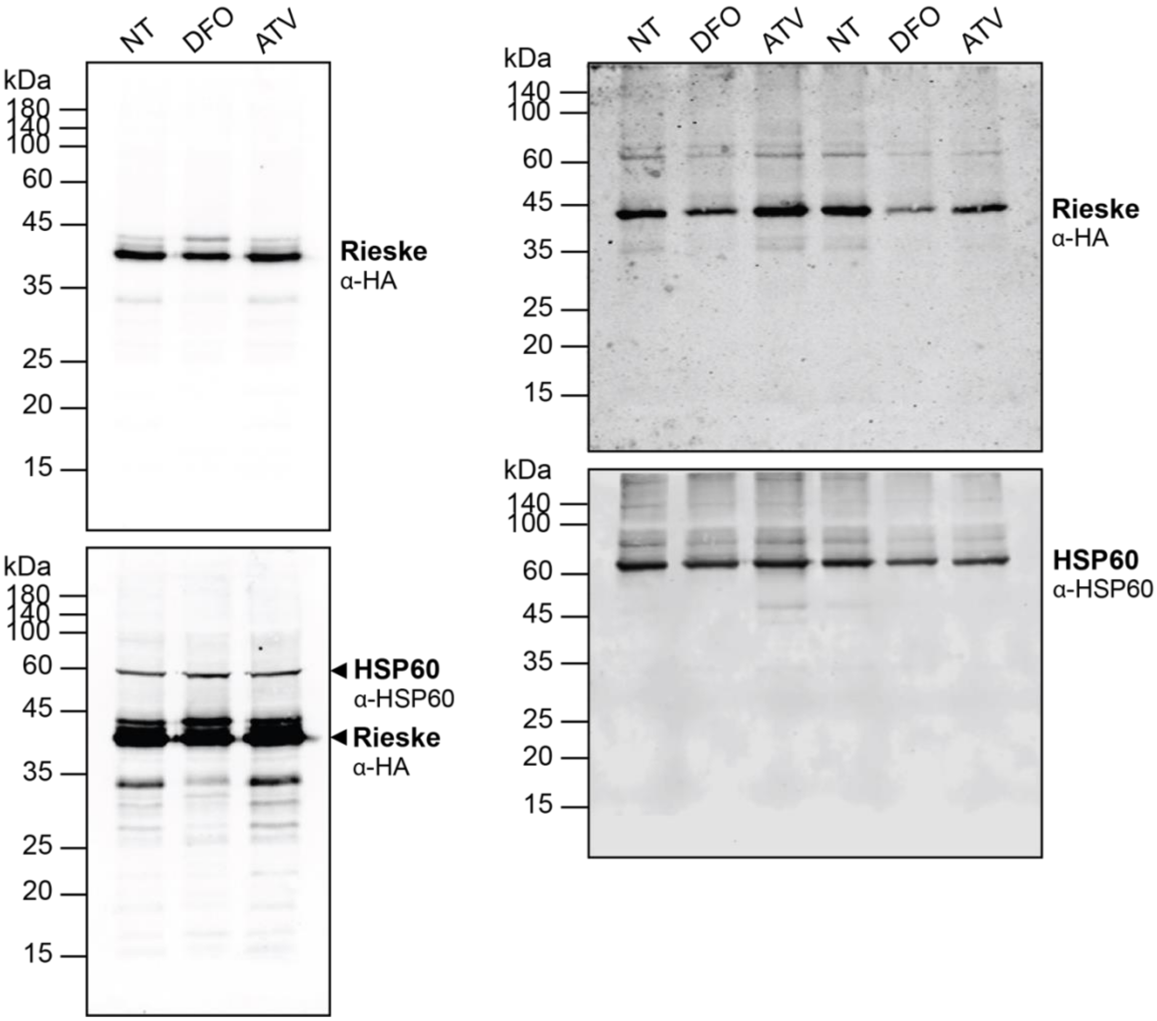


**Figure S12. Deferoxamine treatment leads to ~50% loss of episomal Rieske levels.** Uncropped immunoblot of episomal Rieske-2XHA (~42 kDa; α-HA), using mitochondrial HSP60 (~60 kDa; α-HSP60) as a loading control. NT, no treatment; DFO, deferoxamine ($Fe^{3+}$ iron chelator); ATV, atovaquone (Complex III inhibitor).

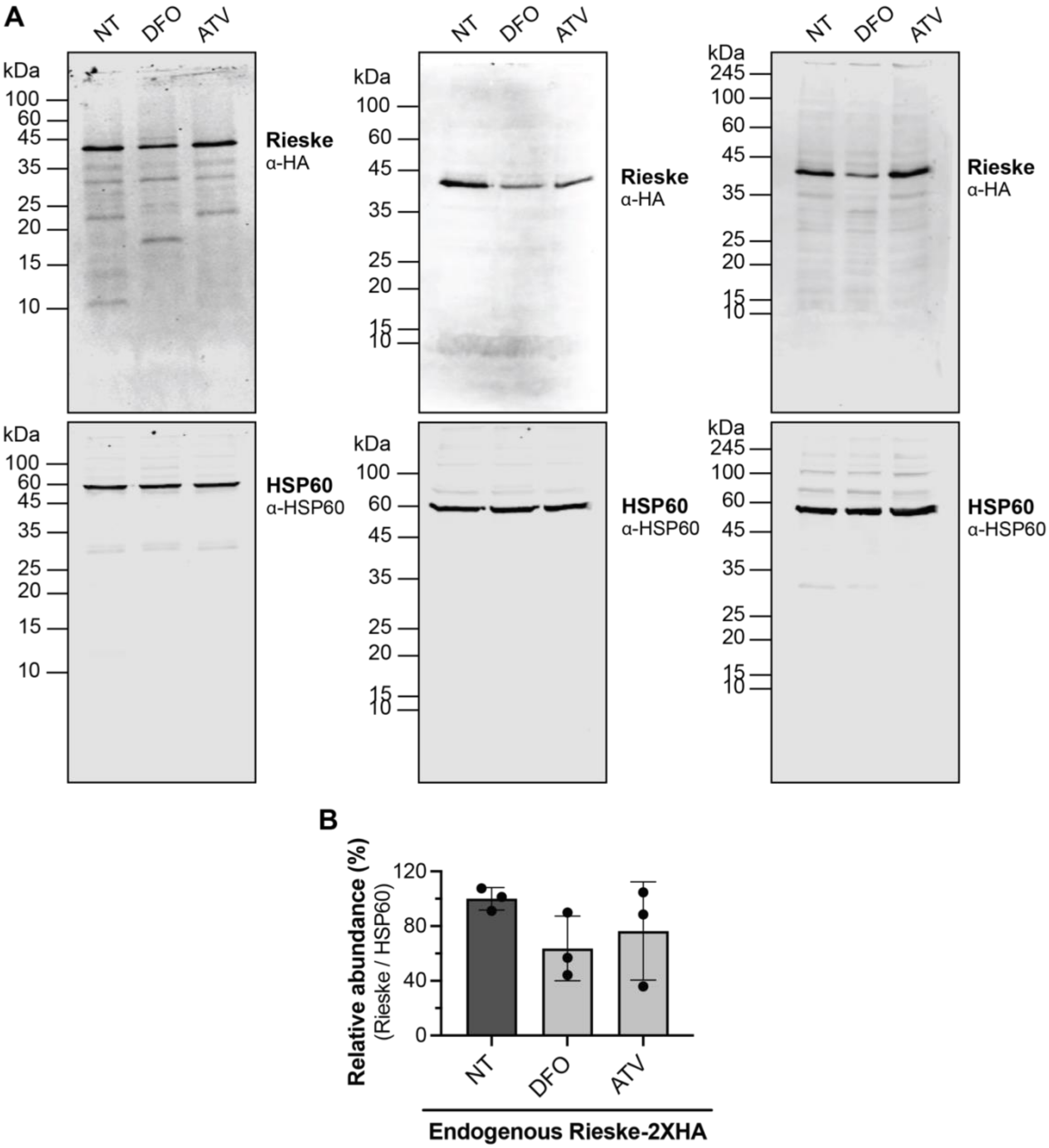


**Figure S13. Deferoxamine treatment leads to a ~50% reduction in endogenous Rieske levels.** (A) Uncropped immunoblot of endogenous Rieske-2XHA (~42 kDa; α-HA), using mitochondrial HSP60 (~60 kDa; α-HSP60) as a loading control. NT, no treatment; DFO, deferoxamine ($Fe^{3+}$ iron chelator); ATV, atovaquone (Complex III inhibitor). (B) Densitometry analysis of Rieske protein levels across immunoblot replicates, normalized to the HSP60 loading control. Statistical significance was determined by Brown-Forsythe and Welch ANOVA with Dunnett’s T3 multiple comparisons test versus NT ($n = 3$). DFO showed a downward trend in Rieske abundance relative to NT, but the difference was not statistically significant ($p = 0.205$). ATV also did not significantly change Rieske abundance compared to NT ($p = 0.567$). Data are mean ± SD.

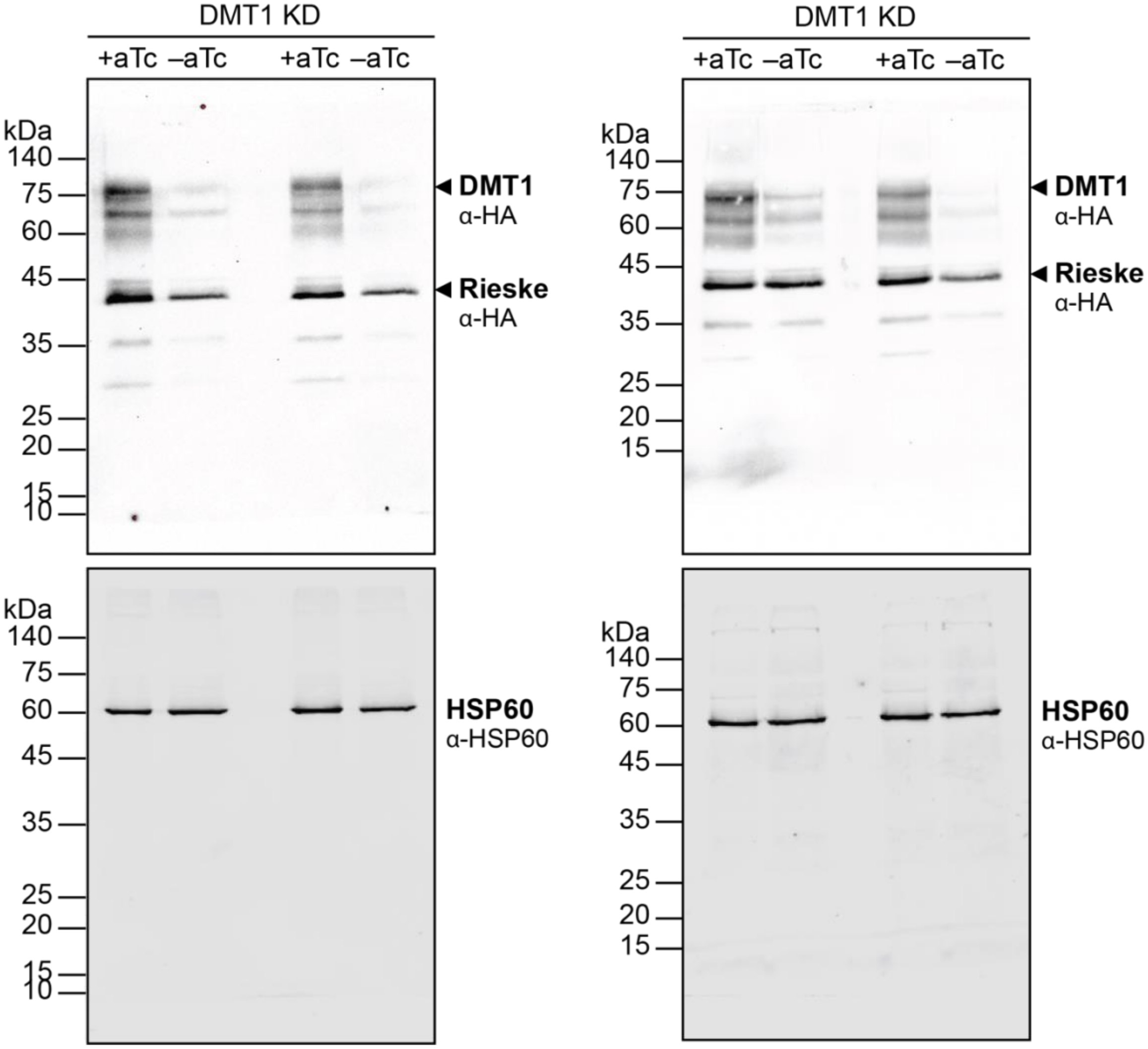


**Figure S14. DMT1 knockdown leads to a ~50% reduction in Rieske levels.** Uncropped immunoblot of episomal Rieske-2XHA (~42 kDa; a-HA) in control (+aTc) or DMT1-3XHA knockdown (KD; -aTc) parasites, probed using α-HA for DMT1 (unprocessed ~85 kDa; processed ~55 kDa) and Rieske, and α-HSP60 (~60 kDa) as a loading control. DMT1, divalent metal transporter 1 (Pf3D7_0523800). DMT1 protein expression was regulated by aTc washout.

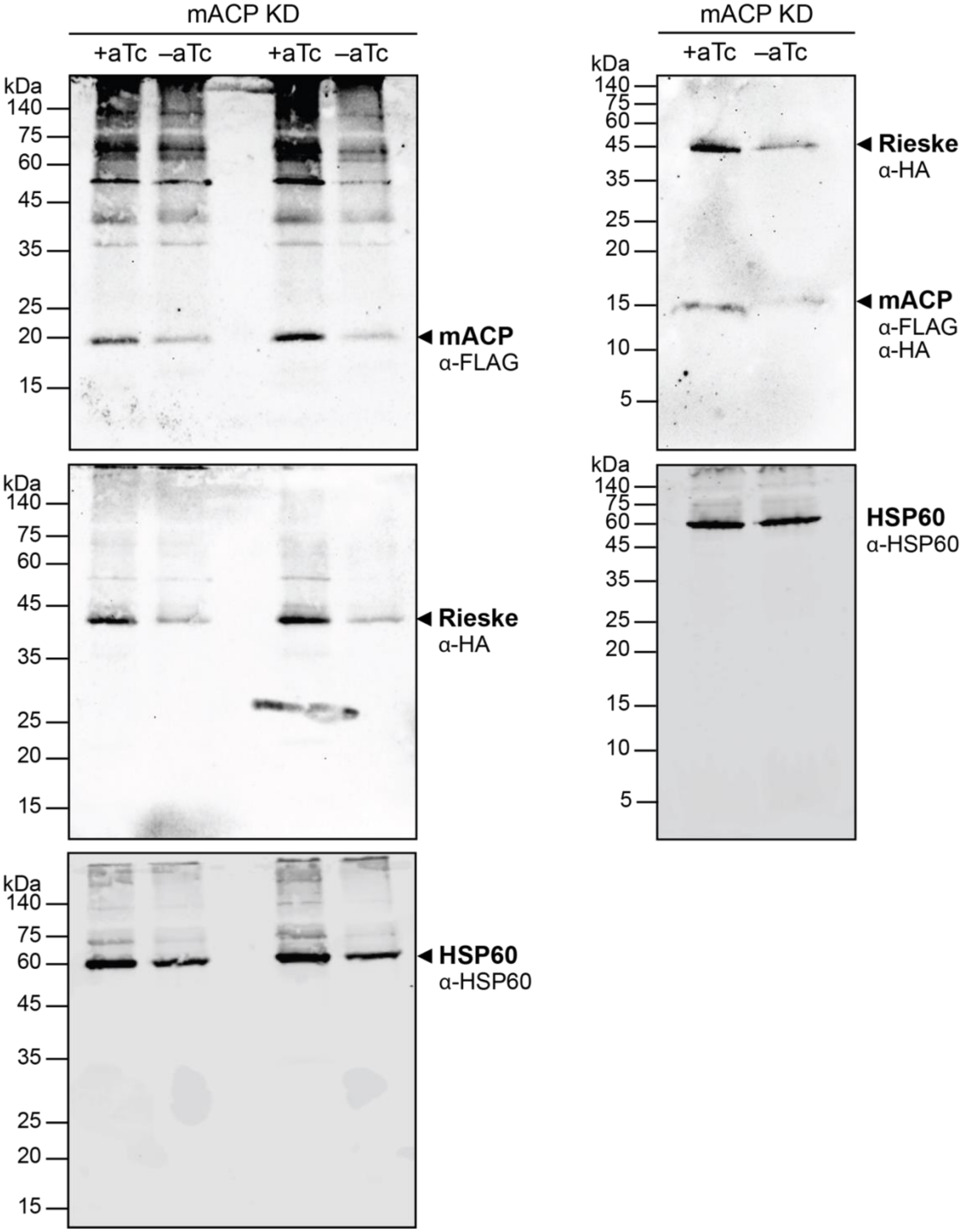



**Figure S15. mACP knockdown leads to substantial loss of Rieske protein levels.** Uncropped immunoblots of episomal Rieske-2XHA (~42 kDa; a-HA) in control (+aTc) or mACP-1XFLAG-HA KD (-aTc) parasites, probed using α-FLAG/α-HA for mACP (~18 kDa) and α-HSP60 (~60 kDa) as a loading control. mACP protein expression was regulated by aTc washout.

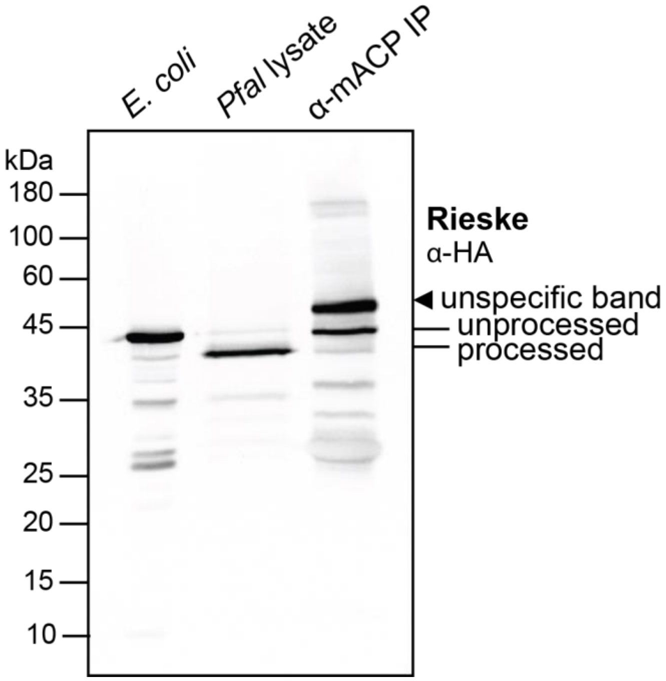


**Figure S16. mACP selectively interacts with unprocessed Rieske in parasites.** Uncropped immunoblot of recombinantly expressed full-length Rieske-2XHA as a negative control for processing (*E. coli*; lane 1; ~43.5 kDa), full lysates from episomal Rieske-2XHA parasites (*P. falciparum*; lane 2; ~42 kDa), and α-FLAG immunoprecipitation of the mACP-1XFLAG-HA/Rieske-2XHA co-expressing parasite line (lane 3). Rieske was probed using an α-HA antibody. Additional replicates are shown in Figure S17.

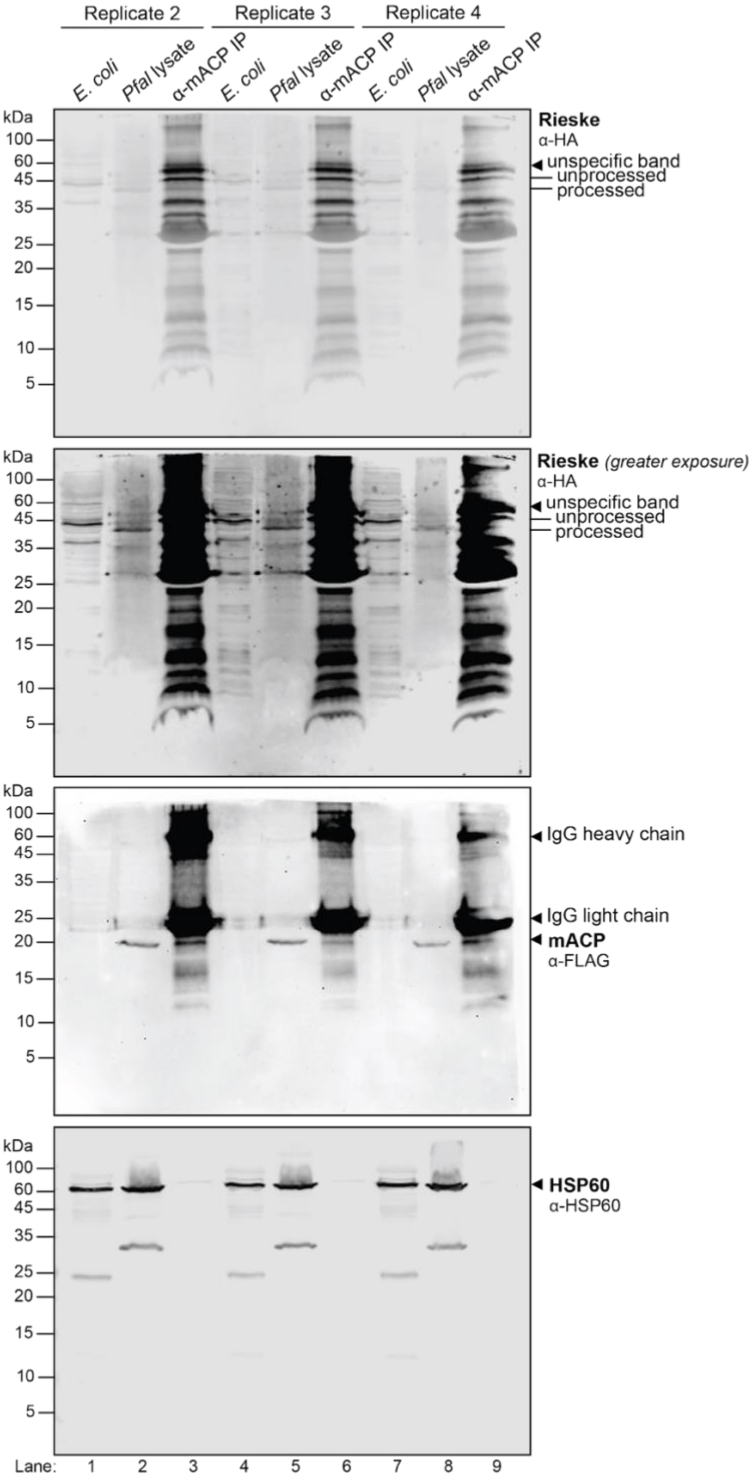


**Figure S17. mACP selectively interacts with unprocessed Rieske in parasites.** Additional immunoblot replicates of recombinantly expressed full-length Rieske-2XHA as a negative control for processing (*E. coli*; lanes 1, 4, and 7; ~43.5 kDa), full lysates from episomal Rieske-2XHA parasites (*P. falciparum*; lanes 2, 5, and 8; ~42 kDa), and α-FLAG immunoprecipitation of the mACP-1XFLAG-HA/Rieske-2XHA co-expressing parasite line (lanes 3, 6, and 9). Rieske was probed using an α-HA antibody, mACP with an α-FLAG antibody, and HSP60 (loading control) with an α-HSP60 antibody.

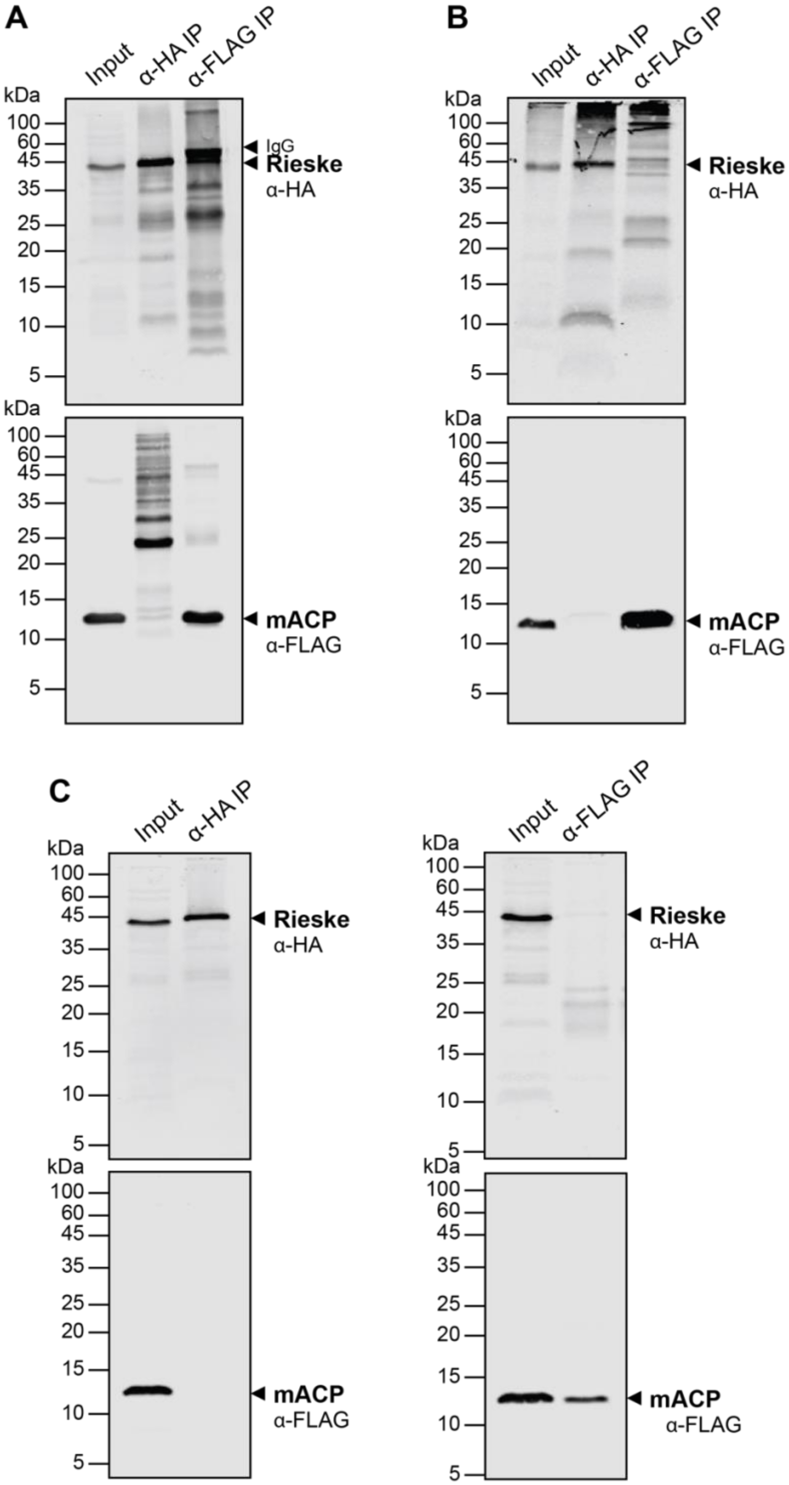


**Figure S18. Rieske and mACP show no evidence for direct interaction when expressed heterologously in *E. coli*.** Uncropped western blot of recombinantly expressed full-length Rieske-2XHA (~43.5 kDa; α-HA) and mACP-2XFLAG (~13 kDa; α-FLAG). (A-B) Lane 1 represents the input lysate, lanes 2 and 3 represent the eluate following an α-HA and α-FLAG immunoprecipitation (IP) respectively. (C) Lane 1 represents the input lysate and lane 2 represents the eluate following either α-HA or α-FLAG IP, confirming Rieske and mACP do not interact directly.

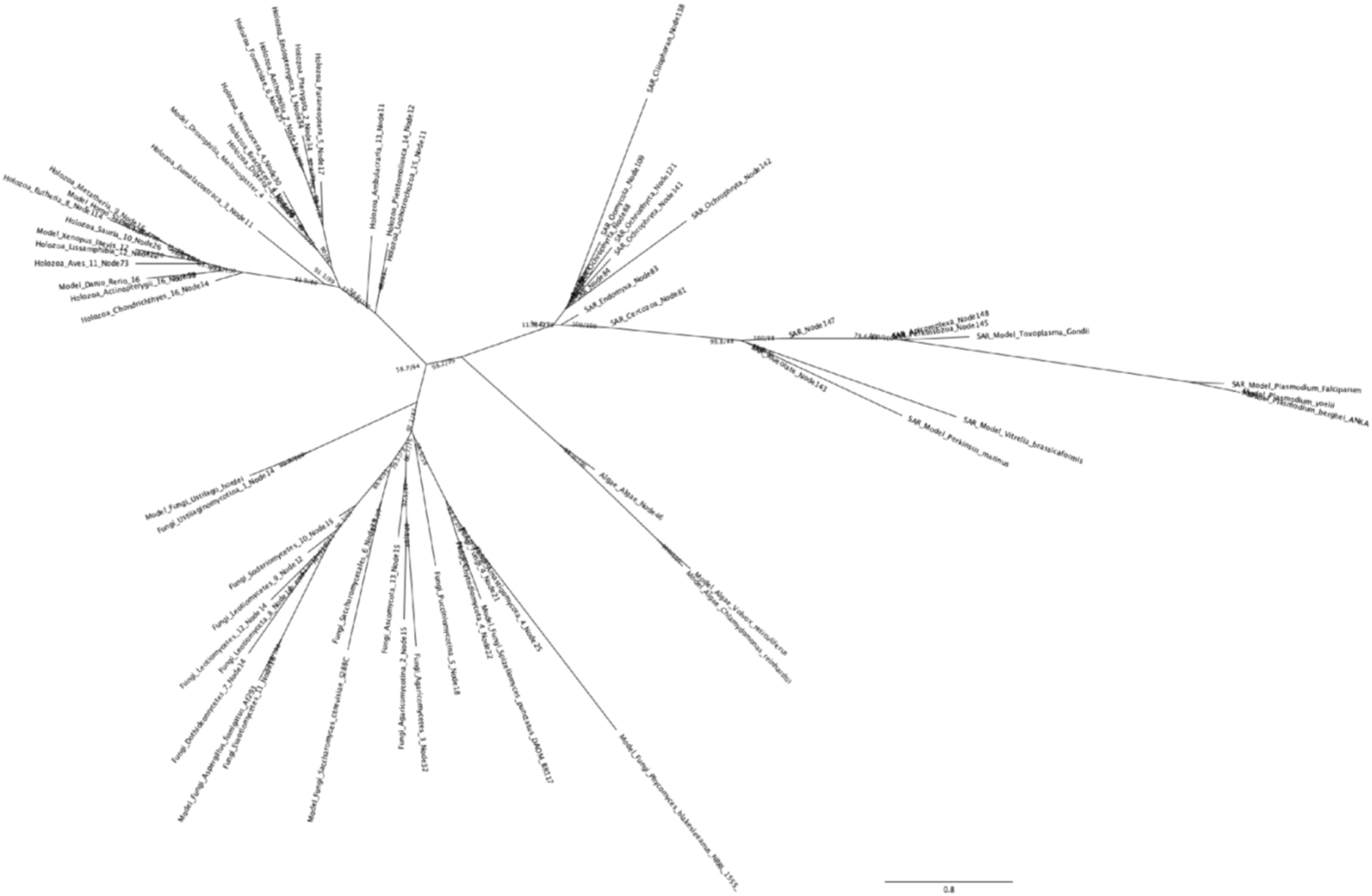


**Figure S19. Raw molecular phylogeny of *P. falciparum* LYRM7.** Orthologs were identified by BLAST analysis from 768 species (Dataset S6) were aligned to construct a Maximum Likelihood phylogenetic tree using IQ-TREE and FigTree software (19, 22). Bootstrap values are indicated at branch points. The scale bar corresponds to the expected number of sequence changes per 100 residues.

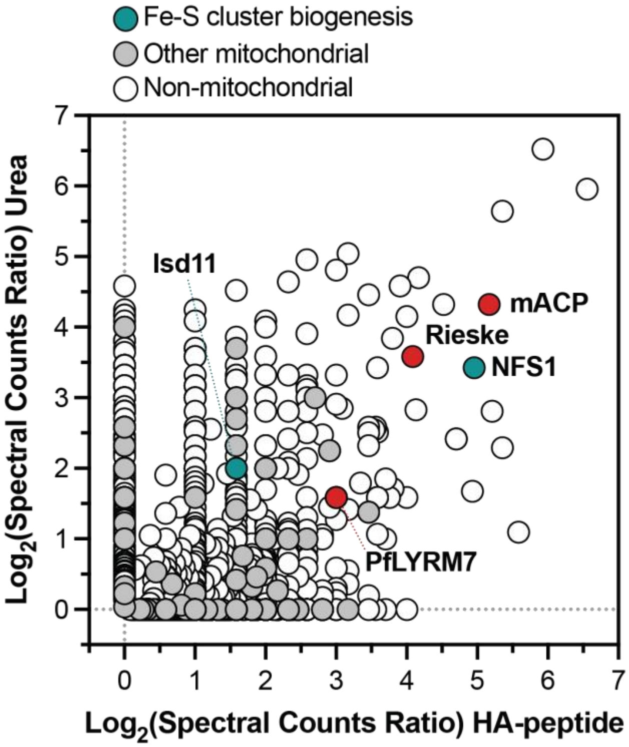


**Figure S20. Immunoprecipitation-mass spectrometry of the mitochondrial acyl carrier protein (mACP).** Proteins detected by $\alpha$-HA immunoprecipitation mass spectrometry (IP-MS) analysis of parasites expressing episomal mACP-2XHA versus aACP-2XHA. Parasites were lysed in Triton X-100 and eluted with HA-peptide or urea. Fe-S cluster biogenesis proteins are highlighted in teal, mitochondrial proteins in gray, and non-mitochondrial proteins in white. Axes display the $log_2$ ratio of spectral counts detected for IP-MS of mACP-2XHA versus aACP-2XHA.

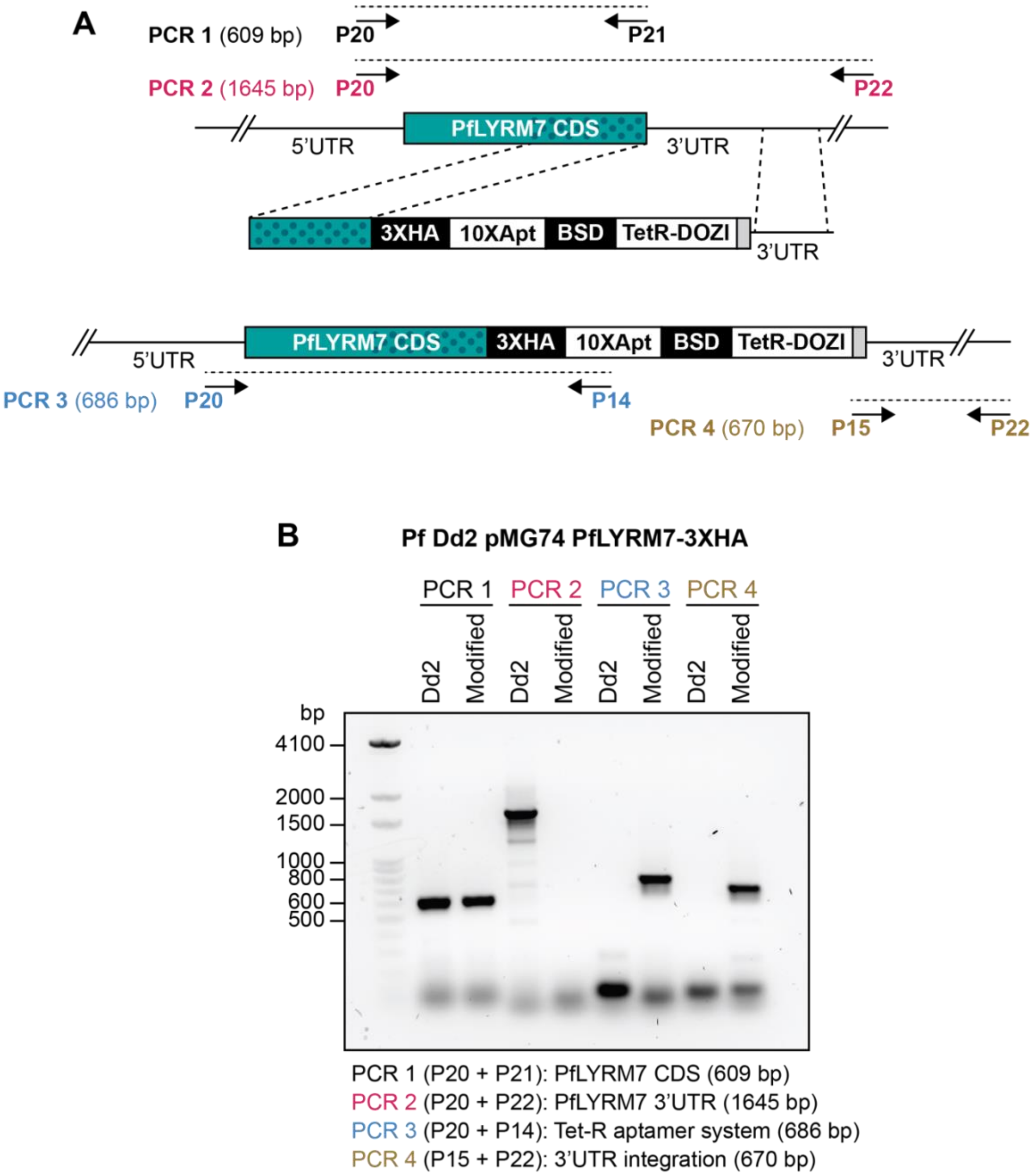



**Figure S21. Genotyping PfLYRM7 integration in Dd2 parasites.** (A) Schematic model for editing the chromosomal *P. falciparum* PfLYRM7 (PF3D7_0405800) gene to encode a C-terminal 3XHA epitope tag and the aptamer/TetR-DOZI system. BSD (blasticidin S-deaminase) is the resistance cassette, and Apt represents the aptamer. PCR primer sites are indicated with a “P”, along with the expected amplicon sizes (in base pairs, bp). The BSD and TetR-DOZI cassettes are depicted schematically and do not reflect their actual orientation on the plasmid. (B) Genotype PCR analysis confirming on-target integration of the 3’ aptamer/TetR-DOZI cassette at the PfLYRM7 locus in Dd2 parasites (“Modified”), with parental Dd2 parasites serving as a negative control for integration.

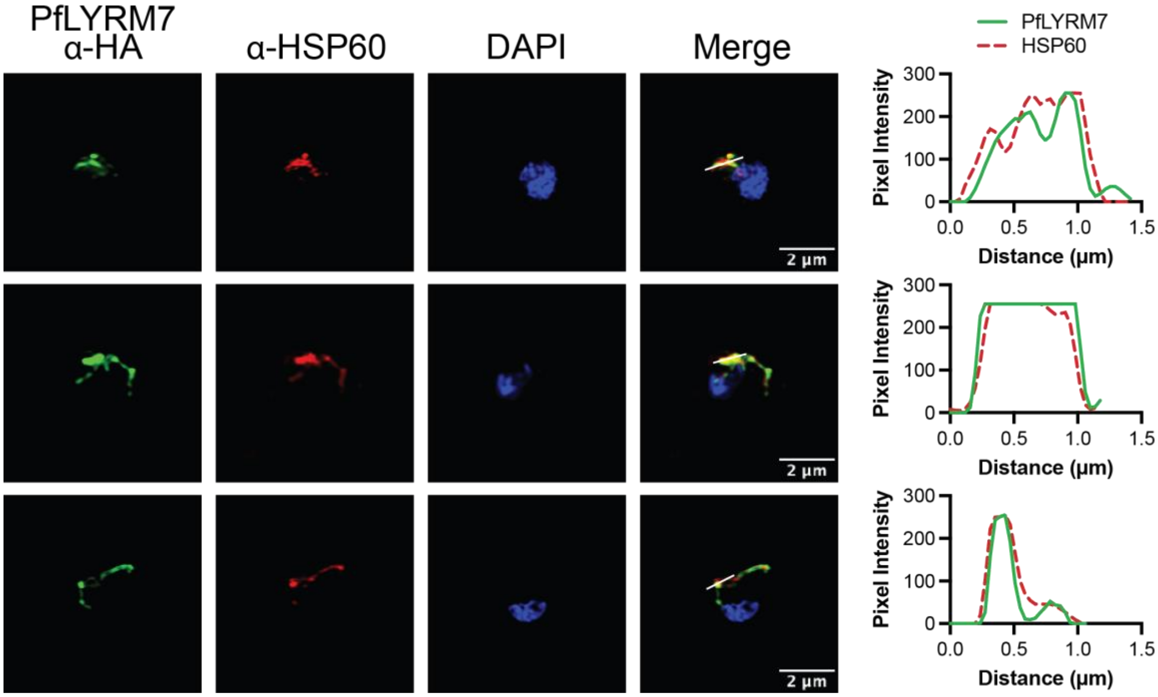


**Figure S22. PfLYRM7 localizes to the parasite mitochondrion.** Immunofluorescence microscopy of endogenously tagged PfLYRM7-3XHA (α-HA), using HSP60 (α-HSP60) as a mitochondrial marker and DAPI as a nuclear marker. The intensity plot to the right of each image series shows the overlap in pixel intensities between HA and HSP60 as a function of distance along the white line in the merged image.

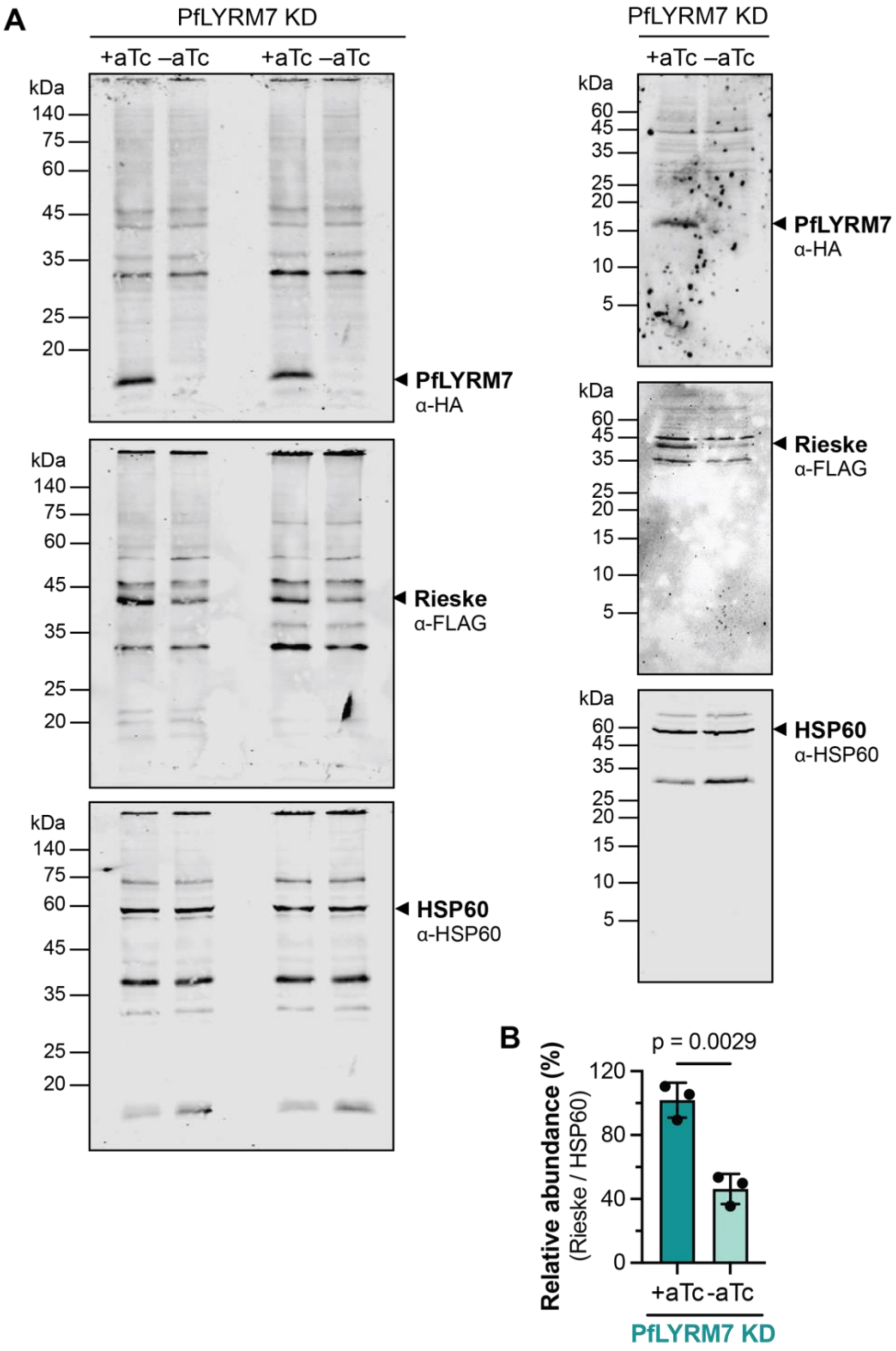



**Figure S23. PfLYRM7 contributes to Rieske stability.** (A) Additional western blots of lysates from PfLYRM7-3XHA (~18 kDa; α-HA) KD parasites cultured ±aTc. Parasites stably express episomal Rieske-2XFLAG (~42 kDa; α-FLAG), with mitochondrial HSP60 (~60 kDa; α-HSP60) serving as a loading control. For Rieske-2XFLAG, the lower band corresponds to specific Rieske detection, whereas the upper band represents non-specific background signal. (B) Band intensities were quantified by densitometry of biological replicates and are reported as the mean ± SD.

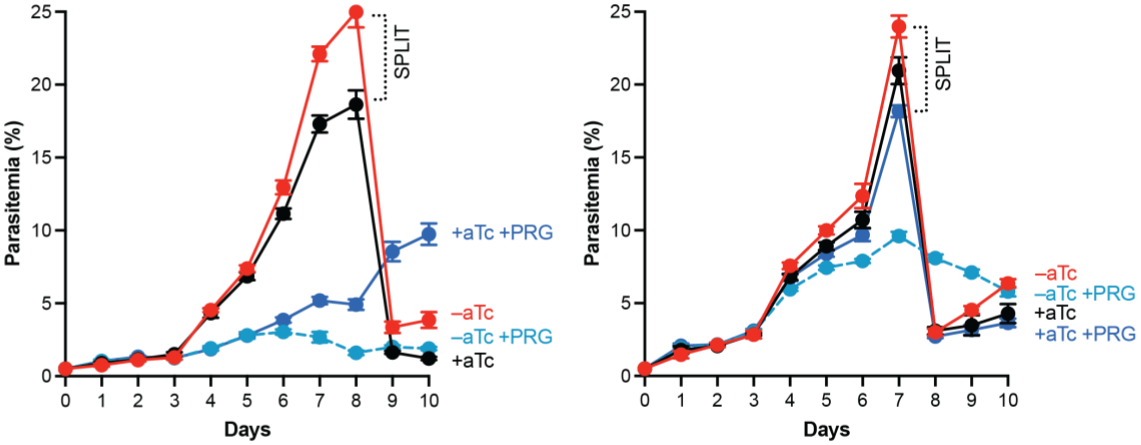


**Figure S24. PfLYRM7 is dispensable for asexual blood-stage growth, but its loss sensitizes parasites to proguanil.** Additional synchronous growth assays of PfLYRM7 knockdown parasites cultured ±aTc and ±1 µM proguanil (PRG). Parasitemia is the percentage of total red blood cells infected by a parasite. Data points are the mean ± SD of biological triplicate samples.

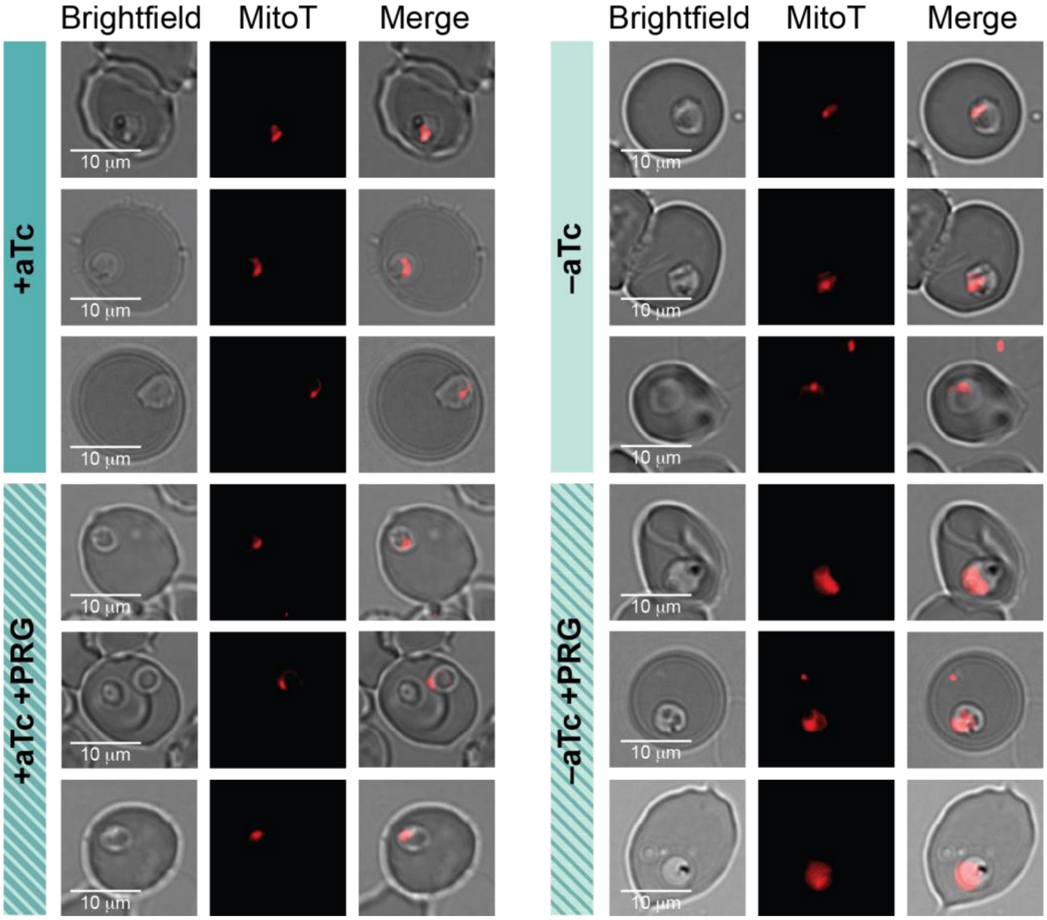


**Figure S25. PfLYRM7 knockdown sensitizes parasites to proguanil, leading to mitochondrial membrane depolarization.** Additional representative fluorescence microscopy of PfLYRM7 knockdown parasites cultured for 5 days in the presence or absence of aTc and 1 μM proguanil, stained with 100 nM of MitoTracker Red (MitoT).

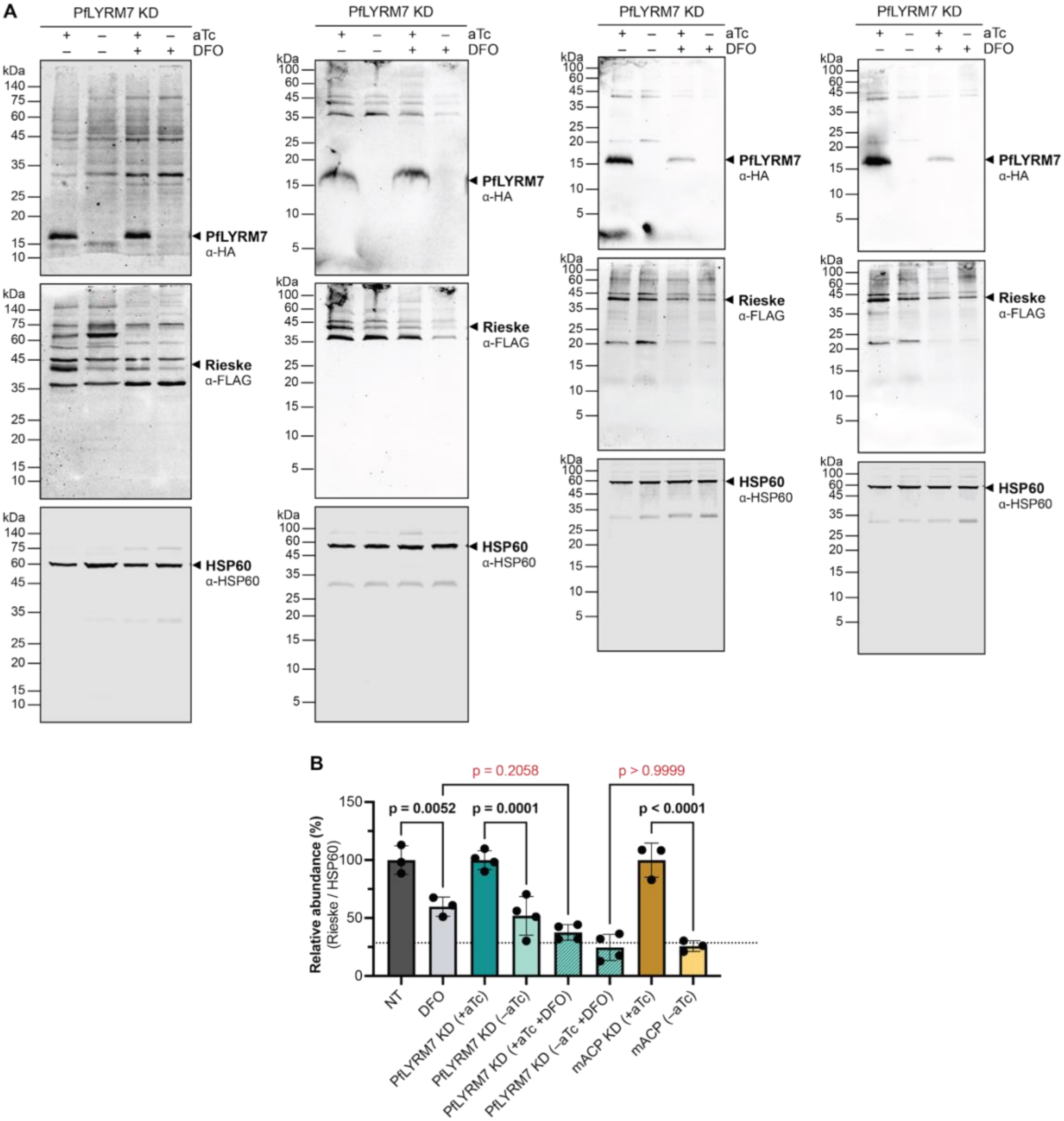


**Figure S26. Knockdown of *PfLYRM7* and treatment with deferoxamine (DFO) decreased Rieske protein levels, similar to the reduction observed upon mACP knockdown.** (A) Uncropped western blots of lysates from PfLYRM7-3XHA (~18 kDa; α-HA) KD parasites cultured ±aTc and ±DFO ($Fe^{3+}$ iron chelator). Parasites stably express episomal Rieske-2XFLAG (~42 kDa; α-FLAG), with mitochondrial HSP60 (~60 kDa; α-HSP60) serving as a loading control. For Rieske-2XFLAG, the lower band corresponds to specific Rieske detection, whereas the upper band represents non-specific background signal. (B) Band intensities were quantified by densitometry of biological replicates and are reported as the mean ± SD. Rieske levels are compared with those observed upon DFO treatment or mACP knockdown, data previously presented in Figure 4. Statistical significance was determined by ordinary one-way ANOVA with Tukey’s multiple comparisons test (mean ± SD).

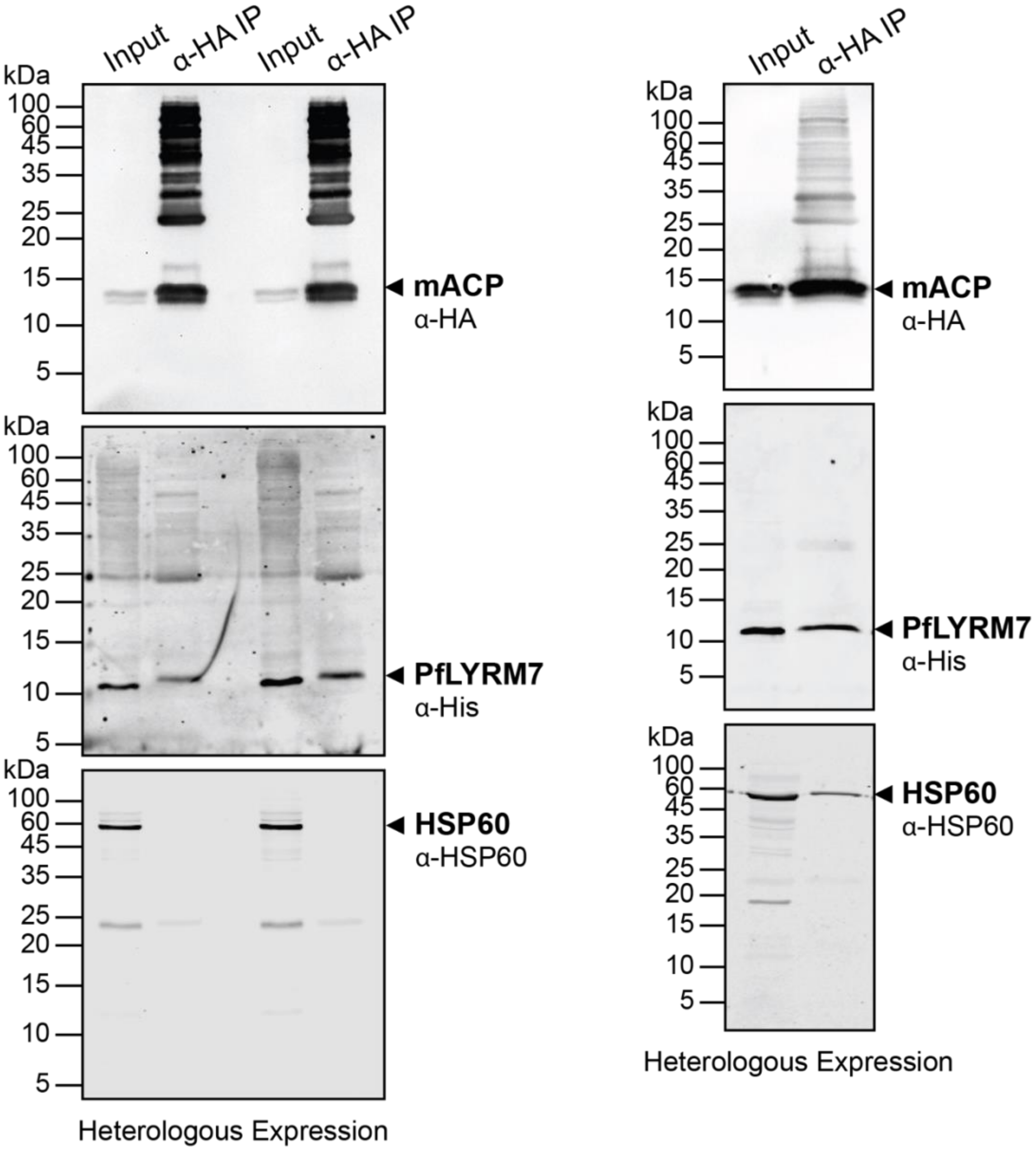


**Figure S27. PfLYRM7 directly binds to mACP.** Uncropped western blots of recombinantly expressed mACP-2XHA (~13 kDa; α-HA), PfLYRM7 (~12 kDa; α-His), and HSP60 (60 kDa; α-HSP60) as a control for specificity. The first sample represents the input lysate, and the second represents the eluate following an α-HA immunoprecipitation (IP), confirming the interaction between mACP and PfLYRM7.

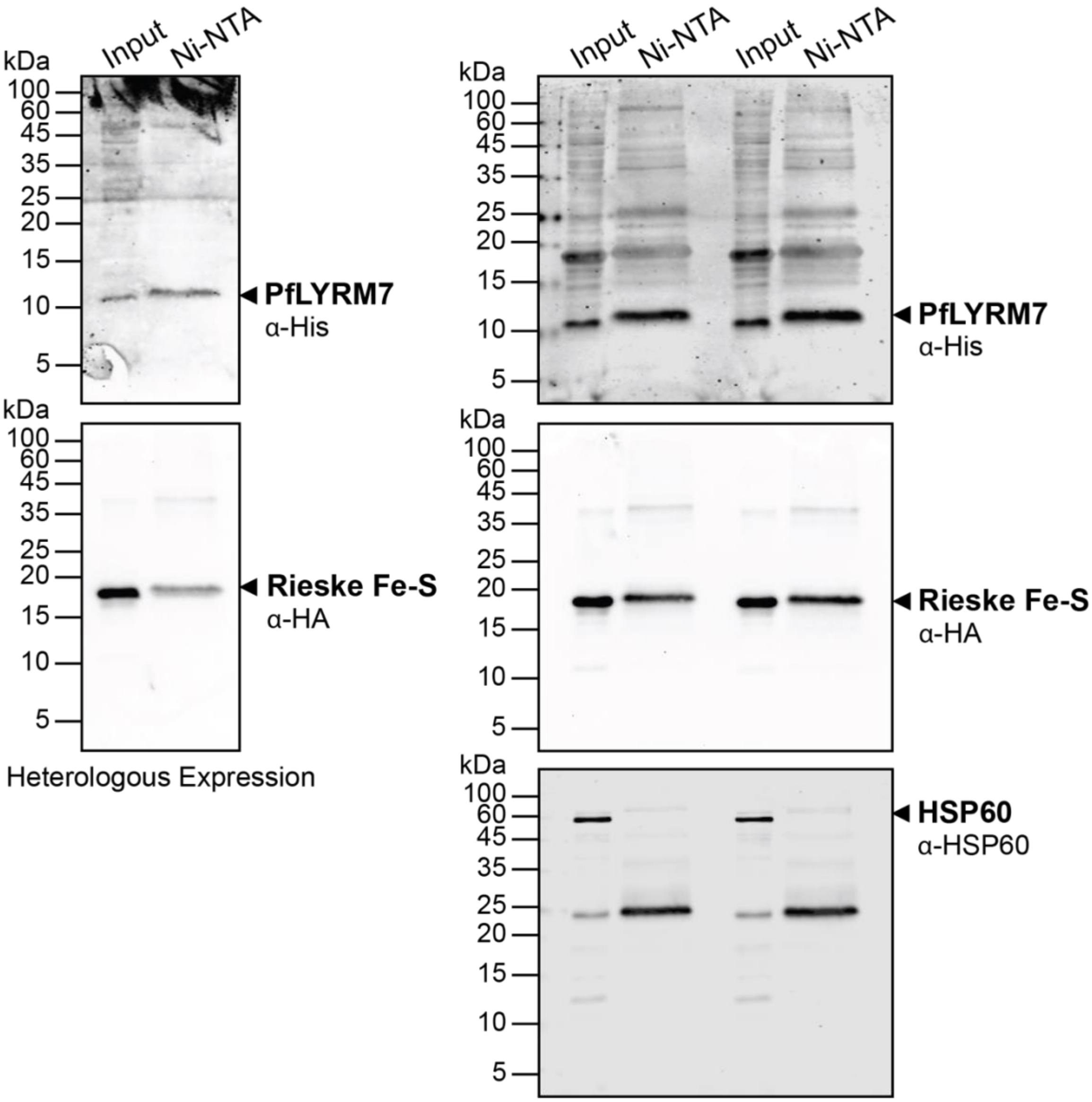


**Figure S28. PfLYRM7 directly binds to the Rieske Fe-S domain.** Uncropped western blots of recombinantly expressed PfLYRM7 (~12 kDa; α-His), Rieske Fe-S domain (~17 kDa; α-HA), and HSP60 (60 kDa; α-HSP60) as a control for specificity. Lanes 1 and 3 represent the input lysate and lanes 2 and 4 represent the eluate following Ni-NTA pull-down, confirming the interaction between PfLYRM7 and the Rieske Fe-S domain.

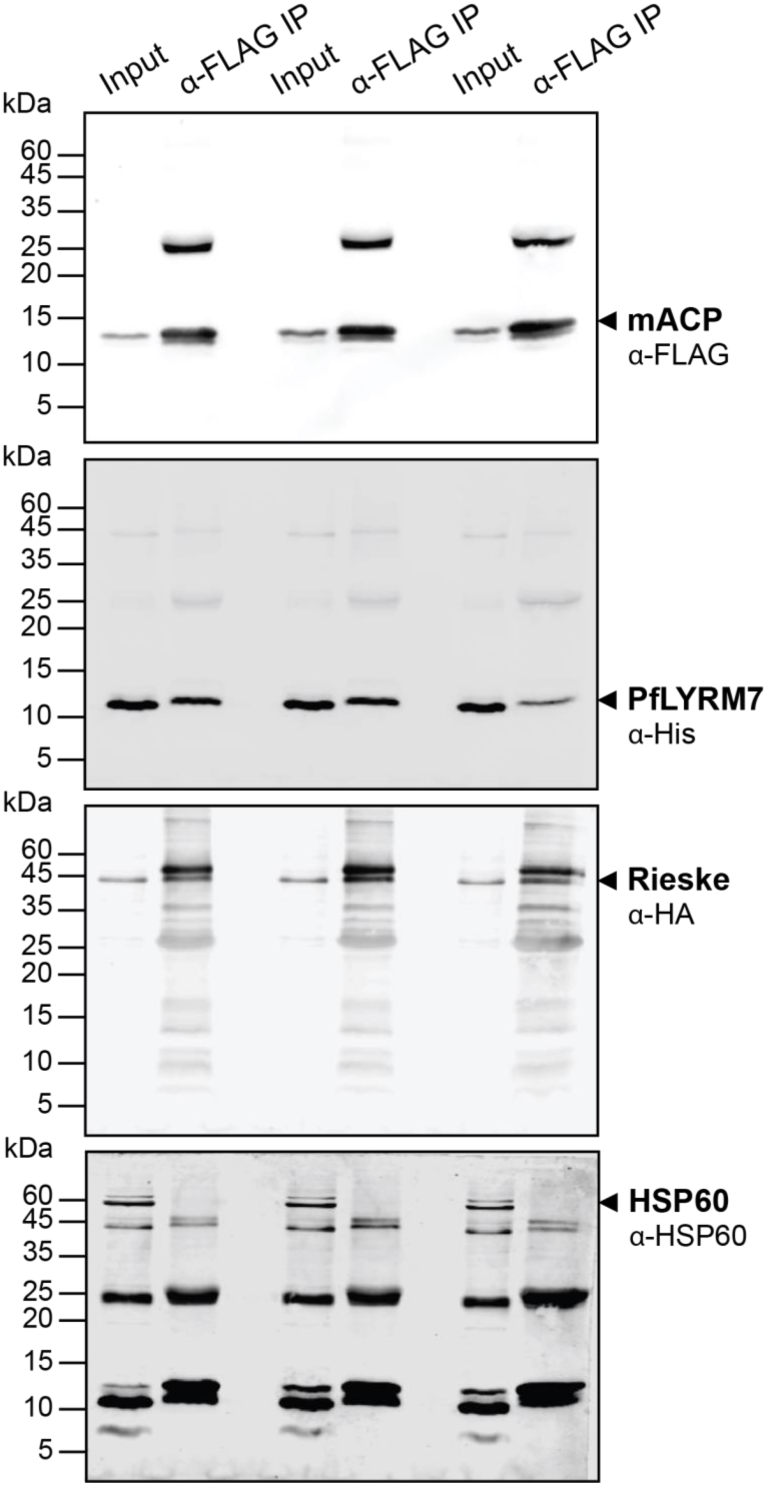


**Figure S29. PfLYRM7 directly binds to the Rieske and mACP.** Uncropped western blots of recombinantly expressed full-length mACP-2XFLAG (~13 kDa; α-FLAG), PfLYRM7-6XHis (~12 kDa; α-His), full-length Rieske-2XHA (~43.5 kDa; α-HA), and HSP60 (60 kDa; α-HSP60) as a control for specificity. Lanes 1, 3, and 5 represent the input lysate and lanes 2, 4, and 6 represent the eluate following an α-FLAG immunoprecipitation (IP), confirming the interaction among Rieske, PfLYRM7, and mACP.

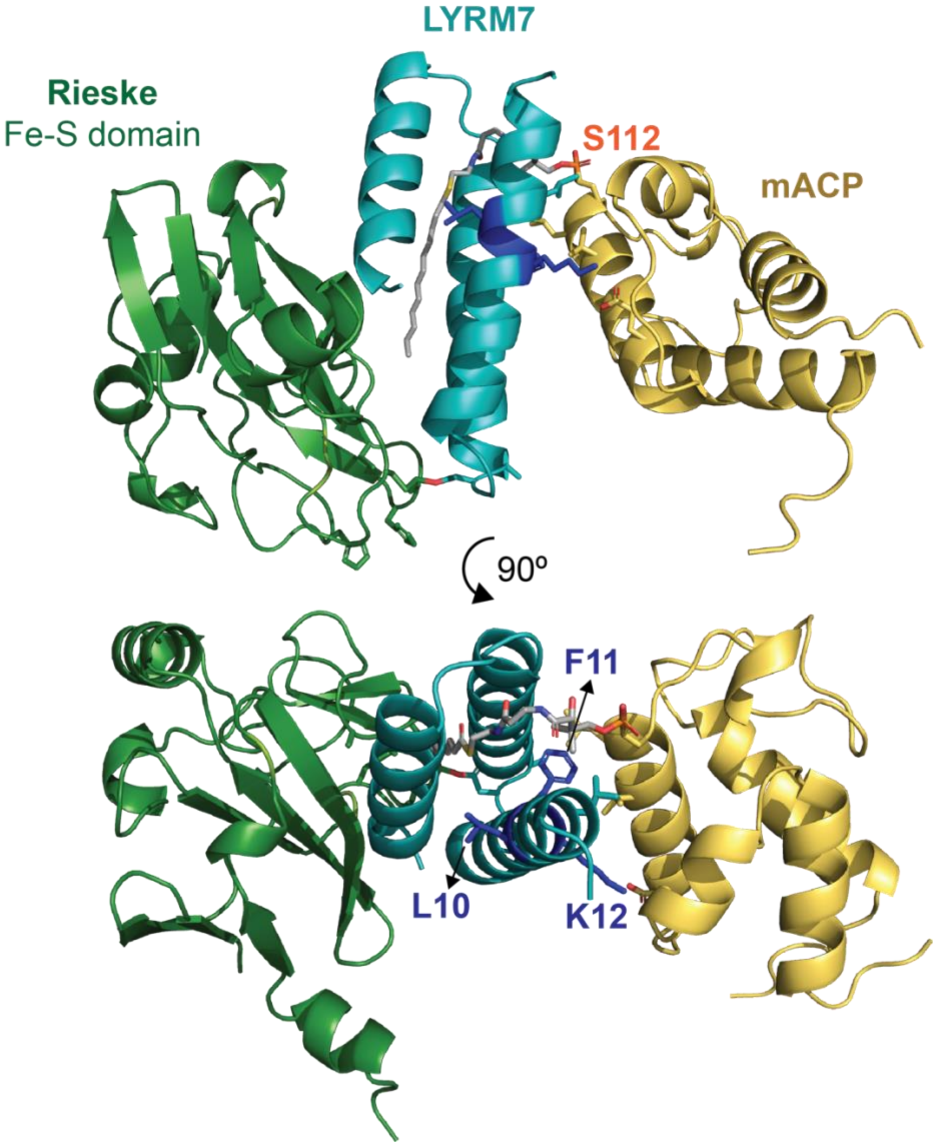


**Figure S30. AlphaFold3 model of the human (*Homo sapiens*) Rieske Fe-S domain (green), LYRM7 (teal), and mACP (yellow).** Key structural features are highlighted, including the conserved LYR motif within LYRM7 (dark blue) and the phosphopantetheine (4′-PP; CCD: PNS) prosthetic group of mACP, which carries a 14-carbon myristic acid (gray; CCD: MYR) and is positioned at the interface. AlphaFold3 modeling was performed using full-length Rieske protein, but the resulting structure is shown focusing on the Fe-S domain to emphasize the relevant interaction interface.

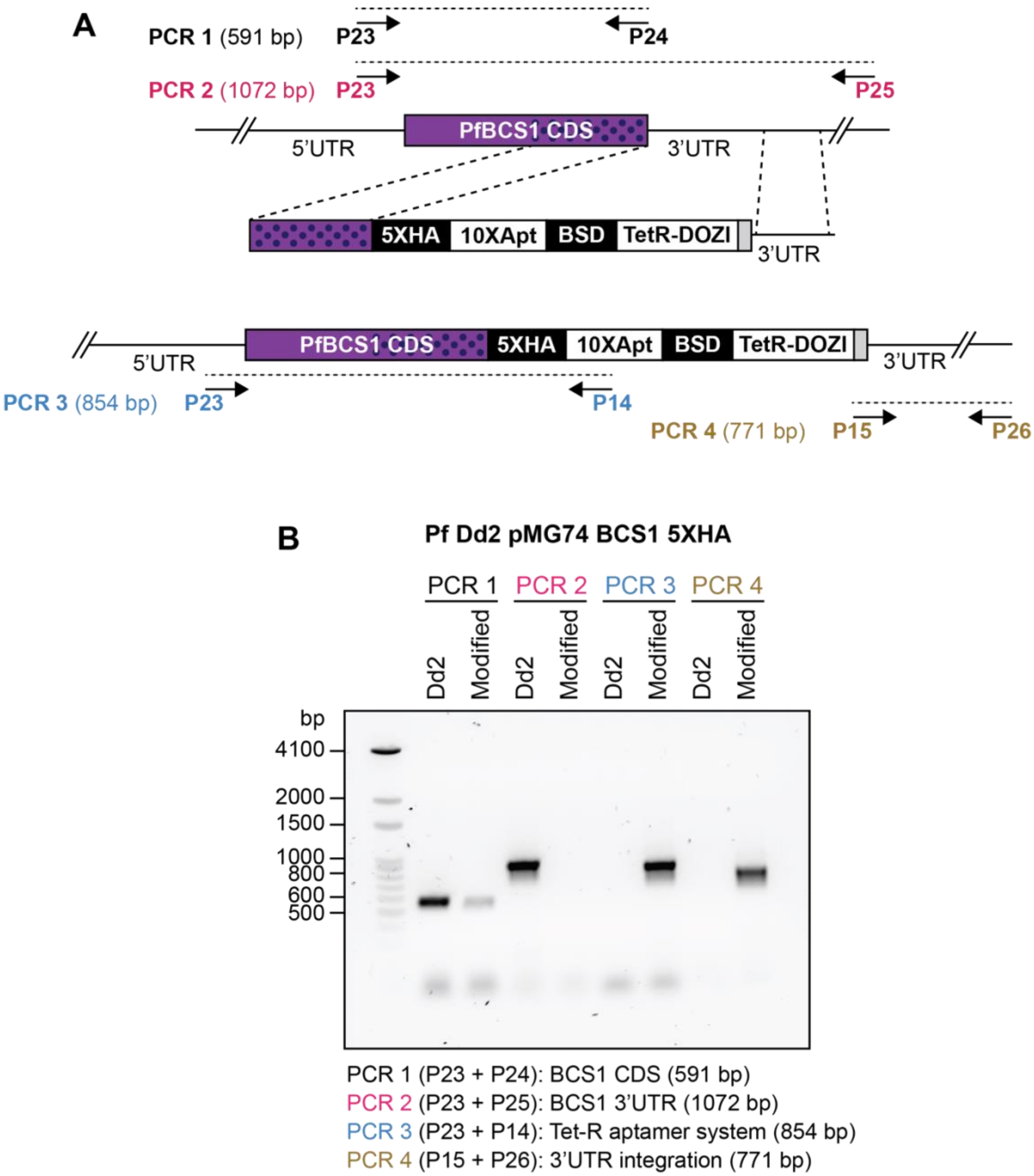



**Figure S31. Genotyping PfBCS1 integration in Dd2 parasites.** (A) Schematic model for editing the chromosomal *P. falciparum* PfBCS1 (PF3D7_0603200) gene to encode a C-terminal 5XHA epitope tag and the aptamer/TetR-DOZI system. BSD (blasticidin S-deaminase) is the resistance cassette, and Apt represents the aptamer. PCR primer sites are indicated with a “P”, along with the expected amplicon sizes (in base pairs, bp). The BSD and TetR-DOZI cassettes are depicted schematically and do not reflect their actual orientation on the plasmid. (B) Genotype PCR analysis confirming on-target integration of the 3’ aptamer/TetR-DOZI cassette at the PfBCS1 locus in Dd2 parasites (“Modified”), with parental Dd2 parasites serving as a negative control for integration.

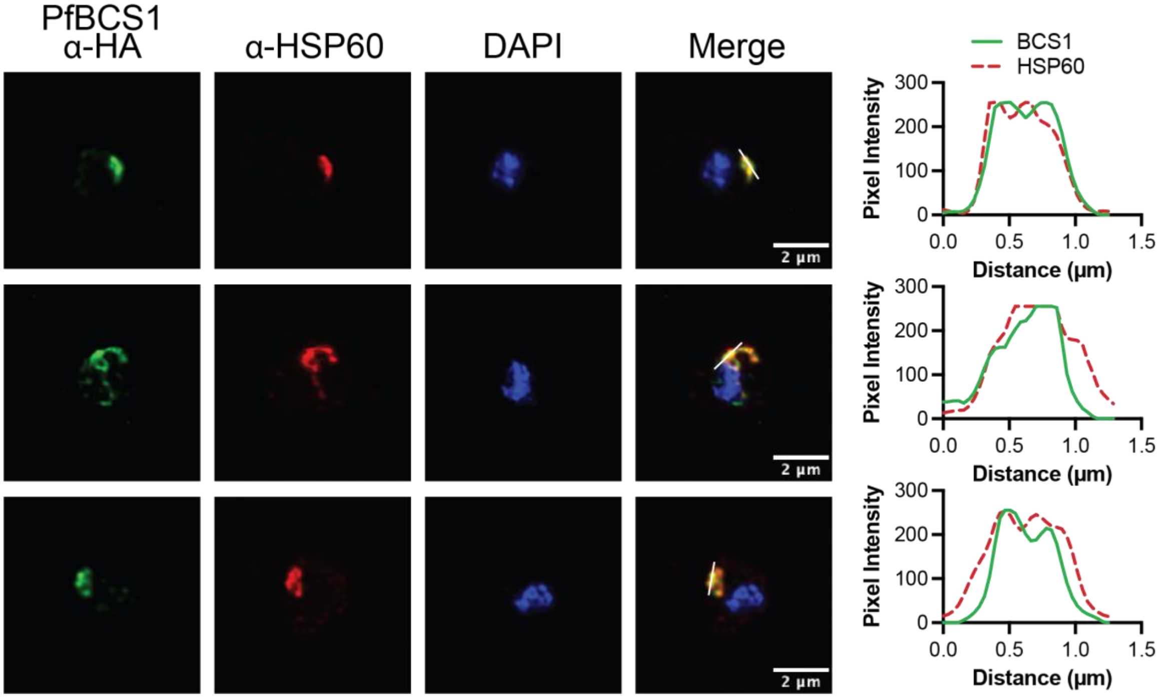


**Figure S32. PfBCS1 localizes to the parasite mitochondrion.** Immunofluorescence microscopy of endogenously tagged PfBCS1-5XHA (α-HA), using HSP60 (α-HSP60) as a mitochondrial marker and DAPI as a nuclear marker. The intensity plot to the right of each image series shows the overlap in pixel intensities between HA and HSP60 as a function of distance along the white line in the merged image.

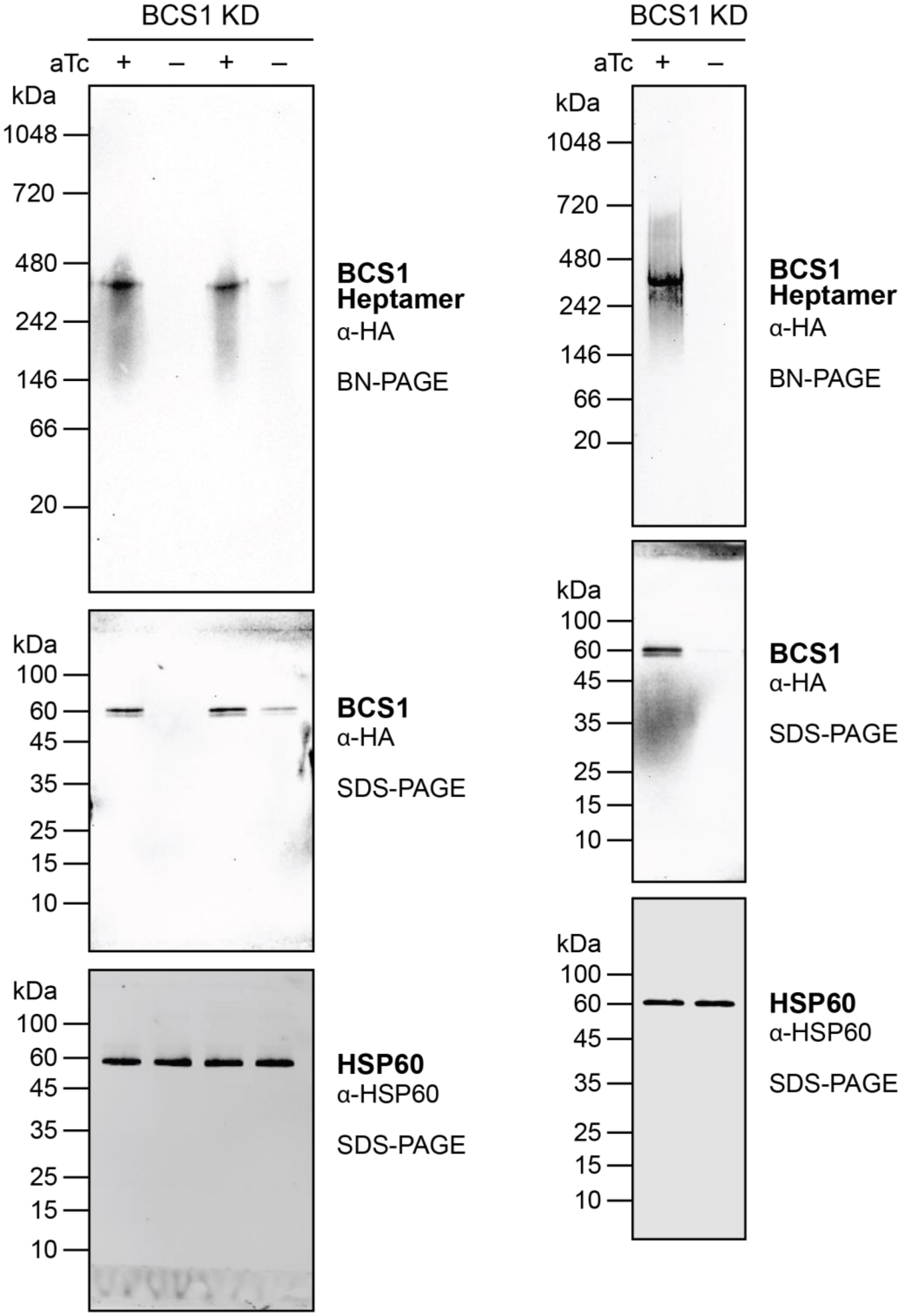



**Figure S33. BCS1 assembles into a heptameric complex.** Uncropped Blue Native (BN)-PAGE and SDS-PAGE immunoblots of parasites expressing endogenous BCS1-5XHA (~60 kDa; α-HA) and HSP60 (~60 kDa; α-HSP60) as a loading control. The assembled BCS1-5XHA heptamer resolves at ~420 kDa on BN-PAGE.

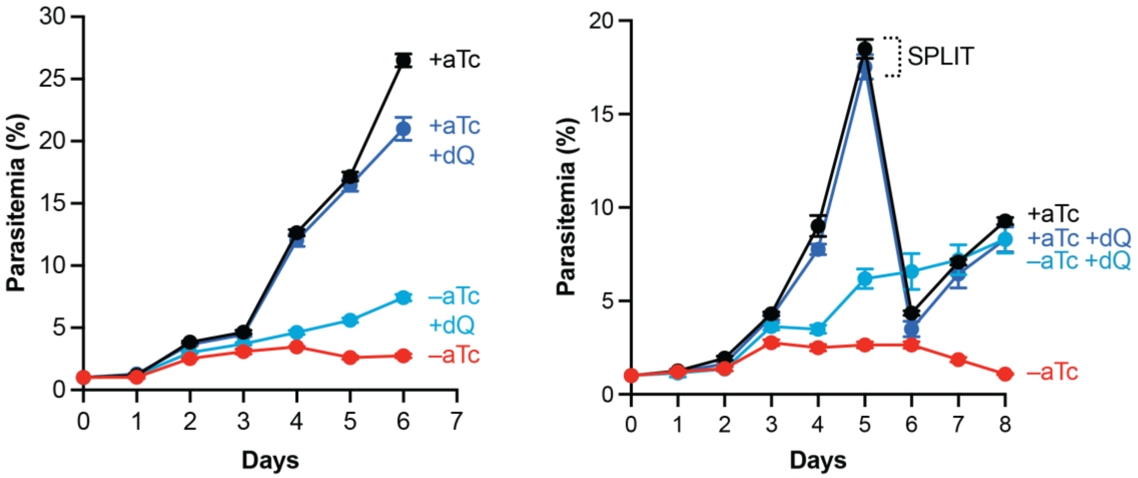


**Figure S34. PfBCS1 is essential for asexual blood-stage growth.** Additional synchronous growth assays of PfBCS1 knockdown parasites cultured ±aTc and ±15 μM decylubiquinone (dQ). Parasitemia is the percentage of total red blood cells infected by a parasite. Data points are the mean ± SD of biological triplicate samples.

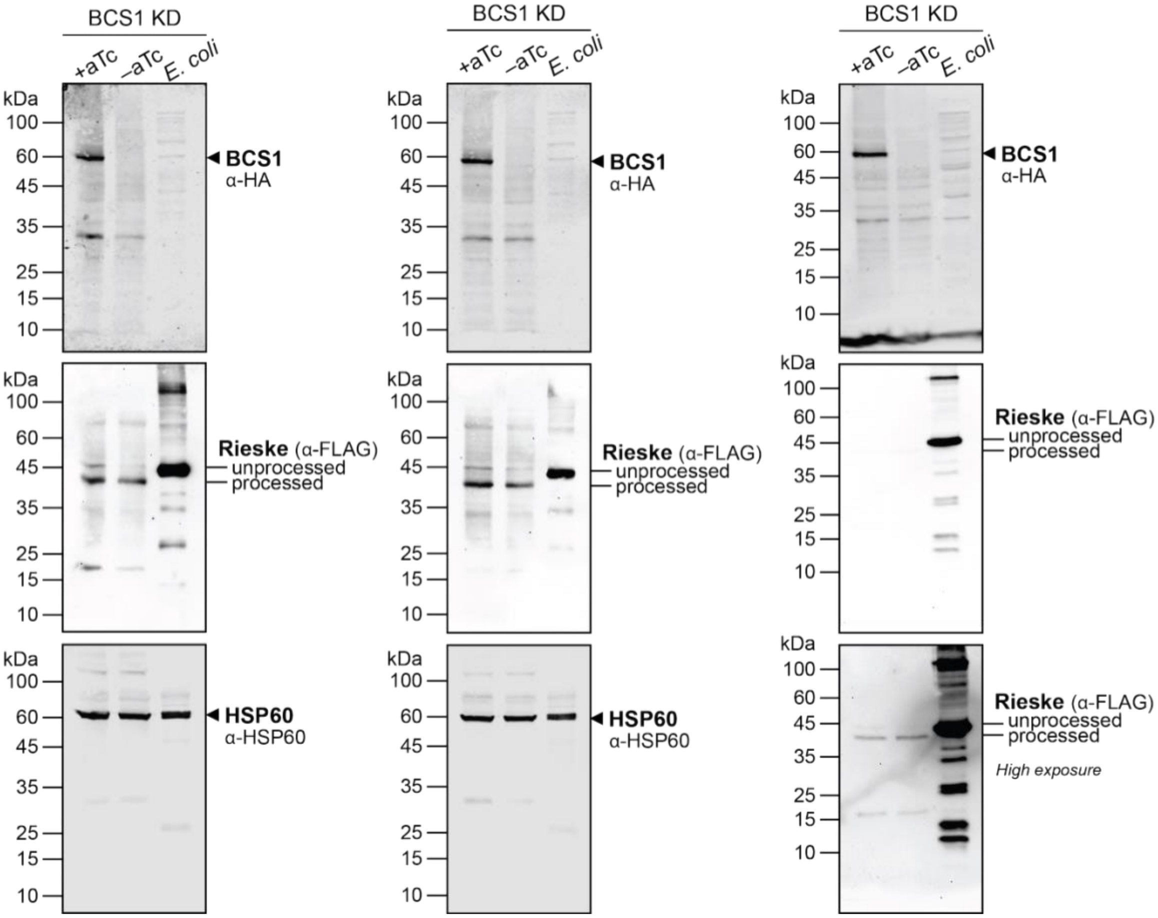


**Figure S35. Rieske is processed prior to BCS1-mediated translocation and Complex III assembly.** Immunoblot analysis of Rieske-2XFLAG (~42 kDa; α-FLAG) maturation in control (+aTc) and BCS1-depleted (-aTc) parasites (~60 kDa; α-HA), compared to heterologous expression of full-length Rieske-2XFLAG (~43.5 kDa; α-FLAG) in *E. coli* as a negative control for no processing. Mitochondrial HSP60 (~60 kDa; α-HSP60) was used as a loading control.

### Supplemental Tables

**Table S1. Key resources: cell lines and antibodies**

| Reagent type (species) | Designation | Source | Identifiers | Additional Information |
| --- | --- | --- | --- | --- |
| Cell line (*P. falciparum*) | Dd2 | PMID: 1970614 | BEI Resources MRA-156 | |
| Cell line (*P. falciparum*) | Dd2 pTEOE Rieske-2XHA | PMID: 34612205 | | Can be obtained from Sigala Lab |
| Cell line (*P. falciparum*) | Dd2 pMG74 mACP-1XHA-FLAG (Aptamer/TetR-DOZI) pTEOE Rieske-2XHA | PMID: 34612205 | | Can be obtained from Sigala Lab |
| Cell line (*P. falciparum*) | Dd2 pMG74 Rieske-2XHA (Aptamer/TetR-DOZI) | Made for this study | | Can be obtained from Sigala Lab |
| Cell line (*P. falciparum*) | Dd2 pMG74 Rieske-2XHA (Aptamer/TetR-DOZI) pTEOE Rieske-2XHA | Made for this study | | Can be obtained from Sigala Lab |
| Cell line (*P. falciparum*) | Dd2 pMG74 Rieske-2XHA (Aptamer/TetR-DOZI) pTEOE Cyt*c*1-1XGFP | Made for this study | | Can be obtained from Sigala Lab |
| Cell line (*P. falciparum*) | Dd2 pMG74 DMT1-3XHA (Aptamer/TetR-DOZI) pTEOE Rieske-2XHA | DMT1 KD, PMID: 39467134<br>Made for this study | | Can be obtained from Sigala Lab |
| Cell line (*P. falciparum*) | Dd2 pMG74 PfLYRM7-3XHA (Aptamer/TetR-DOZI) | Made for this study | | Can be obtained from Sigala Lab |
| Cell line (*P. falciparum*) | Dd2 pMG74 PfLYRM7-3XHA (Aptamer/TetR-DOZI) pyEOE Rieske-2XFLAG | Made for this study | | Can be obtained from Sigala Lab |
| Cell line (*P. falciparum*) | Dd2 pMG74 BCS1-5XHA (Aptamer/TetR-DOZI) | Made for this study | | Can be obtained from Sigala Lab |
| Cell line (*P. falciparum*) | Dd2 pMG74 BCS1-5XHA (Aptamer/TetR-DOZI) pyEOE Rieske-2XFLAG | Made for this study | | Can be obtained from Sigala Lab |
| Cell line (*E. coli*) | BL21/DE3 pET28a PfRieske-2XHA | Made for this study | | Can be obtained from Sigala Lab |

**Table S1. *(continued)***

| Reagent type (species) | Designation | Source | Identifiers | Additional Information |
| --- | --- | --- | --- | --- |
| Cell line (*E. coli*) | BL21/DE3 pET28a PfRieske-2XHA pET22b PfLYRM7-6XHis | Made for this study | | Can be obtained from Sigala Lab |
| Cell line (*E. coli*) | BL21/DE3 pET28a PfmACP-2XHA pET22b PfLYRM7-6XHis | Made for this study | | Can be obtained from Sigala Lab |
| Cell line (*E. coli*) | BL21/DE3 pETDUET1 PfmACP-2XFLAG PfLYRM7-6XHis | Made for this study | | Can be obtained from Sigala Lab |
| Cell line (*E. coli*) | BL21/DE3 pETDUET1 PfmACP-2XFLAG + PfLYRM7-6XHis pET28a PfRieske-2XHA | Made for this study | | Can be obtained from Sigala Lab |
| Antibody | Anti-HA (3F10) Rat, Monoclonal | Sigma (Roche) | Cat No. 11867423001 | 1:1,000 |
| Antibody | Anti-FLAG Mouse, Monoclonal | Sigma | Cat No. F1804-50UG | 1:1,000 |
| Antibody | Anti-GFP Goat, Polyclonal | Antibodies.com | Cat No. A121560 | 1:1,000 |
| Antibody | Anti-HSP60 Rabbit, Polyclonal | Novus Biologicals | Cat No. NBP2-12734 | 1:1,000 |
| Antibody | Anti-His DyLight680 Mouse, Monoclonal | Thermo Fisher | Cat No. MA121315D680 | 1:2,000 |
| Antibody | Anti-Rat (Goat) HRP | Thermo Fisher | Cat No. 62-9520 | 1:2,000 |
| Antibody | Anti-Rat (Donkey) DyLight800 | Thermo Fisher | Cat No. SA5-10032 | 1:2,000 |
| Antibody | Anti-Mouse (Goat) IRDye 680LT | LICORbio | Cat No. 926-68020 | 1:2,000 |
| Antibody | Anti-Rabbit (Goat) IRDye 680RD | LICORbio | Cat No. 925-68071 | 1:2,000 |

### Legends for Datasets

**Dataset S1 (XLSX). Rieske immunoprecipitation-mass spectrometry (IP-MS) proteins.** List of proteins detected by $\alpha$-HA IP followed by MS of Dd2 parasites expressing episomal Rieske-2XHA and of untagged parental Dd2 parasites, following lysis with Triton X-100 or digitonin.

**Dataset S2 (TXT). Rieske immunoprecipitation-mass spectrometry (IP-MS) tryptic peptides (digitonin).** List of tryptic peptides detected by $\alpha$-HA IP-MS following digitonin lysis.

**Dataset S3 (TXT). Rieske immunoprecipitation-mass spectrometry (IP-MS) tryptic peptides (Triton X-100).** List of tryptic peptides detected by $\alpha$-HA IP-MS following Triton X-100 lysis.

**Dataset S4 (XLSX). DALI structural homology hits using human LYRM7 as the query**. AlphaFold3 model of human LYRM7 (UniProt Q5U5X0) was used as a query, and results were limited to the *Plasmodium falciparum* proteome. Abbreviations: RMSD, root-mean-square deviation of Cα atoms over aligned residues; %ID, percent sequence identity over aligned residues; Z-score, DALI structural similarity score.

**Dataset S5 (XLSX). DALI structural homology hits using human LYRM4 as the query**. The resolved structure of human LYRM4 (PDB 5USR) was used as a query, and results were limited to the *Plasmodium falciparum* proteome. Abbreviations: RMSD, root-mean-square deviation of Cα atoms over aligned residues; %ID, percent sequence identity over aligned residues; Z-score, DALI structural similarity score.

**Dataset S6 (XLSX). Sequences used for the phylogenetic analysis of PfLYRM7.** Unaligned protein sequences (n=768) of candidate LYRM7 homologs used to generate the sequence alignments and phylogenetic tree.

**Dataset S7 (XLSX). mACP immunoprecipitation-mass spectrometry (IP-MS) proteins.** List of proteins detected by $\alpha$-HA IP followed by MS of parasites expressing episomal mitochondrial acyl carrier protein (mACP)-2XHA or apicoplast ACP (aACP)-2XHA. Parasites were lysed in Triton X-100, and bound proteins were eluted with HA peptide or urea.

**Dataset S8 (XLSX). Primers and DNA fragments used for cloning.** List of oligonucleotide primers and synthesized DNA fragments used to generate the plasmids and parasite lines in this study.

### SI Cited Literature



14. S. A. Cory *et al.*, Structure of human Fe-S assembly subcomplex reveals unexpected cysteine desulfurase architecture and acyl-ACP-ISD11 interactions. *Proc Natl Acad Sci U S A* **114**, E5325–E5334 (2017).
15. W. L. DeLano (2007) MacPyMOL: a PyMOL-based molecular graphics application for MacOS X. (DeLano Scientific LLC, Palo Alto, CA).
16. L. Holm, A. Laiho, P. Toronen, M. Salgado, DALI shines a light on remote homologs: One hundred discoveries. *Protein Sci* **32**, e4519 (2023).
17. G. M. Boratyn *et al.*, Domain enhanced lookup time accelerated BLAST. *Biol Direct* **7**, 12 (2012).
18. F. Madeira *et al.*, The EMBL-EBI Job Dispatcher sequence analysis tools framework in 2024. *Nucleic Acids Res* **52**, W521–W525 (2024).
19. J. Trifinopoulos, L. T. Nguyen, A. von Haeseler, B. Q. Minh, W-IQ-TREE: a fast online phylogenetic tool for maximum likelihood analysis. *Nucleic Acids Res* **44**, W232–235 (2016).
20. D. T. Hoang, O. Chernomor, A. von Haeseler, B. Q. Minh, L. S. Vinh, UFBoot2: Improving the Ultrafast Bootstrap Approximation. *Mol Biol Evol* **35**, 518–522 (2018).
21. M. Musil *et al.*, FireProtASR: A Web Server for Fully Automated Ancestral Sequence Reconstruction. *Brief Bioinform* **22** (2021).
22. A. Rambaut (2018) FigTree. (Institute of Evolutionary Biology, University of Edinburgh, Edinburgh, UK).
23. L. Florens *et al.*, Analyzing chromatin remodeling complexes using shotgun proteomics and normalized spectral abundance factors. *Methods* **40**, 303–311 (2006).
24. J. A. Wohlschlegel, Identification of SUMO-conjugated proteins and their SUMO attachment sites using proteomic mass spectrometry. *Methods Mol Biol* **497**, 33–49 (2009).
25. S. W. R. Geher *et al.*, Acyl carrier protein is essential for apicoplast biogenesis in malaria parasites independent of fatty acid synthesis. *Elife* **15** (2026).
26. C. Aurrecoechea *et al.*, PlasmoDB: a functional genomic database for malaria parasites. *Nucleic Acids Res* **37**, D539–543 (2009).
27. S. L. van Esveld *et al.*, A Prioritized and Validated Resource of Mitochondrial Proteins in Plasmodium Identifies Unique Biology. *mSphere* **6**, e0061421 (2021).

28. S. A. Chisholm *et al.*, The spatial proteome of the Plasmodium falciparum schizont illuminates the composition and evolutionary trajectories of its organelles. *Nat Commun* **17** (2026).
29. M. J. Boucher *et al.*, Integrative proteomics and bioinformatic prediction enable a high-confidence apicoplast proteome in malaria parasites. *PLoS Biol* **16**, e2005895 (2018).
